# A heart cell atlas reveals cell-type diversity enabling prediction of disease severity and drug response

**DOI:** 10.64898/2026.12.01.770639

**Authors:** Jiyeon Park, Heeseon Jo, Taegyu Woo, Chaewon Kim, Cherin Lee, Junyoung Kim, Hyeonkyu Kim, Kyung-Sun Heo, Hun-Jun Park, Hyun Kook, Dongtak Jeong, Inuk Jung, Haeseung Lee, Junil Kim

**Affiliations:** Department of Bioinformatics, Soongsil University, 369 Sangdo-Ro, Dongjak-Gu, Seoul 06978; Department of Pharmacy, College of Pharmacy and Research Institute for Drug Development, Pusan National University, Busan 46241; School of Computer Science and Engineering, Kyungpook National University, Daegu 41566, Republic of Korea; College of Pharmacy, Chungnam National University, Daejeon 34134; Department of Medical Life Science, College of Medicine, The Catholic University of Korea, 222 Banpo-daero, Seocho-gu, Seoul 137701; Division of Cardiology, Department of Internal Medicine, Seoul St. Mary’s Hospital, The Catholic University of Korea, 222 Banpo-daero, Seocho-gu, Seoul 137701; Cell Death Disease Research Center, College of Medicine, The Catholic University of Korea, Seoul 06591; Department of Pharmacology, Chonnam National University Medical School, Hwasun 58128; Department of Molecular and Life Science, College of Advanced Technology and Convergence, Hanyang University-ERICA, Ansan 15588; School of Systems Biomedical Science, Soongsil University, 369 Sangdo-Ro, Dongjak-Gu, Seoul 06978, Republic of Korea

## Abstract

Cardiovascular diseases remain a leading cause of mortality worldwide, but the mechanisms underlying disease progression are incompletely understood. Although numerous public single-cell and single-nucleus transcriptomic datasets are available, most studies are limited by small sample sizes and insufficient disease diversity, making comprehensive cross-disease analyses challenging. Here, we constructed a large-scale integrated human cardiac single-cell atlas across diverse cardiovascular diseases to characterize disease-associated cardiac remodeling. The cell-type-resolved cardiac atlas provides not only high-performance predictive molecular signatures for disease severity but also gene regulatory networks underlying disease-associated cellular state transitions. Furthermore, using diverse gene signatures derived from the cardiac atlas, we performed computational drug repositioning focused on cardiac fibrosis, a common pathological process across cardiovascular diseases. Multilayer integration achieved the strongest drug prediction performance and consistently recovered known anti-fibrotic and cardioprotective compounds. This study provides mechanistic insights into cardiovascular disease progression and offers a foundation for the development of novel therapeutic strategies.

## Introduction

Cardiovascular diseases (CVDs) remain the leading cause of mortality worldwide and include a broad spectrum of disorders, such as cardiomyopathies, myocardial infarction, coronary artery disease, and heart failure ^1^. Although pharmacological therapies, revascularization procedures, catheter-based interventions, and device-based treatments have improved clinical outcomes, many patients continue to experience disease progression, adverse cardiac remodeling, and functional decline^2,3^. Further advances are therefore needed to more effectively prevent disease progression and preserve cardiac function.

Single-cell and single-nucleus RNA sequencing have enabled cardiovascular diseases to be investigated at cellular resolution, providing detailed insights into cardiac cellular heterogeneity and disease-associated cell states ^4^. Previous studies have revealed transcriptional changes in major cardiac cell types, including cardiomyocytes, fibroblasts, endothelial cells, and immune cells, across cardiovascular diseases^5–7^. However, most studies have focused on individual diseases, relatively small cohorts, or specific anatomical regions, limiting comparisons across disease conditions and the identification of reproducible molecular patterns. ^4–7^

The increasing availability of publicly accessible cardiac single-cell and single-nucleus transcriptomic datasets has made it possible to integrate data across independent studies^8,9^. Integrating datasets from multiple cohorts expands the range of samples, disease conditions, and anatomical regions that can be examined. This diversity of clinical and anatomical information enables molecular and cellular patterns to be investigated across different conditions, allowing consistently observed patterns to be distinguished from those specific to particular conditions. However, differences in sequencing platforms, experimental protocols, and clinical metadata can introduce substantial batch effects and complicate the interpretation of biological signals^8,10^. Therefore, robust integration across studies is essential for distinguishing reproducible biological signals from study-specific technical variation.

Adult human cardiac single-cell atlases initially established cell-type-resolved reference maps of the healthy heart. Tucker et al. profiled 287,269 nuclei from seven non-failing human hearts across all four cardiac chambers, characterizing cellular diversity and transcriptional variation according to cardiac chamber and sex ^11^. Litviňuková et al. analyzed 487,106 cells and nuclei from 14 donors across six anatomical regions, providing a more comprehensive view of cellular heterogeneity and regional specialization in the healthy adult human heart ^12^. Subsequent studies extended these cellular references to diseased hearts. Koenig et al. integrated 220,752 nuclei and 49,723 cells from 27 healthy donors and 18 individuals with DCM, characterizing disease-associated changes in cellular composition and gene expression ^7^. Chaffin et al. profiled 592,689 nuclei from 16 non-failing, 11 DCM, and 15 HCM hearts, revealing extensive transcriptional remodeling and an activated fibroblast population associated with cardiomyopathy ^5^. Across these studies, cardiac atlases expanded from reference maps of healthy cellular organization to the characterization of disease-associated cellular states and transcriptional remodeling.

More recently, cardiac atlas research has expanded toward large-scale integration across multiple studies and disease cohorts. Datar et al. constructed HeartMap by integrating more than 2.4 million nuclei from 209 individuals across nine studies, including diverse disease conditions and anatomical regions ^8^. This integration across multiple studies enabled cardiac cellular and molecular patterns to be examined across heterogeneous cohorts and facilitated the identification of disease-associated gene signatures that were reproducible across independent datasets. HeartMap also characterized disease-associated cellular states, including activated fibroblast populations that showed different distributions across cardiomyopathies. Such large-scale integrated atlases therefore extend cardiac single-cell analysis beyond individual cohorts and provide valuable resources for examining reproducible and context-dependent cellular and molecular patterns across cardiovascular diseases.

Cardiac remodeling involves changes in cellular states and functions across multiple cell types, including cardiomyocyte dysfunction, fibroblast activation and extracellular matrix deposition, endothelial dysfunction and vascular remodeling, and immune-cell response ^13,14^. These changes can occur simultaneously and together contribute to structural remodeling and functional decline in the diseased heart ^15,16^. Therefore, understanding cardiovascular disease requires moving beyond the identification of individual cell types or disease-associated states to examine how changes in biological programs across multiple cardiac cell types contribute to cardiac remodeling.

However, linking these cellular and molecular programs to clinically measurable cardiac function remains an important challenge. Left ventricular ejection fraction (LVEF) represents the proportion of blood ejected from the left ventricle during each contraction. It is a widely used clinical measure of left ventricular systolic function and an important parameter for the classification and management of heart failure ^2,17^. Tang et al. investigated associations between disease-related transcriptional programs, cellular trajectories, and cardiac functional status, including LVEF ^18^. Clinical measurements such as LVEF are often unavailable or incompletely annotated in publicly available cardiac single-cell datasets, limiting the integration of molecular profiles with quantitative cardiac function. Predicting LVEF from transcriptomic profiles could potentially compensate for this limitation by enabling the estimation of cardiac functional status in samples without measured LVEF values. Furthermore, evaluating the ability of cell-type-specific gene expression profiles to predict continuous LVEF values and identifying the molecular features contributing to these predictions could provide additional insights into the relationships between cardiac cell populations and functional impairment.

Beyond transcriptional changes and cardiac function, understanding disease-associated remodeling also requires investigating the regulatory mechanisms underlying cellular state transitions. Previous single-cell and multiomic studies have identified disease-related cellular trajectories and their underlying regulatory programs, particularly in cardiac fibroblasts ^19,20^. However, further characterization of transition-associated gene regulatory networks across major cardiac cell types and diverse cardiovascular diseases could provide deeper insights into the molecular mechanisms driving cardiac remodeling. Furthermore, disease-associated transcriptional signatures and regulatory programs could be used to identify potential therapeutic candidates. Integrating these transcriptional and regulatory signatures with perturbational drug profiles could support drug repositioning and extend the utility of cardiac atlases from cell type and state characterization to the investigation of cardiac function and regulatory mechanisms, as well as therapeutic applications.

Here, we constructed a large-scale integrated human cardiac single-cell atlas from publicly available datasets that included diverse anatomical regions, cardiovascular diseases, and clinical characteristics. Using this atlas, we characterized differences in cellular composition across clinical and anatomical conditions and examined disease-associated transcriptional changes across major cardiac cell types. We then developed cell-type-resolved models to predict LVEF and identify transcriptomic features associated with cardiac function. At higher cellular resolution, we characterized fibroblast, endothelial, and cardiomyocyte subtypes, reconstructed disease-associated state-transition trajectories, and inferred gene regulatory networks associated with these transitions. We further examined the enrichment of disease-associated, subtype-associated, and regulatory gene sets across GWAS-mapped cardiovascular traits gene sets. Finally, we integrated differential expression, regulatory network, and LVEF-associated signatures and compared them with perturbational drug profiles to identify candidate compounds for drug repositioning. Overall, we provide a large-scale integrated cardiac single-cell atlas and an analytical framework to examine cardiac function, disease-associated cellular remodeling, regulatory programs, and genetic associations and identify candidate compounds for drug repositioning.

## Results

### Construction of an integrated human cardiac single-cell atlas across diverse cardiovascular datasets

To comprehensively characterize the molecular heterogeneity of cardiovascular disease, we constructed a large-scale cardiac single-cell atlas by integrating eight publicly available single-cell RNA sequencing datasets^4–6,21–25^, comprising 507 samples from 188 donors with a total of 2,396,628 cells and 16,152 genes. The integrated atlas spanned a broad spectrum of demographic, anatomical, disease-related, and clinical characteristics (Fig. 1a). Donors spanned multiple ethnic ancestries (Asian, Caucasian, Chinese, European, and South Asian). Anatomically, the left ventricle (LV) and right ventricle (RV) contributed the majority of cells, while samples from the atrioventricular node (AVN), apex (AX), interventricular septum (IVS), left atrium (LA), right atrium (RA), and sinoatrial node (SAN) were also included. Disease conditions encompassed dilated cardiomyopathy (DCM), hypertrophic cardiomyopathy (HCM), ischemic cardiomyopathy (ICM), acute myocardial infarction (AMI), arrhythmogenic cardiomyopathy (ACM), coronary artery disease/heart failure (CAD/HF), non-compaction cardiomyopathy (NC), atrial fibrillation (AF), and normal controls. In addition, broad representation across sexes, ages (ranging from 4 to 74 years), BMI classes (underweight, normal, overweight, obese) and LVEF categories (reduced, mildly reduced, preserved) highlighted the clinical diversity of the cohort for downstream stratification (Fig. 1a).

**Fig. 1.**
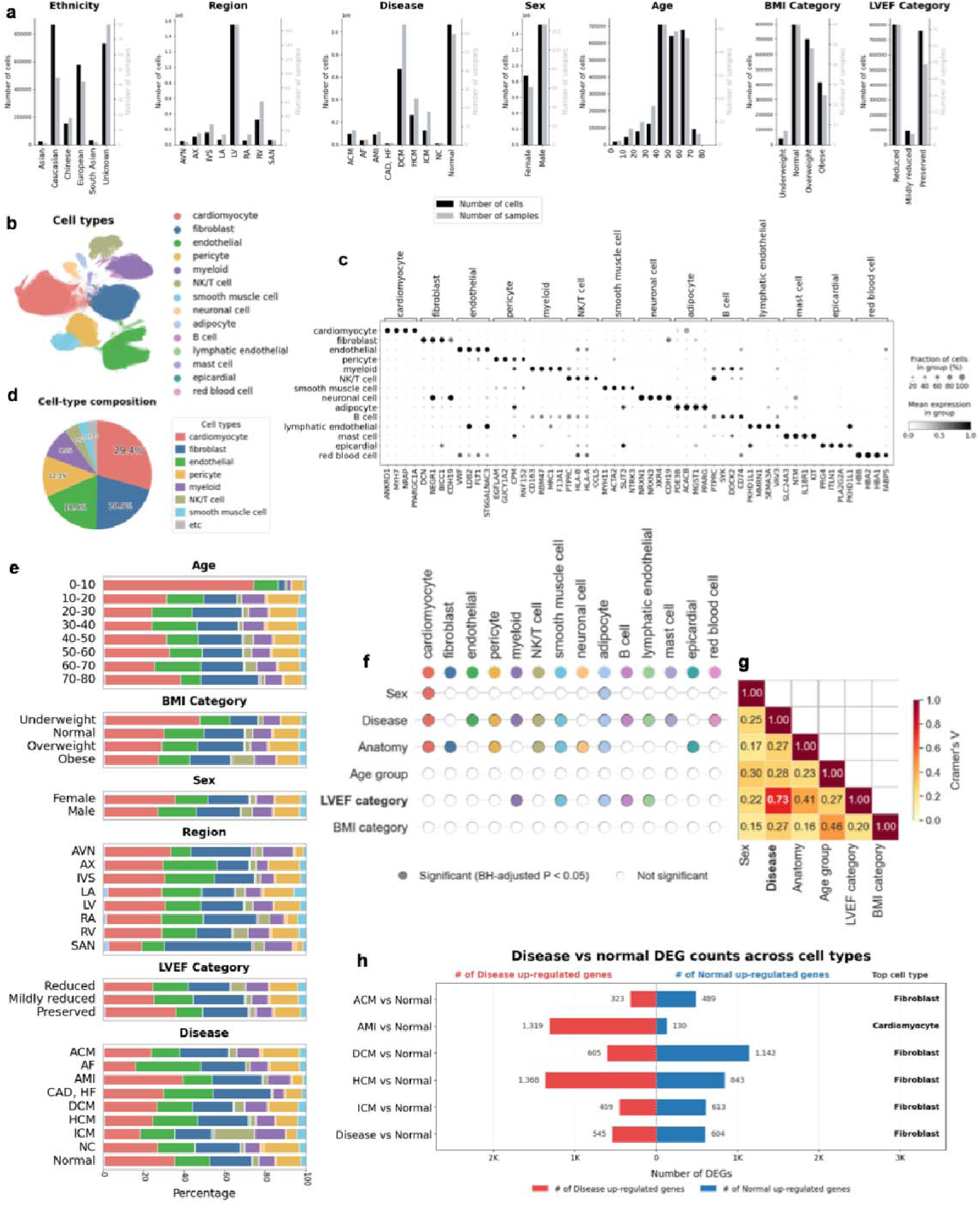
Construction and characterization of an integrated human cardiac single-cell atlas. **a,** Distribution of ethnicity, anatomical regions, disease categories, sex, age groups, BMI classes, and LVEF categories across the integrated atlas. Black and gray bars indicate the numbers of cells and samples, respectively, within each category. **b,** UMAP visualization of the integrated atlas colored by 14 major cell types. **c,** Dot plot showing representative cell type-enriched marker genes across the annotated cell types. Dot size indicates the fraction of cells expressing each gene, and color intensity reflects mean expression. **d,** Pie chart showing the overall proportions of the 14 major cell types across the integrated atlas. **e,** Stacked bar plots showing relative cell type composition stratified by demographic (age and sex), anatomical (region), and clinical (BMI, LVEF, and disease) metadata. Each colored segment represents the proportion of the corresponding cell type within each metadata category. **f,** Statistical significance of differences in cell type proportions across clinical and anatomical metadata variables. Differences were assessed using the Kruskal–Wallis test for non-anatomical variables and the donor-blocked Skillings–Mack test for anatomical regions. Colored circles indicate significant differences (Benjamini–Hochberg-adjusted *P* < 0.05), whereas light gray circles indicate non-significant differences. **g,** Pairwise associations among metadata variables quantified using Cramér’s *V*, with higher values indicating stronger associations. **h,** Numbers of differentially expressed genes (DEGs) for each disease-versus-normal comparison. For each comparison, the cell type with the largest total number of DEGs, calculated as the sum of disease-upregulated and normal-upregulated genes, is shown. Red and blue bars indicate disease-upregulated and normal-upregulated genes, respectively. The right column identifies the corresponding cell type.

To effectively remove batch effects across heterogeneous datasets while preserving biological signals, we benchmarked multiple single-cell integration tools (Supplementary Fig. 1). Based on overall integration scores, scANVI showed superior performance and was selected for downstream atlas construction. Applying original cell type annotations, scANVI resolved 14 major cell types on the global UMAP: cardiomyocytes, fibroblasts, endothelial cells, pericytes, myeloid cells, NK/T cells, smooth muscle cells, neuronal cells, adipocytes, B cells, lymphatic endothelial cells, mast cells, epicardical cells, and red blood cells (Fig. 1b). Cell type identities were defined by canonical marker gene profiles^12,26^(Fig. 1c). For example, cardiomyocytes specifically expressed contractile protein genes (*MYH7*, *TNNT2*, *ACTC1*), fibroblasts expressed *DCN* and *PDGFRA*, endothelial cells expressed *PECAM1* and *VWF*, myeloid cells expressed *CD163* and *C1QA*, and NK/T cells expressed *CD3D* and *CCL5* (Fig. 1c)^12,26^. Cell type composition within the harmonized atlas was predominantly comprised of cardiomyocytes (∼29.4%), fibroblasts (∼20.9%), endothelial cells (∼19.0%), pericytes (∼12.2%), and myeloid cells (∼7.6%) (Fig. 1d). Although cell type proportions exhibited technical variation across original studies, these major cell types were consistently recovered across the individual datasets (Supplementary Fig. 2a-b).

### Characterization of clinical and anatomical metadata and their transcriptomic impacts in the human cardiac atlas

We systematically assessed cell type compositional shifts across age, BMI, sex, anatomical region, LVEF, and disease category in the integrated atlas (Fig. 1e-f and Supplementary Fig. 3). Demographic factors such as age and BMI exhibited negligible influence in cell type proportions (Supplementary Figs. 4-5). Sex-associated variation was limited to specific cell populations, with female hearts exhibiting moderately higher proportions of cardiomyocytes and adipocytes than males (Supplementary Fig. 6). In contrast, anatomical region significantly influenced the proportions of multiple cell types, including cardiomyocytes, fibroblasts, pericytes, NK/T cells, smooth muscle cells, neuronal cells, adipocytes, and epicardial cells (Fig. 1f and Supplementary Fig. 7a). Although overall regional heterogeneity was evident for cardiomyocytes and NK/T cells, pairwise differences did not reach statistical significance after post-hoc multiple testing correction (Supplementary Fig. 7b).

Stratification by cardiac systolic function revealed significant composition remodeled across LVEF categories, primarily involving myeloid cells, smooth muscle cells, adipocytes, B cells, and lymphatic endothelial cells (Fig. 1f and Supplementary Fig. 8a). Specifically, compared with hearts with preserved LVEF, those with reduced LVEF showed marked expansion of myeloid and smooth muscle cells alongside a reduction in adipocytes, B cells, and lymphatic endothelial cells (Supplementary Fig. 8b). No significant pairwise differences were observed between the mildly reduced LVEF group and either the reduced or preserved groups for these cell populations.

Disease categories imposed the most extensive compositional alterations across the atlas (Fig. 1e-f and Supplementary Fig. 9a). Compared to normal controls, cardiomyopathies including DCM, HCM, and ICM were consistently characterized by depleted cardiomyocyte fractions (Supplementary Fig. 9b). Concurrently, vascular-associated cell populations displayed substantial remodeling, marked by an elevation in smooth muscle cells in DCM, HCM, and ICM, as well as distinct proportion shifts in endothelial cells and pericytes across multiple disease groups. In contrast, global proportions of fibroblast, neuronal cells, and epicardial cells remained largely unchanged across disease categories. To assess the relationships among clinical variables, pairwise Cramér’s *V* values were calculated (Fig. 1g). The strongest association was observed between disease category and LVEF category (Cramér’s *V* = 0.73), indicating the robust phenotypic alignment between pathological classification and cardiac functional status.

Lastly, we delineated cell-type-resolved transcriptional changes by comparing each disease type against normal controls (Fig. 1h and Supplementary Fig. 10). The number and direction of differentially expressed genes (DEGs) varied substantially across disease types and cell types. Notably, despite retaining stable cell proportions, fibroblasts showed the largest numbers of DEGs across ACM, DCM, HCM, and ICM, as well as in the overall comparison between disease and normal groups (Fig. 1h). In contrast, ischemic damage during AMI selectively provoked widespread transcriptional changes in cardiomyocytes (Fig. 1h). Functional enrichment analysis further revealed that these disease-associated DEGs mapped to distinct biological programs in a disease- and cell-type-dependent manner (Supplementary Fig. 11), highlighting that fibrotic remodeling and cardiomyocyte-specific stress responses drive divergent axes of cardiac disease progression.

### Cell-type-resolved deep learning predicts LVEF from the integrated atlas

Building on the integrated cardiac single-cell atlas, we investigated whether cell-type-specific transcriptomic profiles retain sufficient information to predict cardiac systolic function as a continuous metric. We identified 117 donors with documented LVEF measurements across Normal (*n* = 30), DCM (*n* = 62), and HCM (*n* = 25) cohorts (Supplementary Table 5). For each of the 12 major cell types, donor-level pseudobulk profiles were constructed from the top 2,000 highly variable genes, after which multilayer perceptron (MLP) architectures were independently trained to predict LVEF^27^ using a donor-level 10-fold stratified group cross-validation scheme to prevent data leakage.

Prediction accuracy varied systematically across cell types (Fig. 2a, Supplementary Fig. 12, Supplementary Table 6). Cardiomyocytes achieved the highest accuracy with the lowest root mean squared error (RMSE = 0.094), closely followed by fibroblasts (0.110), pericytes (0.113), endothelial cells (0.116), and myeloid cells (0.120) (Fig. 2a). We prioritized these five cell types for downstream investigation based on both predictive performance and biological relevance. Specifically, they displayed comparable, top predictive capability while simultaneously comprising the core cellular compartments of fibrotic cardiac remodeling ^28,29^ : cardiomyocytes as the contractile force generators, fibroblasts as extracellular matrix remodelers, pericytes and endothelial cells as microvascular stabilizers and barrier coordinators, and myeloid cells as inflammatory regulators. Under identical cross-validation conditions, our MLP model consistently outperformed XGBoost^30^ and ElasticNet^31^ baselines across all five cell types across RMSE, *R*^2^, and MAE metrics (Supplementary Fig. 12).

**Fig. 2.**
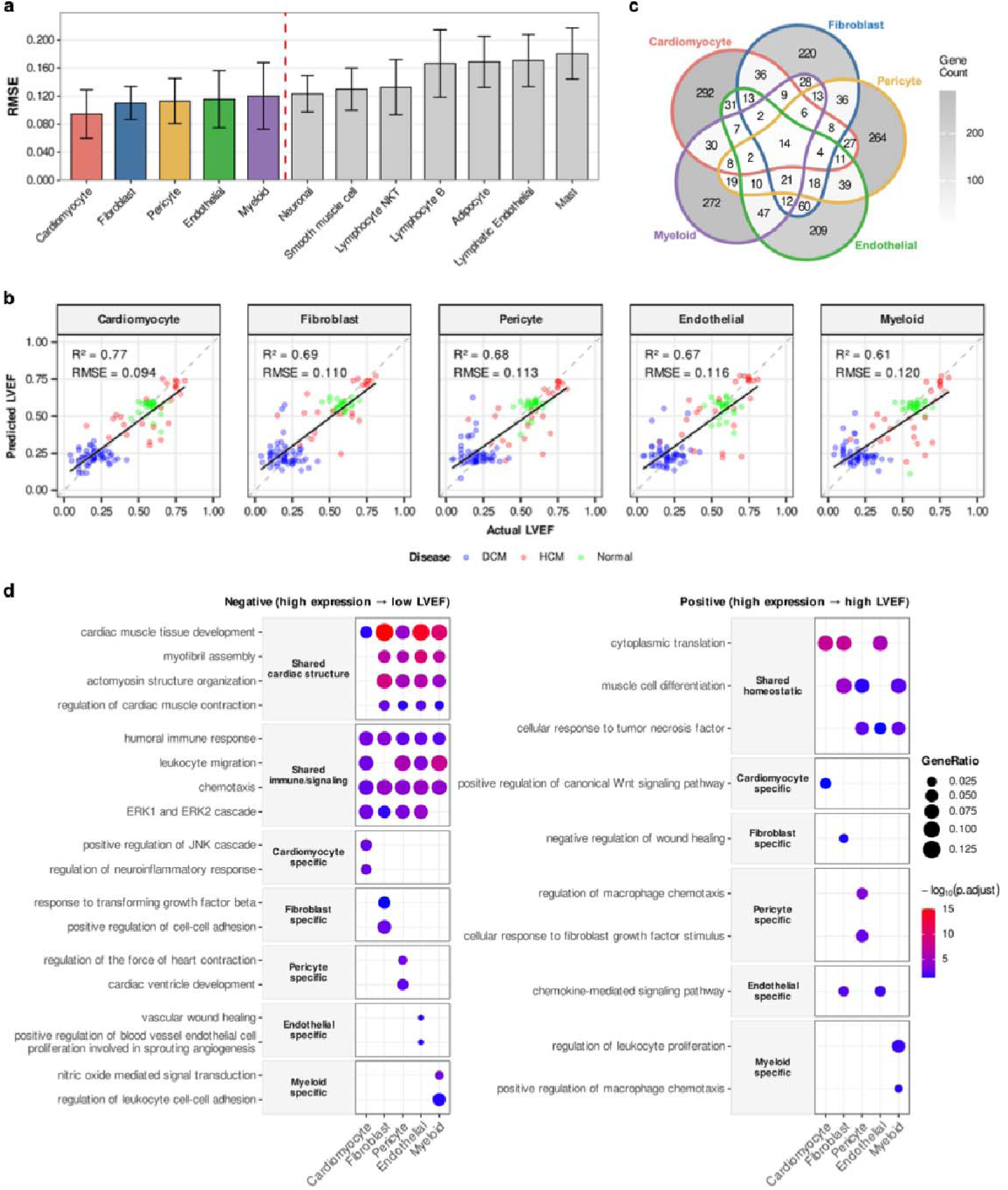
Cell-type-resolved deep learning predicts LVEF and identifies cell-type-specific gene signatures of cardiac function. **a,** Root mean square error (RMSE) of multilayer perceptron models predicting left ventricular ejection fraction (LVEF) across 12 cardiac cell types, derived from 10-fold stratified group cross-validation with donor-level aggregation. Bars show the mean across folds, with error bars indicating one standard deviation. Cell types are ordered by ascending mean RMSE. The dashed red line marks the separation between the five retained cell types (colored: cardiomyocyte, fibroblast, pericyte, endothelial, and myeloid) and the remaining populations (grey). Retention was based on a comparable performance range together with their established roles in cardiac fibrosis and remodeling. **b,** Donor-level out-of-fold predicted LVEF against actual LVEF for the five retained cell types, with each point representing one donor. The dashed line indicates the identity (*y* = *x*), and the solid line indicates the linear regression fit. *R*² and RMSE annotations denote fold-mean values matching panel a. Points are colored by disease cohort (DCM, HCM, Normal). **c,** Venn diagram of the SHAP top 500 genes across the five retained cell types. Numbers indicate gene counts uniquely or jointly ranked in the top 500, and fill intensity reflects gene count. Only 14 genes are shared by all five cell types. **d,** GO:BP enrichment of the SHAP top 500 genes, partitioned by the sign of the per-gene Pearson correlation between SHAP value and expression. Left panel, negatively correlated genes for which higher expression predicts lower LVEF. Right panel, positively correlated genes for which higher expression predicts higher LVEF. Y-axis terms are organized into shared programs (cardiac structure and contraction, immune and signaling, homeostatic) and cell-type-specific programs. Each cell-type-specific term was selected to reflect both an established function of the corresponding cell type and a recognized axis of cardiac dysfunction or homeostasis. Dot size reflects GeneRatio, and color reflects −log_10_(adjusted *P* value).

At the donor-level, predicted LVEF values aligned closely with observed clinical measurements across the full pathological spectrum, spanning DCM ^2,32^ donors clustering in the low-LVEF range, normal controls in the preserved range, and HCM ^33,34^ donors spanned the entire range (*R*^2^ = 0.61–0.77; Fig. 2b). Feature attribution stability was confirmed by leave-one-donor-out cross-validation, with SHAP-based top-ranked genes yielding Jaccard similarity indices exceeding 0.97 (Supplementary Fig. 13).

### SHAP analysis identifies shared and divergent gene programs underlying cardiac dysfunction

To identify the molecular basis of model prediction, we extracted per-sample SHAP values from the best-performing fold across the full donor cohort using DeepExplainer^35^ and prioritized the top 500 feature-attributed genes for each cell type (Supplementary Table 7). Strikingly, gene overlap across cell types was minimal (Fig. 2c). Cardiomyocytes, fibroblasts, pericytes, endothelial cells, and myeloid cells contributed 292, 220, 264, 209, and 272 lineage-unique genes, respectively, with only 14 consensus genes (*ALDOA*, *CCL3*, *KCNAB1*, *LINGO1*, *MYL2*, *NPPB*, *PIK3R3*, *PTTG1*, *RPL18A*, *SLC26A3*, *TCAP*, *TIMM23B*, *TNNC1*, and *TNNI3K*) shared across all five cell types. This indicates that each cell type captures a distinct transcriptomic representation of cardiac dysfunction.

To decode these lineage-resolved signatures, we partitioned the top 500 genes according to the direction of their expression-SHAP correlation and performed Gene Ontology Biological Process (GO:BP) enrichment analysis (Fig. 2d, Supplementary Table 8). Genes whose elevated expression predicted lower LVEF converged onto two shared thematic axes (Fig. 2d). First, cardiac structure and contraction terms such as cardiac muscle tissue development, myofibril assembly, actomyosin structure organization, and regulation of cardiac muscle contraction were broadly enriched not only in cardiomyocytes but also across fibroblasts, pericytes, endothelial cells, and myeloid cells. This ubiquitous structural signature reflects pervasive cellular remodeling, including the transition of fibroblasts into contractile myofibroblast ^28,36^, and endothelial-to-mesenchymal transition (EndoMT)^37,38^. Second, an inflammatory and signaling axis comprising humoral immune response, leukocyte migration, chemotaxis, and the ERK1/2 cascade) was collectively mobilized across all lineages, representing shared drivers of tissue stress and microenvironmental activation (Fig. 2d).

Beyond these shared core programs, lineage-specific negative predictors delineated specialized axes of cardiac dysfunction (Fig. 2d). Cardiomyocytes preferentially engaged JNK cascade and neuroinflammatory response; fibroblasts highlighted TGF-β response and positive regulation of cell-cell adhesion ^28^; pericytes were distinguished by regulation of the force of heart contraction and cardiac ventricle development; endothelial cells featured vascular wound healing together with sprouting angiogenesis^37,38^; myeloid cells were characterized by nitric oxide mediated signal transduction and regulation of leukocyte cell-cell adhesion.

Conversely, genes whose elevated expression predicted preserved LVEF were enriched for conserved homeostatic programs, including cytoplasmic translation, muscle cell differentiation, and cellular response to TNF (Fig. 2d). Lineage-specific positive signatures similarly tracked homeostatic functions: canonical Wnt signaling in cardiomyocytes, negative regulation of wound healing in fibroblasts, FGF-mediated chemotactic regulation in pericytes, chemokine-mediated signaling in endothelial cells, and leukocyte proliferation and positive regulation of macrophage chemotaxis in myeloid cells (Fig. 2d).

Collectively, these analyses define cell-type-specific molecular landscapes that link transcriptomic state to cardiac function across the five principal cardiac cell types, providing refined gene sets that inform the downstream drug repositioning analyses described below.

### High-resolution subtype characterization reveals disease-associated cellular states, transition trajectories, and regulatory programs

To characterize cellular heterogeneity at higher resolution, we focused on the three predominant cardiac cell types: fibroblasts, endothelial cells, and cardiomyocytes. Subtype identities were defined based on distinct marker gene profiles together with functional enrichment resolved 12 fibroblast, 14 endothelial, and 9 cardiomyocyte subtypes (Fig. 3 and Supplementary Figs. 14-19). By coupling these sub-states with pseudotime trajectory inference and gene regulatory network (GRN) reconstruction, we delineated state transitions and their driving transcription factors (TFs) across cardiac disease states (Fig. 3 and Supplementary Fig. 20).

**Fig. 3.**
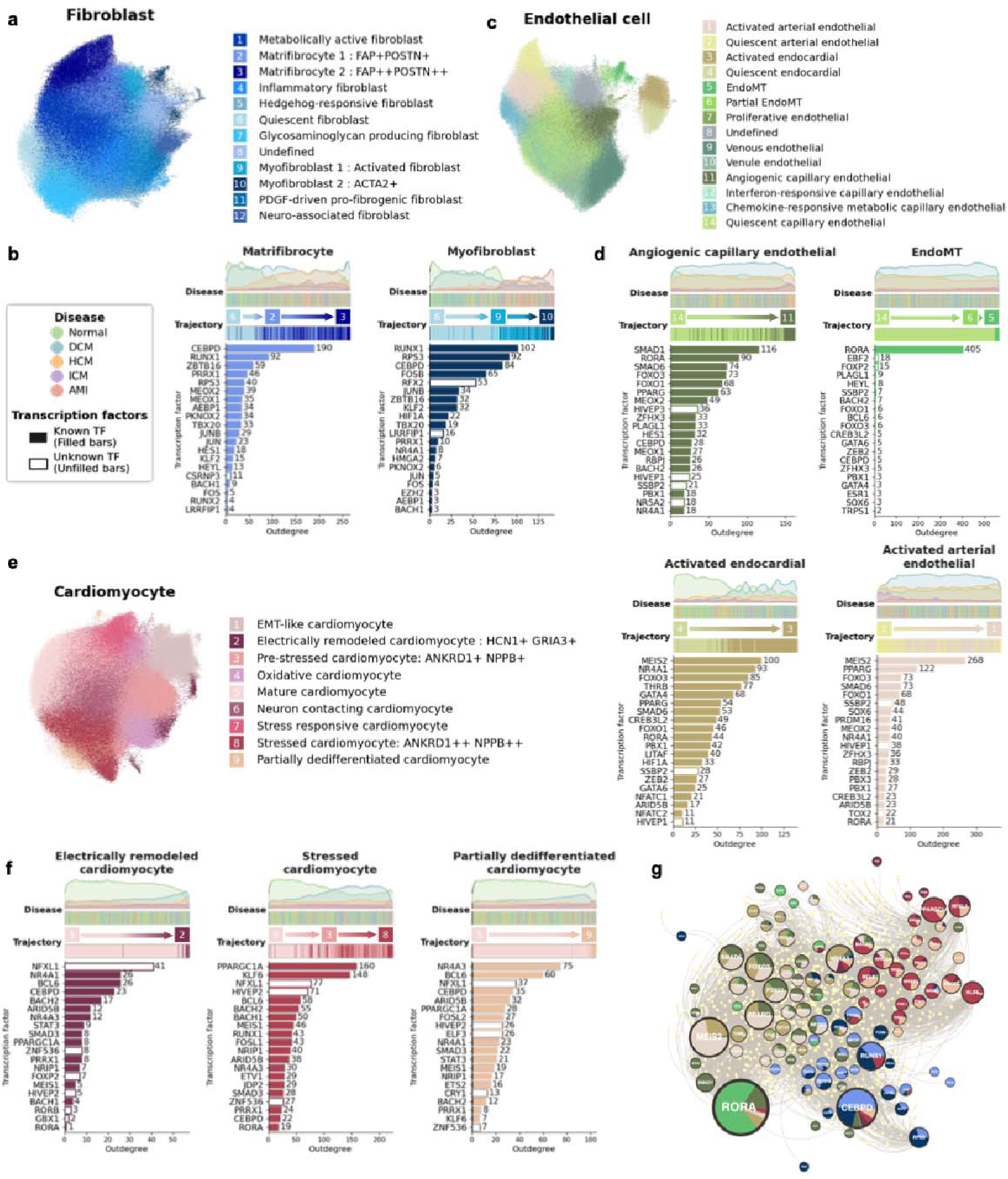
High-resolution subtype annotation and trajectory-based GRN analysis of major cardiac cell types. **a,** UMAP visualization of fibroblasts colored by 12 annotated subtypes. **b,** Inferred state-transition trajectories toward matrifibrocytes and myofibroblasts and their associated gene regulatory networks (GRNs). Stacked area plots show disease distributions along each trajectory, and colored strips indicate disease and subtype identities. Arrows indicate the direction of inferred subtype transitions. Horizontal bars show the top transcription factors ranked by network outdegree. Filled and unfilled bars indicate known and unknown transcription factors, respectively. **c,** UMAP visualization of endothelial cells colored by 14 annotated subtypes. **d,** Inferred state-transition trajectories toward angiogenic capillary endothelial, endothelial-to-mesenchymal transition (EndoMT), activated endocardial, and activated arterial endothelial states, with their associated GRNs. Disease distributions, subtype transitions, and transcription factors are displayed as in b. **e,** UMAP visualization of cardiomyocytes colored by nine annotated subtypes. **f,** Inferred state-transition trajectories toward electrically remodeled, stressed, and partially dedifferentiated cardiomyocytes, with their associated GRNs. Disease distributions, subtype transitions, and transcription factors are displayed as in b. **g,** Network visualization of the merged GRN derived from all nine state-transition trajectories across the three cardiac cell types. Node size and edge thickness reflect network outdegree. Pie chart colors within each node correspond to the respective trajectories, with sector sizes proportional to their relative contributions to the node’s total outdegree.

The 12 fibroblast states encompassed quiescent fibroblasts alongside distinct activated programs, including matrifibrocyte 1: *FAP*+*POSTN*+, matrifibrocyte 2: *FAP*++*POSTN*++, myofibroblast 1: activated fibroblast, and myofibroblast 2: *ACTA2*+ (Fig. 3a and Supplementary Fig. 14a)^19,39–42^. Among the fibroblast subtypes, matrifibrocyte and myofibroblast states represented two distinct fibroblast remodeling programs. State-transition trajectories were inferred from quiescent fibroblast toward these two states (Fig. 3b and Supplementary Fig. 20a-b). These two states exhibited distinct proportional distributions across disease conditions (Supplementary Fig. 15). Acute myocardial infarction (AMI) favored myofibroblast trajectory, marked by *ACTA2*+ myofibroblasts (Fig. 3b and Supplementary Fig. 15). In contrast, chronic remodeling in DCM and HCM was characterized by selective enrichment of *FAP*+*POSTN*+ matrifibrocyte states, while ischemic cardiomyopathy (ICM) harbored a mixed expansion of both matrifibrocytes and myofibroblasts (Fig. 3b and Supplementary Fig. 15). GRN inference along these trajectories pinpointed prominent transcriptional drivers, with *CEBPD* and *RUNX1* acting as top-ranked regulatory hubs in both matrifibrocyte and myofibroblast transitions (Fig. 3b).

Endothelial subclustering resolved major vascular beds (arterial, endocardial, capillary, and venous) as well as specialized functional states including proliferative, angiogenic, and mesenchymal-transitioning populations (Fig. 3c and Supplementary Fig. 16a-e)^7,12,23,43,44^. Angiogenic capillary endothelial cells were characterized by elevated expression of angiogenesis-associated markers (*CDH13*, *COL4A2*, and *ANGPT2*) (Supplementary Fig. 16b-d). In particular, endothelial-to-mesenchymal transition (EndoMT) was captured across two progressive stages: Partial EndoMT, characterized by contractile-associated markers (*TAGLN* and *ACTA2*), and terminal EndoMT, dominated by extracellular matrix genes (*COL1A1* and *COL1A2*) (Supplementary Fig. 16c). In the endocardial compartment, quiescent endocardial cells, marked by canonical endocardial markers (*NPR3*, *INHBA*, and *NRG3*) transitioned into activated endocardial cells with upregulated *NRG1* and *BMP6* (Supplementary Fig. 16b). We modeled four distinct state-transition trajectories originating from quiescent counterparts toward angiogenic capillary, EndoMT, activated endocardial, and activated arterial fates (Fig. 3d and Supplementary Fig. 20c-f). Endothelial subtypes showed distinct proportional distributions across disease conditions (Supplementary Fig. 17a-b). Notably, Angiogenic capillary endothelial cells were consistently expanded in AMI, DCM, HCM, and ICM, indicating that microvascular remodeling is a common biological process across cardiac disease conditions (Supplementary Fig. 17c).

Cardiomyocytes were classified into nine distinct states, including mature cardiomyocytes, an electrically remodeled population: *HCN1*+*GRIA3*+, a pre-stressed state: *ANKRD1*+*NPPB*+, stressed state: *ANKRD1*++*NPPB*++, and a partially dedifferentiated state (Fig. 3e and Supplementary Fig. 18a-d) ^6,7,45–47^. Trajectory analysis inferred three major transitions originating from mature cardiomyocytes toward electrically remodeled (*HCN1*+*GRIA3*+), stressed (*ANKRD1*++*NPPB*++), and partially dedifferentiated cardiomyocytes (Fig. 3f and Supplementary Fig. 20g-i). Mature cardiomyocytes were broadly depleted across AMI, DCM, HCM, and ICM. Conversely, *HCN1*+*GRIA3*+ electrically remodeled cardiomyocytes were enriched across cardiomyopathies (DCM, HCM, and ICM), highlighting common electrophysiological remodeling (Fig. 3e-f).

GRN analysis revealed both shared and distinct regulatory programs across the nine cell-state transition trajectories (Fig. 3b, d, f). To elucidate hierarchical regulatory architecture governing human cardiac remodeling, we synthesized the nine independent trajectory-derived networks into a merged GRN. (Fig. 3g and Supplementary Fig. 20j). Surprisingly, known transcription factors accounted for 68.2% to 89.3% across individual trajectories and 76.0% in the merged GRN, confirming the biological fidelity of the inferred programs (Supplementary Fig. 20j, Supplementary Table 9). Several master regulators operated as pan-trajectory hubs such as *RORA*, *CEBPD*, *RUNX1*, *NR4A1*, and *MEIS2*, exhibiting extensive connectivity across multiple cellular compartments (Fig. 3g). In contrast, other TFs were dedicated to specific lineage transitions. Overall, these results indicate that cardiac remodeling is not limited to changes in a single cell type but instead involves cellular state transitions and regulatory programs across multiple major cardiac cell types.

### Cardiac transcriptional and regulatory gene sets exhibit heterogeneous enrichment across cardiovascular GWAS trait gene sets

To bridge our cardiac transcriptional and regulatory gene sets with human genetic susceptibility, we assessed the statistical enrichment between our cardiac gene sets (disease-associated DEGs, subtype-associated gene sets, and GRN-derived gene sets) and trait-specific GWAS-mapped gene sets (Supplementary Fig. 21). Significant enrichment was observed for a broad spectrum of cardiac gene sets across different traits, revealing multicellular genetic pleiotropy rather than a pattern restricted to a single feature (Supplementary Fig. 21).

Among the GWAS-mapped traits, atrial fibrillation showed significant enrichment across the largest number of cardiac gene sets, including fibroblast gene sets upregulated in ICM and HCM, endothelial, myeloid, and pericyte gene sets upregulated in AMI and ICM, and the smooth muscle cell gene set upregulated in AMI (Supplementary Fig. 21). The cardiomyocyte gene set upregulated in AMI also showed enrichment for myocardial infarction, coronary artery disease, and coronary atherosclerosis. Subtype-associated transcriptional gene sets also showed significant enrichment for several cardiovascular traits. The EndoMT gene set showed enrichment for abdominal aortic aneurysm and ischemic stroke, coronary artery disease. Among cardiomyocyte subtypes, the partially dedifferentiated cardiomyocyte gene set showed enrichment for several heart disease- and coronary artery disease-related traits, including heart disease, coronary atherosclerosis, and angina pectoris.

GRN-derived gene sets also showed significant enrichment for several traits (Supplementary Fig. 21). The matrifibrocyte GRN showed enrichment for coronary aneurysm, while the Angiogenic endothelial GRN showed enrichment for heart failure, coronary aneurysm, and coronary artery disease-related traits. Among cardiomyocyte GRNs, the Stressed cardiomyocyte GRN showed enrichment for coronary aneurysm and heart disease, whereas the Electrically remodeled pacemaker cardiomyocyte GRN showed enrichment for heart disease.

Overall, these results indicate that cardiovascular genetic associations were distributed across diverse cardiac transcriptional and regulatory gene sets rather than concentrated within a particular cell type or class of cardiac gene set.

### Integrated fibroblast signatures achieve the highest reference-compound retrieval performance

We next assessed whether disease signatures derived from the cardiac atlas could identify compounds with reported anti-fibrotic or cardioprotective activity. We constructed 257 disease signatures across fibroblasts, endothelial cells and cardiomyocytes using DEGs, GRN-derived genes, LVEF-associated genes and their intersections, separately for disease-upregulated and disease-downregulated genes (Supplementary Tables 10-12). Each signature was queried against the Connectivity Map (CMap), a large-scale database of drug-induced gene expression changes, to identify compounds that downregulated disease-upregulated genes or upregulated disease-downregulated genes. Compounds were ranked by the enrichment of these opposing responses across tested cell lines, doses and exposure times, with scores adjusted for signature size. To determine whether these rankings recovered compounds with established activity, we evaluated retrieval over a common set of 15,303 compounds using AUROC, AUPRC, BEDROC and NDCG against four literature-curated reference sets: anti-fibrotic compounds in any tissue (*n* = 161), cardiac anti-fibrotic compounds (*n* = 59), cardioprotective compounds (*n* = 99) and their union (*n* = 191; Supplementary Table 13).

Retrieval performance varied across signatures, reference sets and evaluation metrics (Supplementary Figs. 22-24; Supplementary Table 14). To identify the best-performing signatures across these evaluation settings, we integrated the 16 performance rankings using robust rank aggregation (RRA) (Supplementary Table 15). The highest-ranked signature comprised four disease-upregulated fibroblast genes shared by the myofibroblast GRN set from the terminal-state contrast, DESeq2-derived DEGs and LVEF-associated genes (Fig. 4a). Across the four reference sets, it achieved AUROCs of 0.870–0.900, AUPRCs of 0.057– 0.129, BEDROC scores of 0.125–0.213 and NDCG scores of 0.504–0.659 (Fig. 4b). Performance exceeded random expectations across all 16 metric-reference-set combinations (reference-label permutation tests, Benjamini-Hochberg-adjusted *P* < 0.01; Supplementary Fig. 22; Supplementary Table 14).

**Fig. 4.**
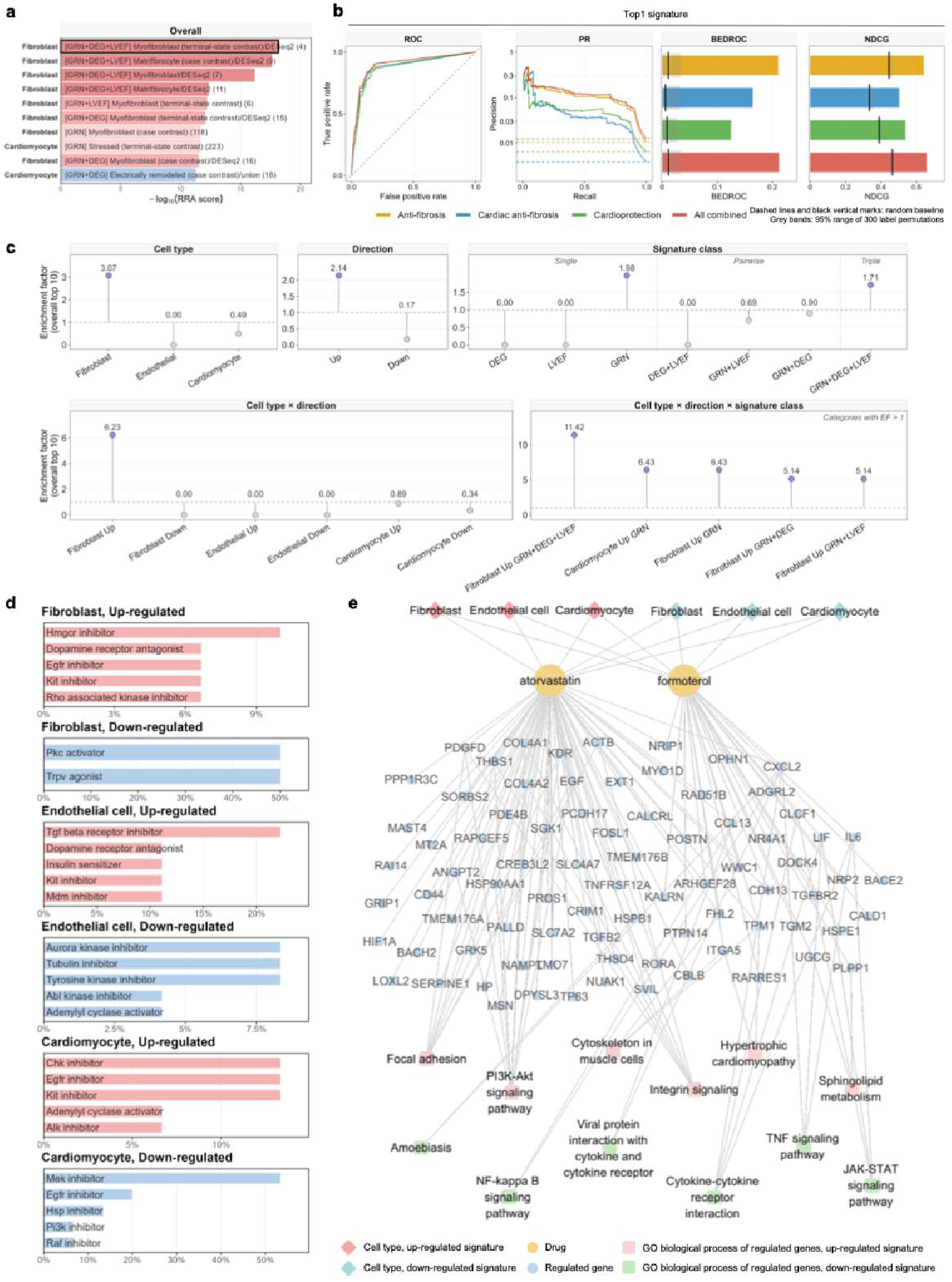
Evaluation of disease signatures for CMap-based compound prioritization in cardiac fibrosis. **a,** Top ten disease signatures ranked by robust rank aggregation (RRA) across four metrics and four reference sets. Bars show −log₁₀ (RRA score); parentheses indicate gene counts. Red and blue denote disease-upregulated and disease-downregulated signatures, respectively. Labels specify the cell type, signature class, and gene-selection configuration. **b,** Compound prioritization performance of the highest-ranked signature in a, shown by Receiver operating characteristic (ROC), precision–recall curves, BEDROC (_α_ = 160.9), and NDCG. Colors indicate the reference compound set used for evaluation. Dashed lines and black marks indicate random baselines; grey bands show the 95% range from 300 reference-label permutations. **c,** Enrichment factors for cell types, expression directions, signature classes and their combinations, calculated as each category’s proportion among the top ten divided by its proportion among all 257 signatures. Dashed lines indicate equal representation. Purple points denote enrichment factors > 1. **d,** Up to five most frequent MoAs among compounds with significant prediction scores from the leading signature in each cell type–direction group. Each compound’s score was compared with scores from 1,000 size-matched random gene sets, and compounds with empirical *P* < 0.01 were retained. **e,** Network linking atorvastatin and formoterol to drug-responsive disease-signature genes and enriched pathways. Diamonds denote the cell type–direction groups whose leading signatures were used to predict the compounds. Yellow circles represent compounds, blue circles signature genes and squares enriched pathways. Signature–compound edges indicate predictions from the corresponding leading signatures. Compound–gene edges connect compounds to genes shared between their CMap-derived drug-regulated gene sets and the disease signatures. Gene–pathway edges indicate membership in pathways enriched among these drug-responsive signature genes.

To assess whether high performance was concentrated in particular cell types, expression directions or signature classes, we compared the composition of the overall top ten with that of all 257 signatures. Eight of the ten highest-ranked signatures were fibroblast-derived (3.07-fold enrichment), and two were cardiomyocyte-derived (Fig. 4c). Disease-upregulated signatures accounted for nine of the top ten (2.14-fold enrichment). All ten were GRN-based, comprising GRN-only signatures and their intersections with DEG- and/or LVEF-derived gene sets (Fig. 4a). GRN-only and GRN+DEG+LVEF signatures showed 1.98-fold and 1.71-fold enrichment, respectively (Fig. 4c). All eight fibroblast signatures were disease-upregulated, corresponding to 6.23-fold enrichment for this combined category. Disease-upregulated fibroblast GRN+DEG+LVEF signatures occupied the first four positions and showed the highest enrichment (11.42-fold) when cell type, expression direction, and signature class were considered jointly.

We further examined which signatures best prioritized reference compounds in each cell type by reapplying RRA separately within the six cell type-direction groups (Supplementary Fig. 25). In fibroblasts, GRN+DEG+LVEF and DEG+LVEF signatures ranked first for disease-upregulated and disease-downregulated genes, respectively (Supplementary Fig. 25a). In both endothelial cells and cardiomyocytes, GRN-only signatures ranked first for disease-upregulated genes, whereas GRN+DEG signatures ranked first for disease-downregulated genes (Supplementary Fig. 25b,c).

Overall, GRN-based signatures ranked first in five of the six cell type-direction groups, with disease-upregulated fibroblast signatures integrating GRN, DEG and LVEF information achieving the highest overall reference-compound retrieval performance.

### Predicted compounds are linked to cell-type-specific biological characteristics

We next examined the compound rankings generated from the leading signature in each cell type-direction group, focusing on whether the predicted compounds had known MoAs relevant to cardiac fibrosis and remodeling (Supplementary Table 16). Among compounds with significant prediction scores (empirical *P* < 0.01), the predominant MoAs varied across cell types and expression directions (Fig. 4d). HMGCR inhibitors were most frequent among predictions from the disease-upregulated fibroblast signature, with ROCK and EGFR inhibitors also represented. These observations are consistent with to the reported suppression of fibroblast-to-myofibroblast transition and cardiac fibrosis by HMGCR inhibitors ^48^ and the role of ROCK signaling in cardiac fibroblast differentiation and myofibroblast function ^49^. TGF-β receptor inhibitors predominated among predictions from the disease-upregulated endothelial signature, consistent with the involvement of TGF-β-induced endothelial-to-mesenchymal transition (EndoMT), a process implicated in fibroblast generation during cardiac fibrosis ^37,50^. MEK and HSP inhibitors were prominent among predictions from the disease-downregulated cardiomyocyte signature, consistent with reported role of MEK-ERK signaling and HSP70-mediated responses in pathological cardiomyocyte remodeling ^51,52^. EGFR inhibitors were represented in predictions from both cardiomyocyte signatures, consistent with the reported attenuation of angiotensin II-induced cardiac remodeling by EGFR inhibition ^53^.

We further examined atorvastatin and formoterol, two reference compounds with distinct MoAs, to explore which signaling pathways might underlie their predicted effects. Using drug-induced gene expression data from CMap, we identified disease-signature genes regulated by these compounds and examined the pathways enriched among these genes (Fig. 4e). Atorvastatin, an HMGCR inhibitor with reported anti-fibrotic and cardioprotective properties ^54,55^, ranked highly among predictions from the disease-upregulated fibroblast signature. Disease-signature genes regulated by atorvastatin included *THBS1*, *LOXL2,* and *SORBS2*, and the associated gene set was enriched for focal adhesion and PI3K-Akt signaling. The PI3K-Akt association is consistent with evidence that atorvastatin suppresses TGF-β1-induced PI3K-Akt signaling and collagen I expression in cardiac fibroblasts and reduces myocardial fibrosis ^56^. Formoterol, a long-acting β2-adrenergic receptor agonist, ranked highly among the predictions from the disease-downregulated endothelial signature. Its associated signature genes included *IL6, LIF* and *CLCF1*, and were enriched for cytokine-cytokine receptor interaction and JAK-STAT signaling. The cytokine-cytokine receptor association is consistent with evidence that formoterol modulates TNF-α and IL-10 production by cardiac monocyte-derived macrophages and reduces myocardial fibrosis in a mouse model of coxsackievirus B3-induced myocarditis ^57^.

## Discussion

In this study, we constructed a large-scale integrated human cardiac single-cell atlas from publicly available datasets that included diverse anatomical regions, cardiovascular diseases, and clinical characteristics. This atlas enabled us to examine cardiovascular disease-associated remodeling across multiple levels, from cellular composition and transcriptional changes to cardiac function, disease-associated state transitions, regulatory programs, genetic associations, and computational drug repositioning. By bringing these analyses together within a single integrated resource, our study extends cardiac atlas analysis beyond cell type and state characterization toward a broader understanding of functional and molecular remodeling in cardiovascular disease.

At the atlas level, cellular composition and transcriptional changes exhibited distinct patterns across clinical, anatomical, and disease conditions, highlighting the heterogeneity of cardiac remodeling. While anatomical regions and disease categories were associated with substantial differences in cell type proportions, no statistically significant differences were observed across age or BMI groups. Furthermore, the association between LVEF and changes in cellular composition suggests that cardiac functional impairment is accompanied by remodeling across multiple cell populations. Disease-associated transcriptional changes also varied across cell types and disease conditions, suggesting that cardiovascular remodeling involves diverse cellular responses rather than a single shared transcriptional program. Notably, fibroblasts exhibited extensive disease-associated transcriptional changes despite showing no significant differences in cell type proportions across disease categories, indicating that changes in cellular abundance do not necessarily parallel transcriptional alterations. Together, these findings highlight the importance of integrating cellular composition and cell-type-specific transcriptional analyses to provide a more comprehensive understanding of cardiovascular disease-associated remodeling.

A key finding of this study was that cell-type-resolved gene expression profiles could be used to predict LVEF as a continuous measure of cardiac function. Although cardiomyocytes showed the highest predictive accuracy, fibroblasts, pericytes, endothelial cells, and myeloid cells also demonstrated substantial predictive performance, suggesting that transcriptomic information relevant to cardiac function is distributed across multiple cardiac cell populations. While previous single-cell research has linked disease-associated transcriptional programs and cellular trajectories to cardiac functional status ^18^, our study extends these findings by directly predicting continuous LVEF values from cell-type-specific transcriptomic profiles. This predictive capability may enable the estimation of LVEF from gene expression profiles in samples without available LVEF measurements, although further validation in independent cohorts is needed. Furthermore, SHAP analysis revealed largely distinct sets of predictive genes across cell types, despite shared enrichment of biological programs related to cardiac structure, contraction, and inflammatory signaling. These findings suggest that different cardiac cell populations capture distinct molecular features associated with cardiac dysfunction while reflecting common biological processes.

Further characterization of fibroblasts, endothelial cells, and cardiomyocytes revealed distinct disease-associated cellular states and state-transition trajectories. In fibroblasts, transitions from quiescent states toward matrifibrocyte and myofibroblast states were accompanied by different distributions across disease conditions, consistent with distinct programs of extracellular matrix remodeling and fibroblast activation^19,58^. Endothelial cells and cardiomyocytes likewise exhibited multiple remodeling-associated states and transition trajectories, indicating that cardiac remodeling involves cell-type-specific changes in cellular state^6,7^. Importantly, trajectory-associated GRN inference added a regulatory layer to these observations by identifying transcription factors and regulatory relationships associated with individual state transitions. This integration of cell-state and regulatory information provides a more mechanistic interpretation of disease-associated heterogeneity than subtype identification alone.

GWAS enrichment analysis provided an additional genetic context for these transcriptional and regulatory programs. Disease-associated, subtype-associated, and GRN-derived gene sets exhibited heterogeneous enrichment patterns across cardiovascular GWAS trait gene sets, depending on their cardiac cell type or subtype of origin. These results suggest that genetic associations with cardiovascular traits may be linked to different cellular and regulatory programs across cardiac cell populations. Rather than converging on a single cell type or molecular program, the biological relevance of these genetic associations may therefore depend on the cellular context in which the associated genes are expressed or regulated ^11,12,59^. However, these enrichment patterns reflect correspondence between genetically associated genes and cell-type-specific transcriptional or regulatory programs and do not establish direct genetic causality.

For computational drug repositioning, we constructed multi-source disease signatures by integrating GRN-derived genes, DEGs, and LVEF-associated genes across cardiac cell types and subtypes. The consistently strong performance of GRN-based signatures suggests that incorporating regulatory network information may provide complementary disease-relevant information beyond DEGs and LVEF-associated genes alone. Notably, the particularly high retrieval performance of integrated disease-upregulated fibroblast signatures highlights the relevance of fibroblast regulatory programs for prioritizing compounds with reported anti-fibrotic or cardioprotective activity. However, the relative contributions of these information sources varied across cell types and expression directions, indicating that optimal signature composition may depend on the underlying cellular and disease context.

The cell-type-specific distribution of predicted mechanisms of action suggests that disease signatures derived from different cardiac cell populations may prioritize compounds associated with distinct biological processes involved in cardiac remodeling. In particular, HMGCR and ROCK inhibitors were identified from fibroblast-derived signatures, TGF-β receptor inhibitors from endothelial-derived signatures, and MEK, HSP, and EGFR inhibitors from cardiomyocyte-derived signatures. These findings are consistent with previously reported roles of the corresponding signaling pathways in fibroblast activation, endothelial-to-mesenchymal transition, and pathological cardiomyocyte remodeling, suggesting that the predicted compounds reflect cell type-relevant mechanisms of cardiac disease. Furthermore, the prioritization of atorvastatin and formoterol provided additional insights into the molecular programs associated with individual compounds. Atorvastatin-associated signature genes were enriched for focal adhesion and PI3K-Akt signaling, consistent with previous evidence linking atorvastatin to the regulation of cardiac fibroblast activation and fibrosis ^56,60^. In contrast, formoterol-associated genes were enriched for cytokine-cytokine receptor interactions and JAK-STAT signaling, suggesting potential involvement of inflammatory signaling pathways in its predicted effects ^61,62^. Together, these findings suggest that integrating cell-type-specific disease signatures with drug-induced transcriptional profiles can prioritize compounds associated with biologically relevant remodeling processes and generate mechanistic hypotheses for further experimental validation.

This study has several limitations. First, the atlas was constructed from public datasets generated using different protocols, tissue sampling strategies, and disease definitions, which may introduce residual technical or cohort-specific biases despite integration. Second, compositional analyses based on dissociated single-cell or single-nucleus data may be influenced by sampling efficiency, tissue region, and cell-type recovery differences. Third, clinical metadata were incomplete for some donors, limiting the number of samples available for LVEF prediction and certain stratified analyses. Further validation in independent cohorts is needed to assess the generalizability of the LVEF prediction models. Finally, drug predictions based on perturbational transcriptomic profiles may not fully reflect drug responses in cardiac tissues and require experimental validation in appropriate cellular and in vivo models.

Overall, this study provides an integrated framework linking human cardiac single-cell atlas construction with disease-state annotation, regulatory network inference, cardiac function prediction, and therapeutic candidate prioritization. By combining GRN-derived genes, DEGs, and LVEF-associated genes, our approach captures complementary aspects of cardiovascular disease biology and supports the prioritization of compounds with reported anti-fibrotic or cardioprotective activity. These findings suggest that regulatory network-anchored, multi-source disease signatures may provide a useful strategy for future drug repurposing studies. As additional single-cell datasets with richer clinical annotations become available, this framework could be extended to refine disease subtype-specific mechanisms, identify patient-stratified therapeutic candidates, and support the development of precision medicine approaches for cardiovascular disease.

## Methods

### Data acquisition and preprocessing

Previously generated cardiac single-cell transcriptomic datasets were obtained as .h5ad files containing count matrices. When quality control (QC) had already been performed in the original study, the processed data were used as provided (Supplementary Table 1). For datasets without prior QC, doublets were identified using Scrublet ^63^ with default parameters and an automatically determined doublet-score threshold. Cells in the upper 2% and lower 1% of the total-count distribution and those in the lowest 1% of the detected-gene distribution were removed. When all cells in a dataset had at least 1,000 total counts, the minimum observed total count was used as the lower threshold instead of the first percentile. These procedures constituted the primary QC (Supplementary Table 2). Datasets were restricted to the intersection of genes across all datasets and concatenated. Additional QC was then performed by removing cells expressing fewer than 200 genes and genes detected in fewer than three cells. Doublet detection was repeated separately for each biological sample using Scrublet with default parameters. Cells with mitochondrial transcripts representing more than 15% of total expression were excluded. Mitochondrial genes and *MALAT1* were removed before downstream analyses (Supplementary Table 2).

### Integration method benchmarking and selection

To select an optimal integration method, we benchmarked the performance of different batch correction approaches. Six representations were evaluated: uncorrected PCA, Harmony ^64^, scVI ^65^, scANVI ^66^, scPoli ^67^, and a BBKNN ^68^-derived UMAP representation. To reduce computational requirements while maintaining representation across samples, 10% of cells were randomly selected within each sample batch. This procedure was independently repeated five times to generate five subsampled datasets. Integration performance was assessed using scib-metrics ^10^. Biological conservation was evaluated using isolated-label conservation, K-means normalized mutual information, K-means adjusted Rand index, cell-type silhouette score, and cell-type local inverse Simpson’s index (cLISI). Batch correction was evaluated using the batch silhouette score, integration local inverse Simpson’s index (iLISI), kBET within cell types, graph connectivity, and principal-component regression comparison. The total score was calculated using the default weighting of 60% biological conservation and 40% batch correction. scANVI consistently achieved the highest total score across the five subsampled datasets and was selected for final atlas integration.

### scANVI integration, clustering, and cell type annotation

For atlas integration, 2,000 highly variable genes (HVGs) were selected. An scVI model was first trained on the cardiac dataset and subsequently used to initialize a semi-supervised scANVI model. Before model training, cell type annotations from the original studies were mapped to a common set of labels (Supplementary Table 3). These annotations were used as training labels for scANVI, with cells annotated as Unknown treated as unlabeled. The scANVI model was trained for 30 epochs with 100 cells sampled per annotated class. A neighborhood graph was constructed from the scANVI latent representation using 100 nearest neighbors, followed by UMAP visualization and Leiden clustering at a resolution of 0.8. Cell types were manually assigned based on UMAP localization, reference annotations, and cluster-enriched genes. Marker genes were identified using the Wilcoxon rank-sum test implemented in Scanpy ^69^. The top 25 genes from each cluster were compared with established cell type markers obtained from Azimuth ^26^. Clusters with consistent transcriptional profiles and marker expression were merged before final annotation.

### Pseudobulk data generation

Cell-type-specific pseudobulk profiles were generated using the full-gene raw count matrix. Cells were grouped by their final cell type annotation and biological sample, and raw counts were summed gene-wise across all cells within each sample-cell type combination to generate a single pseudobulk profile. Profiles with fewer than 1,000 total counts across all genes were excluded. Relevant sample-level metadata, including donor, disease status, anatomical region, age, sex, body mass index, left ventricular ejection fraction (LVEF), and experimental information, were retained for downstream comparisons.

### Cross-dataset reproducibility assessment

Cross-dataset reproducibility of cell-type-specific transcriptional profiles was assessed using pseudobulk expression data. Pseudobulk count profiles were grouped by source dataset and manually annotated cell type, normalized to logCPM, and filtered to retain genes detected in at least 5% of pseudobulk profiles. For each dataset-cell type pair, a mean expression profile was calculated. A leave-one-dataset-out reference profile was then generated by averaging the corresponding cell type profiles from all other datasets. Spearman correlation was calculated between each dataset-specific profile and its corresponding reference profile.

### Cell type composition analysis across clinical and anatomical metadata

Cell type composition was assessed across five metadata variables: age, body mass index (BMI), left ventricular ejection fraction (LVEF), anatomical region, and disease. Donors were treated as the biological units of replication. Cell type proportions were calculated separately for each donor in age, BMI, LVEF, and disease analyses, and for each donor-region combination in anatomical region analyses. Cell types not detected within a given biological unit were assigned a proportion of zero. Groups represented by fewer than five donors were excluded from statistical testing.

Differences in cell type proportions across age, BMI, LVEF, and disease groups were evaluated using the Kruskal-Wallis test. Anatomical region comparisons were performed using the donor-blocked Skillings-Mack test to account for repeated and incompletely matched regional measurements. Omnibus *P* values were adjusted across the 14 major cell types using the Benjamini-Hochberg procedure separately for each metadata variable. An adjusted *P* value < 0.05 was considered statistically significant.

Post-hoc pairwise comparisons were performed only for cell types with significant adjusted omnibus results. Dunn’s test was used for age, BMI, LVEF, and disease comparisons, whereas a partially matched Wilcoxon signed-rank/rank-sum (SR-MW) test was used for anatomical regions to incorporate both paired and unpaired donor observations. Pairwise *P* values were adjusted using the Holm procedure within each metadata variable-cell type combination. Differences in cell type composition were expressed as differences in median cell type proportions between groups, measured in percentage points. All analyses were performed independently for each metadata variable without adjustment for additional clinical or technical covariates.

### Cell-type-specific differential expression analysis

Differential expression analysis was performed separately for each cell type using pseudobulk raw counts and PyDESeq2 ^70,71^. Each comparison required at least three biological replicates per group. Genes were retained if they had at least 50 total counts across all samples included in the comparison and were detected in at least three samples. Size factors were estimated using the poscounts method to accommodate the large number of zero counts commonly observed in pseudobulk datasets. Differential expression was assessed at both the overall disease and individual disease levels. For the overall disease comparison, samples from all disease categories were pooled into a single disease group and compared with normal controls. For disease-specific analyses, each individual disease group was separately compared with normal controls. Differentially expressed genes (DEGs) were defined as those with a Benjamini-Hochberg-adjusted *P* value < 0.05 and an absolute log_2_ fold change of at least 1 (|log_2_FC| ≥ 1).

### Pseudobulk data selection and preprocessing for LVEF prediction

From the 188 donors in the integrated atlas, 117 with documented LVEF measurements (30 Normal, 62 DCM, and 25 HCM) were retained for the prediction analysis (Supplementary Table 5). Within each cell type, the top 2,000 highly variable genes (HVGs) were selected using the Scanpy^69^ implementation of the variance-stabilizing transformation. Four hemoglobin genes (*HBB*, *HBD*, *HBA2*, *HBA1*) were excluded to mitigate confounding by blood-derived transcripts. Donors lacking LVEF annotations were excluded from the modeling step. LVEF values were expressed as proportions on a 0 to 1 scale throughout.

Raw pseudobulk counts underwent log_2_ transformation followed by quantile normalization to a standard normal distribution (scikit-learn quantile_transform with output_distribution = normal, axis = 1). Because this normalization^72^ already maps each sample’s expression values to a standard normal form, no additional feature-wise standardization was applied to the main MLP training pipeline.

### Multilayer perceptron architecture

For each of the 12 cell types, an independent multilayer perceptron (MLP) was trained to predict LVEF as a continuous outcome. The MLP comprised four hidden layers (512 → 256 → 128 → 64 units), forming a funnel that distilled approximately 2,000 input features into compressed latent representations. Each of the first three hidden layers applied ReLU activation, batch normalization, and dropout (rates 0.3, 0.3, and 0.2 in order). The fourth hidden layer applied ReLU only. A sigmoid output unit constrained predictions to the 0 to 1 range, matching the LVEF scale.

The MLP was implemented in PyTorch^73^. Optimization used the Adam optimizer with a learning rate of 0.001 and mean squared error loss. Training proceeded for up to 200 epochs with early stopping triggered when the validation loss failed to improve for 10 consecutive epochs. The training batch size was 16, and the final incomplete batch was discarded during training to maintain consistent batch-normalization statistics. The random seed was fixed at 42 across all stochastic components.

### Cross-validation and performance evaluation

Model performance was evaluated using 10-fold stratified group cross-validation. Folds were grouped by donor so that all samples from a given donor were confined to a single fold, eliminating donor-level information leakage. Stratification on disease label (Normal, DCM, HCM) ensured that the LVEF spectrum was represented in each fold. Within each fold, sample-level predictions were averaged per donor, and donor-level root mean squared error (RMSE), mean absolute error (MAE), and the coefficient of determination (*R*^2^) were computed. Fold-wise metrics are reported as mean ± standard deviation across the ten folds (Supplementary Table 6).

### Baseline models

XGBoost^30^ and ElasticNet^31^ were trained on all 12 cell types as baseline models under the same 10-fold stratified group cross-validation and donor-level evaluation protocol. All three models received identically preprocessed input. Fold-wise *z*-score standardization (fitted on the training partition and applied to the validation partition) was applied to ElasticNet only, as regularized linear models are sensitive to feature scale, whereas the MLP and XGBoost are scale-invariant. Baseline hyperparameters were tuned by grid search with inner 5-fold group *K*-fold cross-validation grouped by donor (Supplementary Fig. 12).

### Cell type prioritization based on LVEF prediction

Five cell types (cardiomyocyte, fibroblast, pericyte, endothelial, and myeloid) were prioritized based on two complementary criteria. First, all five achieved prediction performance within a comparable RMSE range (0.094–0.120) that was clearly below that of the remaining seven cell types. Second, these five populations represent the core cellular compartments of fibrotic cardiac remodeling^28,29^, comprising the contractile unit (cardiomyocyte), extracellular matrix deposition (fibroblast), microvascular stabilization (pericyte), vascular barrier and angiogenesis (endothelial), and the immune response (myeloid). Neuronal cells achieved comparable predictive performance (RMSE = 0.123, *R*^2^ = 0.640) but were excluded because they are not part of the cellular circuitry of cardiac fibrosis.

### SHAP-based gene importance and ranking stability

To identify the molecular basis of prediction, the best-performing fold of each cell-type MLP was selected by minimum RMSE. The sigmoid output layer was removed so that SHAP values would be computed on the logit-scale output, which provides a more interpretable additive feature attribution. For each retained cell type, the corresponding MLP was applied to the full donor cohort (Normal, DCM, and HCM combined), and per-sample SHAP values were computed using the DeepExplainer implementation^35^ of the shap Python package. A random subset of 100 training samples served as the background distribution for SHAP estimation. Gene importance was summarized as the rank-sum across samples of per-sample absolute SHAP values, and the 500 genes with the highest aggregate importance were retained as the cell-type-specific SHAP gene list (Supplementary Table 7).

The stability of the SHAP-based gene rankings was assessed with two complementary tests (Supplementary Fig. 13). Under donor perturbation, individual donors were iteratively withheld and the MLP was re-trained on the remaining 116 donors (10 iterations per cell type); the resulting top-*N* gene sets (*N* = 50, 100, 200, 300, 400, 500, and 1,000) were compared against the full-cohort ranking via the Jaccard index. The mean Jaccard index exceeded 0.97 across the entire range of *N* for all five cell types, indicating that the rankings are highly robust to donor-level perturbation (Supplementary Fig. 13a).

### Directional classification and functional enrichment of SHAP-based genes

To distinguish genes whose expression contributes positively versus negatively to predicted LVEF, the per-gene Pearson correlation between each sample’s SHAP value and its standardized expression was computed within each cell type. Genes with a positive correlation were labeled Positive, indicating that higher expression predicts higher LVEF. Genes with a negative correlation were labeled Negative, indicating that higher expression predicts lower LVEF. Gene Ontology Biological Process (GO:BP) over-representation analysis was performed separately for each cell type × direction gene set using clusterProfiler^74^ with the org.Hs.eg.db annotation. Redundant terms were collapsed using the clusterProfiler::simplify function with Wang semantic similarity (cutoff 0.7). Statistical significance was assessed using Benjamini-Hochberg-adjusted *P* < 0.05 and *q* < 0.20. From the non-redundant enrichment output (Supplementary Table 8), representative terms for Fig. 4d were selected on two criteria: each term had to reflect both an established function of the corresponding cell type and a recognized axis of cardiac dysfunction or homeostasis.

### Subtype annotation and functional enrichment analysis

Fibroblasts, endothelial cells, and cardiomyocytes were separately subset from the integrated cardiac atlas, retaining only single-nucleus RNA-seq data from the left ventricle (LV) of Normal, DCM, HCM, ICM, and AMI samples. Within each cell type, scVI was applied for data integration, followed by subclustering. Cell subtypes were manually annotated based on canonical marker gene expression, subcluster-specific differentially expressed genes (DEGs), and Gene Ontology (GO) and pathway enrichment results. Differential expression analysis between subclusters was performed using the Wilcoxon rank-sum test implemented in Scanpy ^69^. GO and pathway enrichment analyses were performed using subcluster-enriched genes with the following databases: KEGG_2021_Human ^75^, Reactome_Pathways_2024 ^76^, MSigDB_Hallmark_2020 ^77^, GO_Biological_Process_2025 ^78^, and WikiPathways_2024_Human ^79^. Subclusters with similar marker expression, transcriptional signatures, and functional enrichment profiles were merged when appropriate before final subtype annotation.

### Pseudotime and gene regulatory network inference

For trajectory analysis, lineage-specific cell populations were selected based on subtype annotations, and their count matrices, metadata, and UMAP coordinates were extracted. The extracted data were imported into Seurat ^80^ and converted into Monocle3 ^81^ cell_data_set objects. Precomputed UMAP coordinates were retained, and trajectory graphs were inferred using Monocle3 with cluster_cells, learn_graph, and order_cells. Root states were manually assigned based on lineage structure and marker gene expression, and cell-level pseudotime values were calculated for each trajectory. For regulatory network analysis, expression matrices were ordered according to Monocle3-derived pseudotime. Pseudotime-ordered expression matrices, cell pseudotime vectors, and cell inclusion vectors were used as input for FastTENET ^82^ to infer pseudotime-associated regulatory relationships.

### Compilation of cardiac-related GWAS gene sets and enrichment analysis

Cardiac-related genome-wide association study (GWAS) traits were collected from the GWAS Catalog ^83^. Diseases and traits identified through a search for “heart disease” were combined with cardiovascular-related traits manually selected from the complete GWAS Catalog trait list. These included coronary artery disease, atrial fibrillation, heart failure, myocardial infarction, aortic stenosis, hypertrophic cardiomyopathy, hypertension-related conditions, aortic diseases, and peripheral vascular diseases. After removing duplicates, 481 cardiac- or cardiovascular-related traits were retained. GWAS-mapped genes were extracted from the MAPPED_GENE field and grouped by MAPPED_TRAIT to construct trait-specific gene sets.

Three categories of cardiac gene sets were used for enrichment analysis: disease-associated gene sets, subtype-specific marker genes, and gene regulatory network (GRN)-derived genes. Disease-associated gene sets were constructed from cell-type-specific comparisons of AMI, DCM, HCM, and ICM, retaining genes with log_2_ fold changes ≥ 1. Subtype-specific marker genes were selected from cardiomyocyte, fibroblast, and endothelial subtypes using an adjusted *P* value < 0.05 and log_2_ fold change thresholds of > 0.7 for cardiomyocytes and > 1.0 for fibroblasts and endothelial cells. GRN-derived gene sets consisted of all unique genes represented in each inferred regulatory network. Enrichment between cardiac gene sets and GWAS trait-specific gene sets was evaluated using a one-sided hypergeometric test. The background universe comprised all unique GWAS-mapped genes, and cardiac gene sets were restricted to genes within this background. *P* values were calculated based on the observed overlap between gene sets and adjusted using the Benjamini-Hochberg procedure across GWAS traits separately for each cardiac gene set. An adjusted *P* value ≤ 0.05 was considered statistically significant.

### Construction of disease signatures for drug prioritization

Disease signatures were constructed for fibroblasts, endothelial cells and cardiomyocytes using DEG-, GRN- and LVEF-based gene selection. Disease-upregulated and disease-downregulated genes were analyzed separately. Pairwise and triple signatures were defined by intersections of gene sets within the same cell type and expression direction, yielding seven classes: DEG, GRN, LVEF, DEG+GRN, DEG+LVEF, GRN+LVEF and DEG+GRN+LVEF. Identical gene sets were consolidated within each signature class, cell type and direction. Empty gene sets were excluded, and only signatures containing at least one gene were retained. The final collection comprised 257 signatures: 67 fibroblast signatures (33 upregulated and 34 downregulated), 86 endothelial signatures (46 upregulated and 40 downregulated) and 104 cardiomyocyte signatures (29 upregulated and 75 downregulated; Supplementary Table 10).

DEG-based signatures were derived from pseudobulk comparisons between normal and diseased samples using DESeq2 (v1.46.0) ^71^ and edgeR (v4.4.2) ^84^. Four configurations were considered: genes identified by DESeq2, genes identified by edgeR, their intersection and their union. Fibroblast DEGs were selected at an adjusted *P* value < 0.05 and an absolute log_2_ fold change > 1.5; endothelial and cardiomyocyte DEGs were selected at an adjusted *P* value < 0.001 and an absolute log_2_ fold change > 1. Cell-type-specific sample composition, analysis settings and gene counts are provided in Supplementary Table 11.

LVEF-based signatures were derived from the 500 highest-ranked genes by SHAP importance in the LVEF prediction model for each cell type. Genes with significant differential expression between normal and diseased samples (false discovery rate (FDR) < 0.05) were retained and separated according to the sign of the log_2_ fold change.

GRN-based signatures comprised unique TFs and their target genes from nine trajectory-specific networks across three major cardiac cell types. directional signatures were defined by differential expression between cell subtypes ordered along pseudotime toward a disease-associated state. For trajectories with two subtypes, a single case-contrast signature was generated by comparing the later versus earlier subtype. For trajectories with three or more subtypes, two signatures were derived: a case-contrast signature, comparing all later subtypes pooled together versus the earliest subtype, and a terminal-contrast signature, comparing the terminal subtype versus all preceding subtypes pooled together. For three ordered subtypes (1-3), these comparisons corresponded to 2-3 versus 1 and 3 versus 1-2, respectively. Genes with FDR < 0.05 were separated into upregulated and downregulated components according to positive and negative log fold changes. Contrast names are indicated in parentheses after subtype names; labels without parentheses denote the full GRN gene set.

To reduce the inclusion of compensatory responses, all TFs in the GRNs were reviewed for literature evidence linking increased or decreased expression to compensatory responses to heart failure or fibrosis in the corresponding cell type (Supplementary Table 11). TFs were classified as compensatory when their expression trends along pseudotime-ordered single-cell trajectories matched the direction reported for the compensatory response. These TFs and their exclusive targets, defined as genes not targeted by any other TF in the GRN, were excluded. These exclusions were applied during gene selection for all DEG-, LVEF-, and GRN-based signatures.

### Compound prioritization using CMap

Compounds or drugs were prioritized using the Expanded CMap LINCS Resource 2020 (beta release) ^85^, which contains 720,216 Level 5 perturbation profiles of about 34,418 compounds across 230 cell lines. Each profile summarizes replicate expression responses for 12,328 genes under a specified cell line, concentration and exposure time. We retained compound perturbation profiles classified as gold quality, based on replicate concordance of at least 0.2 and a 25th-percentile self-connectivity rank within the top 5%. Replicate concordance was measured as the 75th percentile of pairwise Spearman correlations between replicate profiles. The retained profiles represented 15,303 compounds, forming the common screening library used for all disease signatures. For each retained profile, the 100 genes with the highest and lowest moderated *z*-scores were selected as the drug-induced upregulated and downregulated gene sets, respectively.

Following the signature-reversal principle ^86^, disease-upregulated signatures were compared with compound-downregulated gene sets, and disease-downregulated signatures with compound-upregulated gene sets. Gene overlap was assessed for each perturbation profile using a hypergeometric test with the 12,328 genes as the background. For each query signature, profiles were ranked by overlap enrichment. A one-sided Fisher’s exact test was then used to assess whether profiles associated with each compound were overrepresented in the top 1% of this ranking, relative to their frequency in the screened library. Compound enrichment scores were calculated as −log_10_(*P*), including for compounds without profiles in the top 1%.

Because query signature size can influence compound enrichment scores, scores were normalized against a size-matched null distribution. For each query signature, 1,000 random gene sets of matching size were sampled without replacement within each set from the 12,328 background genes and analyzed using the same compound prioritization procedure. For each compound, the observed enrichment score was standardized as *Z* = (*S* − *μ*_null_)/*σ*_null_, where *S* denotes the observed −log_10_(*P*) score, and *μ*_null_ and *σ*_null_ denote the mean and standard deviation of the scores obtained from the random gene sets. Compounds were ranked in descending order of these standardized scores, and the resulting rankings were used for all subsequent performance evaluations.

### Literature-curated reference drugs

Reference compounds or drugs were curated from the screened CMap perturbagen library through PubMed searches (Supplementary Table 13). Compounds were included when at least one primary study reported anti-fibrotic or cardioprotective activity. Four reference sets were defined: (i) anti-fibrotic activity in any tissue (anti-fibrosis, *n* = 161), (ii) anti-fibrotic activity specifically in cardiac tissue (cardiac anti-fibrosis, *n* = 59), (iii) cardioprotective activity (cardioprotection, *n* = 99), and (iv) their union (combined, *n* = 191). The cardiac anti-fibrosis set was a subset of the anti-fibrosis set, whereas the cardioprotection set partially overlapped both.

### Evaluation of drug prioritization performance

Each signature-derived ranking of the 15,303 compounds was evaluated against each reference set using the area under the receiver operating characteristic curve (AUROC)^87^, area under the precision-recall curve (AUPRC) ^88^, Boltzmann-enhanced discrimination of receiver operating characteristic (BEDROC)^89^, and normalized discounted cumulative gain (NDCG) ^90^, yielding 16 metric-reference-set combinations per signature (Supplementary Table 14). AUROC assessed discrimination between reference compounds and all other compounds, whereas AUPRC complemented this assessment under the class imbalance arising from the small proportion of reference compounds ^91^. BEDROC was calculated with a decay parameter of *α* = 160.9 to emphasize enrichment of reference compounds near the top of the ranking. NDCG was calculated over the full ranked list to account for the positions of reference compounds.

To assess significance relative to random retrieval, reference-compound labels were permuted 300 times while holding each compound ranking fixed and preserving the number of reference compounds. All four metrics were recalculated after each permutation. One-sided empirical *P* values were calculated as (*b* + 1)/301, where *b* is the number of permutations yielding a metric value greater than or equal to the observed value. Permutation distributions were used for significance assessment and graphical comparison; observed metric values were used directly for subsequent signature ranking.

### Rank aggregation and comparison of signature classes

Robust rank aggregation (RRA) ^92^ integrated signature performance across four evaluation metrics and four reference sets. For the overall analysis, all 257 signatures were ranked in descending order of their observed values within each of the 16 metric-reference-set combinations, irrespective of cell type or disease-associated expression direction. The resulting 16 ranked lists were submitted to RRA, and the ten signatures with the lowest RRA scores were reported. Enrichment factors were calculated as the proportion of signatures in a category among the top ten divided by its proportion among all 257 signatures.

For cell-type-specific analyses, signatures were partitioned into disease-upregulated and disease-downregulated groups within each cell type. The 16 rankings were recalculated within each of these six groups and integrated separately using RRA. One signature with the lowest RRA score was selected per group, and the resulting six compound rankings were used for subsequent mechanism-of-action (MoA) profiling and drug-gene-pathway analyses.

### Predominant MoA among significant compound predictions

For compounds predicted from each of the six signatures selected by RRA, empirical *P* values were calculated by comparing each compound’s prediction score with its corresponding null distribution obtained from 1,000 random gene sets matched to the signature size. Compounds with empirical *P* < 0.01 were retained for MoA analysis. Drug MoA annotations provided by CMap were collected for the retained compounds. The count for each MoA was divided by the total number of MoA annotations among retained compounds and expressed as a percentage.

## Fundings

This work was supported by the National Research Foundation of Korea (NRF) grant funded by the Korea government (MSIT) (RS-2023-00220207, RS-2024-00342721, RS-2024-00440285) and G-LAMP Program funded by the Ministry of Education (No. RS-2025-25441317).

## Notes

### Competing Interest Statement

The authors have declared no competing interest.

