## Supplementary Figures for "A heart cell atlas reveals cell-type diversity enabling prediction of disease severity and drug response"

[@] Correspondence to Junil Kim (junilkim@ssu.ac.kr), Haeseung Lee (haeseung@pusan.ac.kr) or Inuk Jung (inukjung@gmail.com).


### Supplementary Materials

**a**

| | Bio conservation | | | | | Batch correction | | | | | Aggregate score | | |
| --- | --- | --- | --- | --- | --- | --- | --- | --- | --- | --- | --- | --- | --- |
| **Method** | Isolated labels | KMeans NMI | KMeans ARI | Silhouette label | cLISI | Silhouette batch | iLISI | KBET | Graph connectivity | PCR comparison | Batch correction | Bio conservation | Total |
| **X_scANVI** | 0.65 | 0.70 | 0.71 | 0.61 | 1.00 | 0.75 | 0.02 | 0.59 | 0.89 | 0.75 | 0.60 | 0.73 | 0.68 |
| **X_scPoli** | 0.75 | 0.65 | 0.59 | 0.59 | 1.00 | 0.70 | 0.01 | 0.55 | 0.83 | 0.66 | 0.55 | 0.71 | 0.65 |
| **X_scVI** | 0.66 | 0.62 | 0.42 | 0.52 | 1.00 | 0.83 | 0.02 | 0.56 | 0.83 | 0.79 | 0.61 | 0.65 | 0.63 |
| **X_pca_harmony** | 0.49 | 0.61 | 0.40 | 0.58 | 1.00 | 0.81 | 0.02 | 0.61 | 0.61 | 0.82 | 0.57 | 0.61 | 0.60 |
| **X_pca** | 0.68 | 0.65 | 0.55 | 0.51 | 1.00 | 0.85 | 0.01 | 0.51 | 0.80 | 0.00 | 0.43 | 0.68 | 0.58 |
| **X_scanorama** | 0.72 | 0.57 | 0.43 | 0.48 | 1.00 | 0.78 | 0.01 | 0.48 | 0.49 | 0.32 | 0.42 | 0.64 | 0.55 |

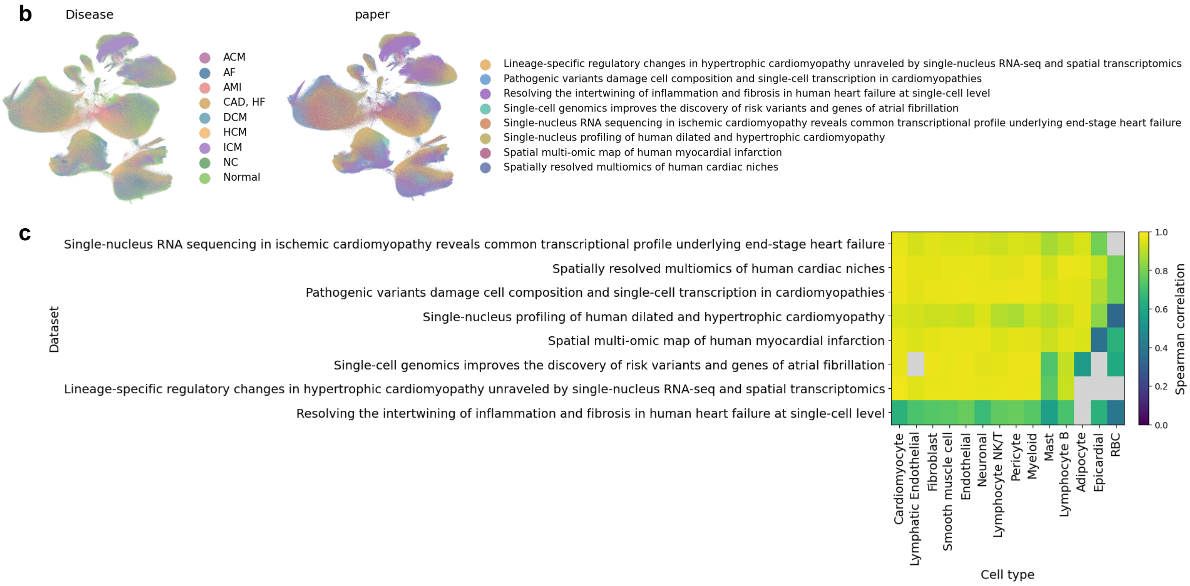


**Supplementary Fig. 1. Benchmarking and validation of atlas integration.**

**a,** Comparison of six data representations based on biological conservation, batch correction, and aggregate integration scores. The total score was calculated by weighting biological conservation and batch correction at 60% and 40%, respectively. **b,** UMAP visualizations of the integrated atlas colored by disease category and source study. **c,** Cross-dataset reproducibility of cell type-specific transcriptional profiles assessed using pseudobulk expression data. Heatmap colors indicate Spearman correlations between each dataset-specific expression profile and the corresponding leave-one-dataset-out reference profile.

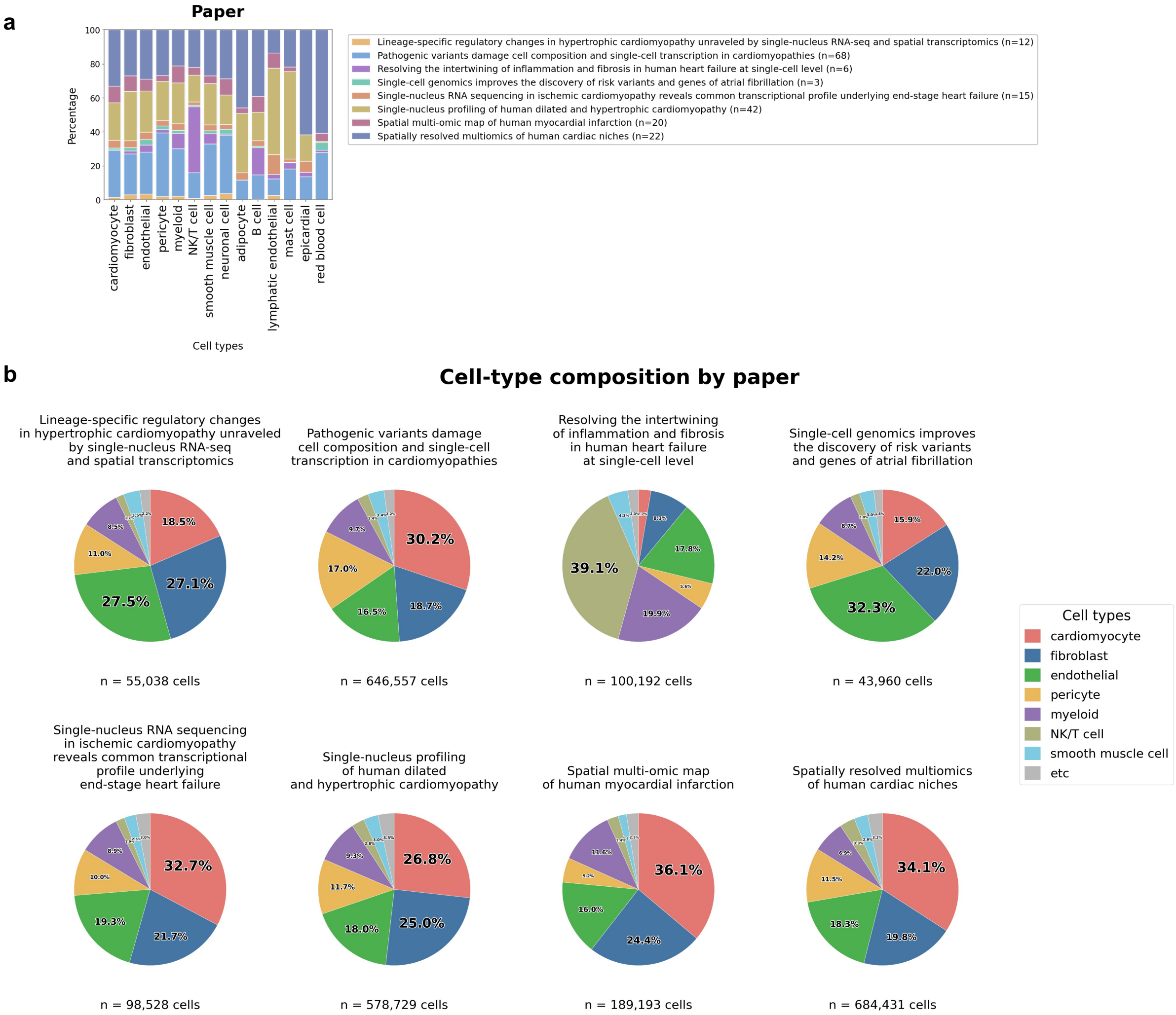


**Supplementary Fig. 2. Cell type composition across source studies.**

**a,** Distribution of source studies across the 14 major cell types. Stacked bars show the proportion of cells originating from each source study within each cell type. **b,** Pie charts showing cell type composition within each source study. The total number of cells contributed by each study is indicated below the corresponding pie chart.

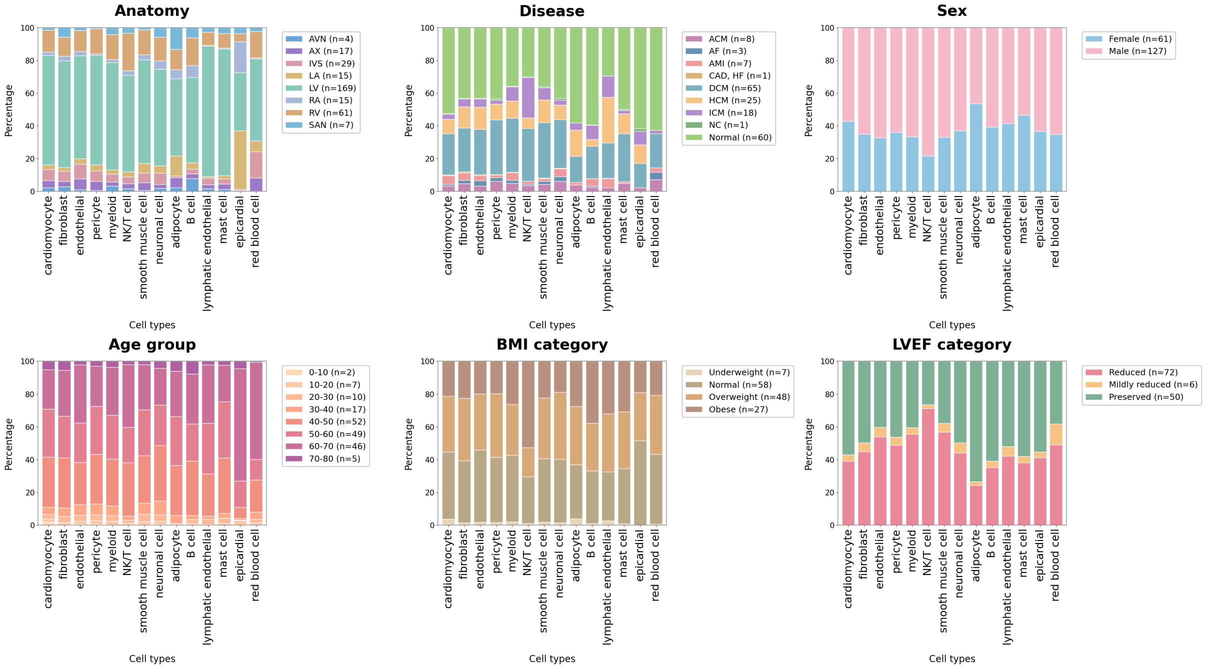


**Supplementary Fig. 3. Demographic, anatomical, and clinical metadata distributions across cell types.**

Stacked bar plots showing the distributions of anatomical regions, disease categories, sex, age groups, BMI categories, and LVEF categories within each major cell type. Each colored segment represents the proportion of cells belonging to the corresponding metadata category.

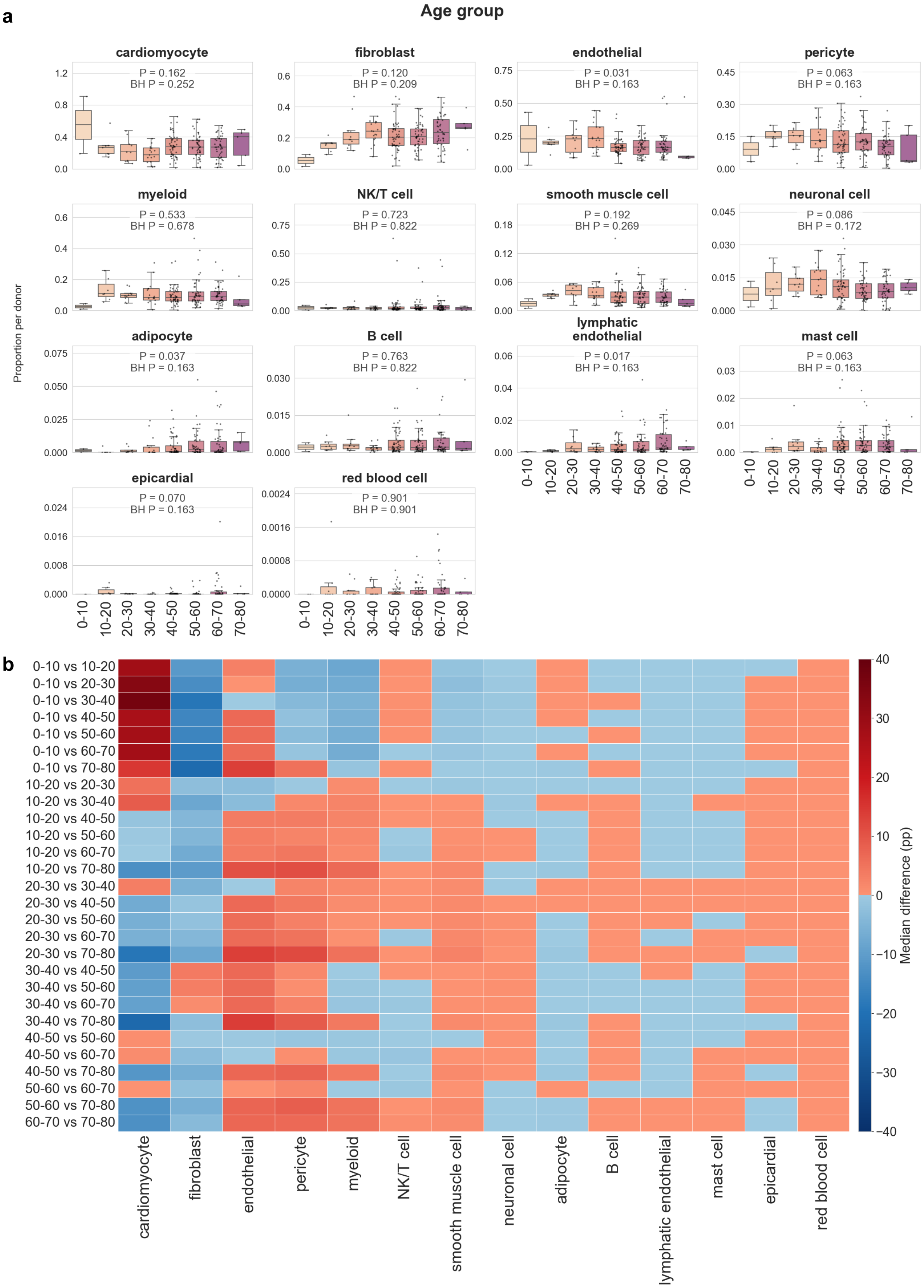


**Supplementary Fig. 4. Cell type composition across age groups.**

**a,** Box plots showing donor-level proportions of the 14 major cell types across age groups. Each point represents one donor. Boxes extend from the first to the third quartile, center lines indicate medians, and whiskers extend to the most extreme observations within 1.5 times the interquartile range (IQR). Overlaid points represent all observations, including values beyond the whiskers. Differences were assessed using the Kruskal–Wallis test, followed by Benjamini–Hochberg (BH) correction across cell types. $P$ and BH $P$ denote the unadjusted and BH-adjusted omnibus $P$ values, respectively. Only groups with at least five donors were included in statistical testing, although groups with fewer donors are displayed for descriptive purposes. **b,** Heatmap showing pairwise differences in median cell type proportions between age groups, expressed in percentage points. Red and blue indicate higher and lower median proportions in the first group relative to the second group, respectively. No post-hoc comparisons were performed because none of the cell types reached statistical significance after BH correction.

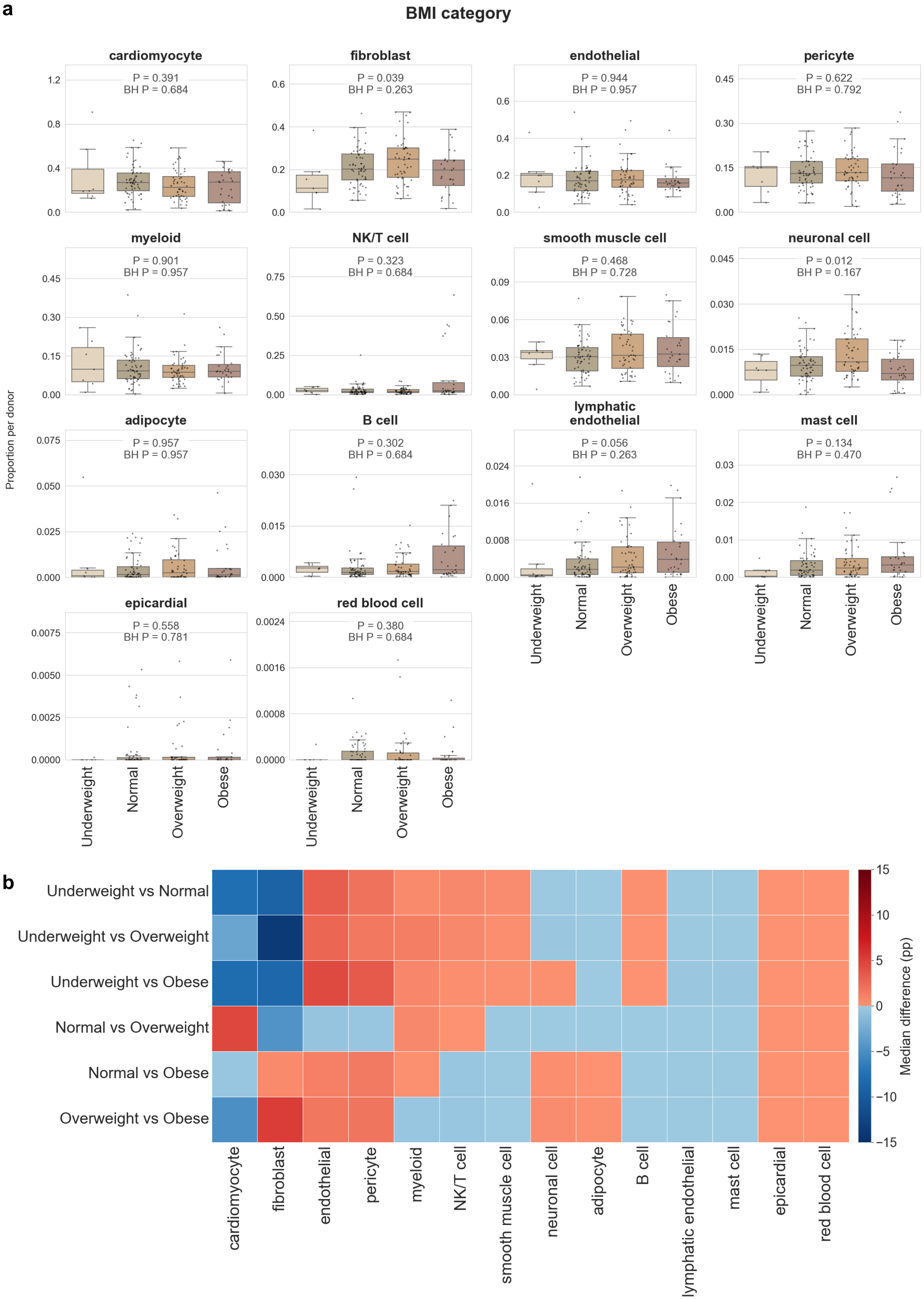


**Supplementary Fig. 5. Cell type composition across BMI categories.**

**a,** Box plots showing donor-level proportions of the 14 major cell types across BMI categories (underweight, normal, overweight, and obese). Each point represents one donor. Boxes extend from the first to the third quartile, center lines indicate medians, and whiskers extend to the most extreme observations within 1.5 times the IQR. Overlaid points represent all observations, including values beyond the whiskers. Differences were assessed using the Kruskal–Wallis test, followed by BH correction across cell types. $P$ and BH $P$ denote the unadjusted and BH-adjusted omnibus $P$ values, respectively. Only groups with at least five donors were included in statistical testing. For cell types with a significant omnibus result (BH-adjusted $P < 0.05$), post-hoc pairwise comparisons were performed using Dunn’s test with Holm correction. Asterisks above individual groups indicate significant differences relative to the normal-BMI reference group. **b,** Heatmap showing pairwise differences in median cell type proportions between BMI categories, expressed in percentage points. Red and blue indicate higher and lower median proportions in the first group relative to the second group, respectively. Asterisks indicate Holm-adjusted statistical significance: *$P < 0.05$, **$P < 0.01$, and ***$P < 0.001$; ns, not significant; NA, unavailable comparison.

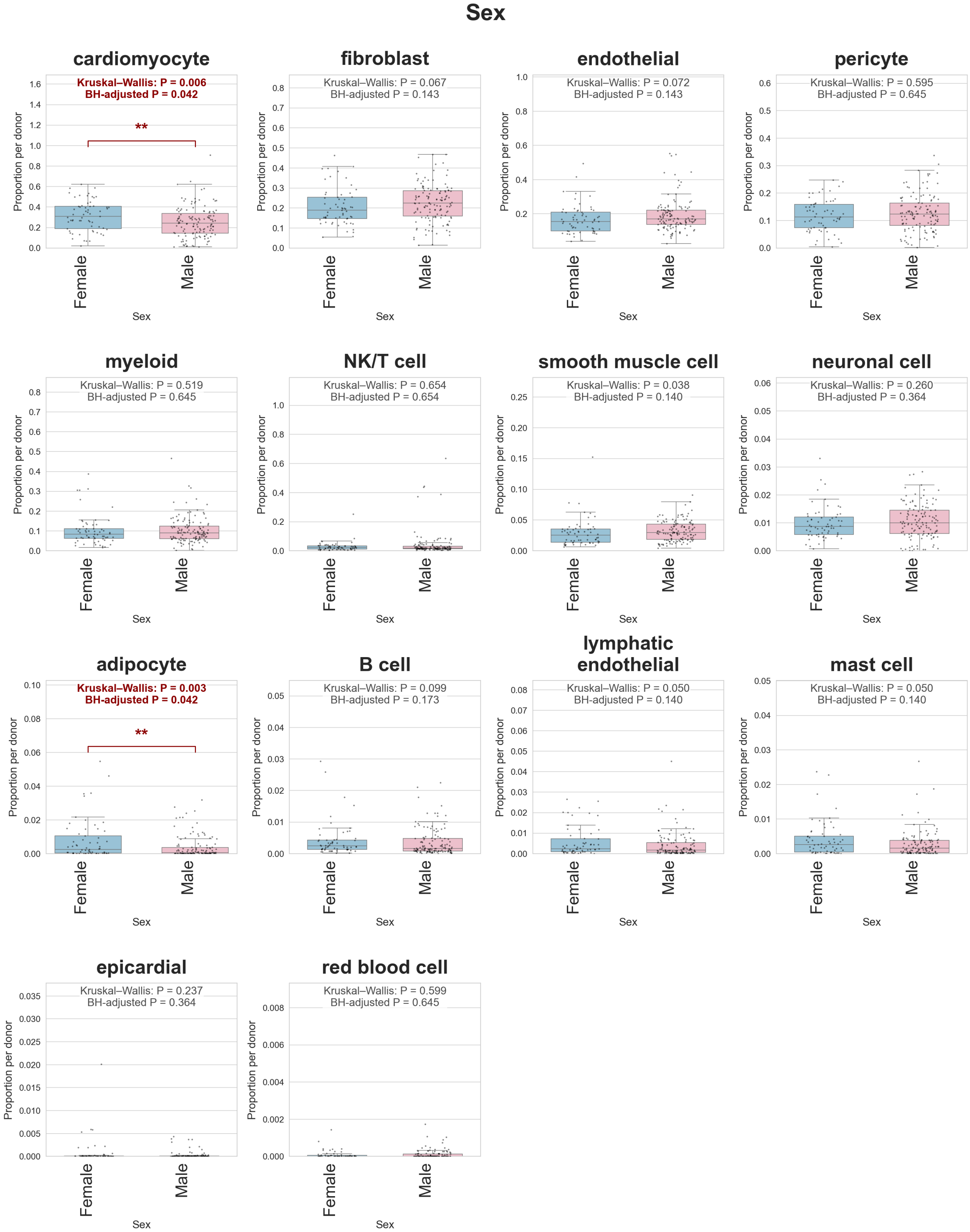


**Supplementary Fig. 6. Sex-associated differences in cell type composition.**

Box plots showing donor-level proportions of the 14 major cell types stratified by sex. Each point represents one donor. Boxes extend from the first to the third quartile, center lines indicate medians, and whiskers extend to the most extreme observations within 1.5 times the IQR. Overlaid points represent all observations, including values beyond the whiskers.

Differences between female and male donors were assessed using the Kruskal–Wallis test, followed by BH correction across cell types. $P$ and BH $P$ denote the unadjusted and BH-adjusted omnibus $P$ values, respectively. For cell types with a significant omnibus result (BH-adjusted $P < 0.05$), post-hoc comparisons were performed using Dunn’s test with Holm correction. Brackets indicate comparisons between female and male donors. Asterisks indicate Holm-adjusted statistical significance: *$P < 0.05$, **$P < 0.01$, and ***$P < 0.001$.

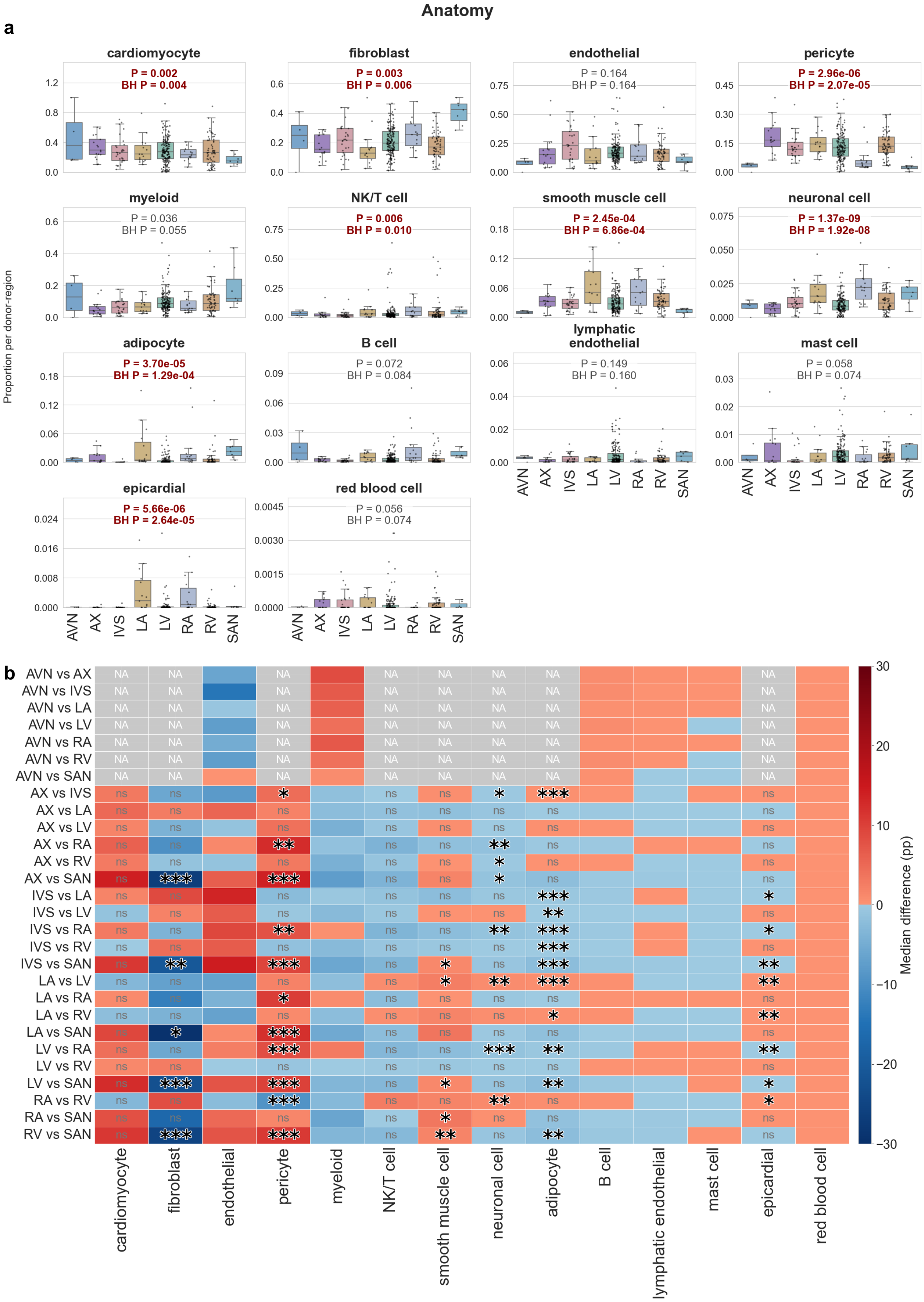


**Supplementary Fig. 7. Cell type composition across anatomical regions.**

**a,** Box plots showing proportions of the 14 major cell types across anatomical regions, calculated separately for each donor–region combination. Each point represents one donor–region combination. Boxes extend from the first to the third quartile, center lines indicate medians, and whiskers extend to the most extreme observations within 1.5 times the IQR. Overlaid points represent all observations, including values beyond the whiskers. Regional differences were assessed using the donor-blocked Skillings–Mack test to account for repeated and incompletely matched regional measurements, followed by BH correction across cell types. $P$ and BH $P$ denote the unadjusted and BH-adjusted omnibus $P$ values, respectively. Only regions represented by at least five donors were included in statistical testing. **b,** Heatmap showing pairwise differences in median cell type proportions between anatomical regions, expressed in percentage points. For cell types with a significant omnibus result (BH-adjusted $P < 0.05$), post-hoc comparisons were performed using a partially matched Wilcoxon signed-rank/rank-sum (SR–MW) test with Holm correction. Red and blue indicate higher and lower median proportions in the first region relative to the second region, respectively. Asterisks indicate Holm-adjusted statistical significance: *$P < 0.05$, **$P < 0.01$, and ***$P < 0.001$; ns, not significant; NA, unavailable comparison.

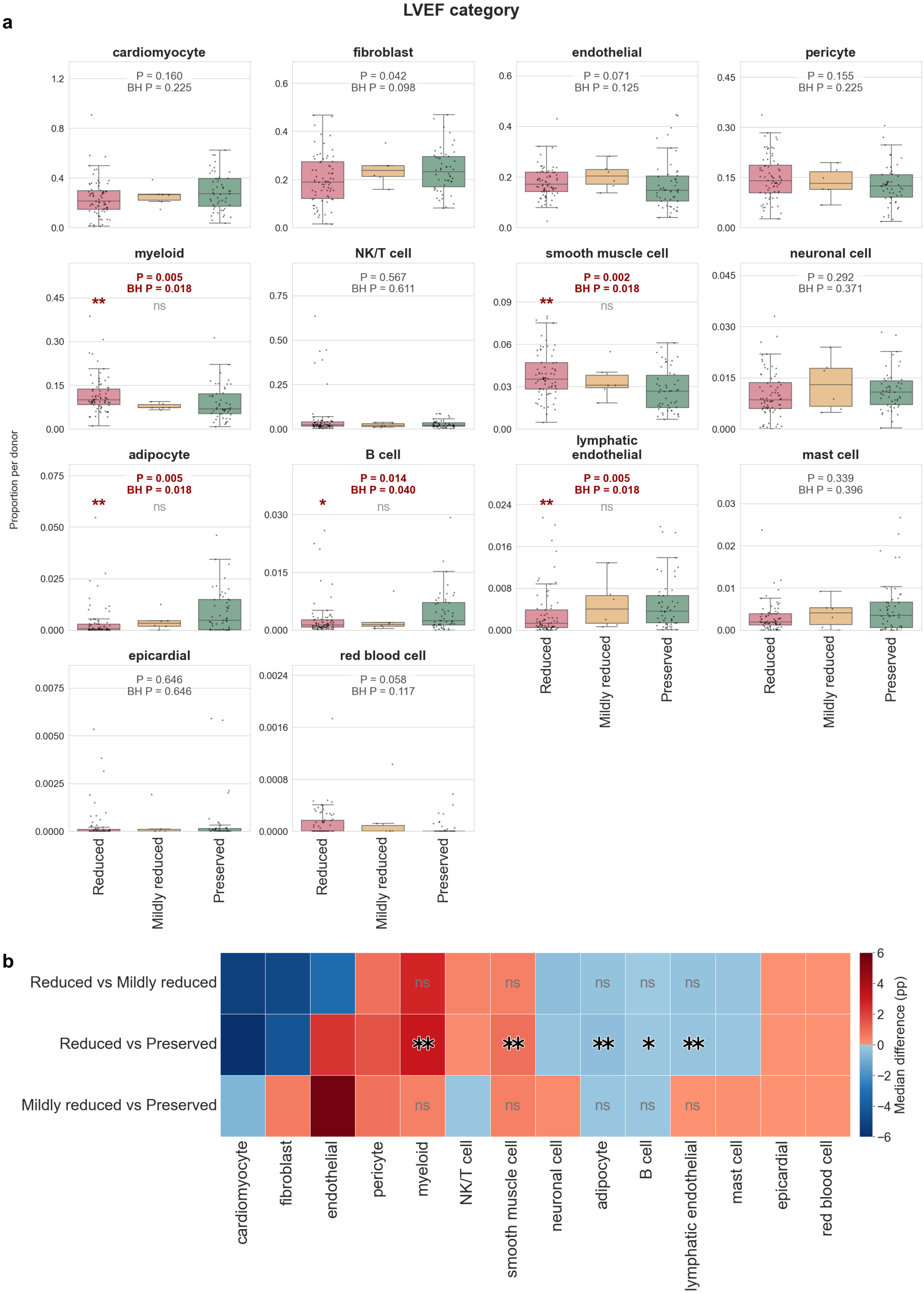


**Supplementary Fig. 8. Cell type composition across LVEF categories.**

**a,** Box plots showing donor-level proportions of the 14 major cell types across LVEF categories (reduced, mildly reduced, and preserved). Each point represents one donor. Boxes extend from the first to the third quartile, center lines indicate medians, and whiskers extend to the most extreme observations within 1.5 times the IQR. Overlaid points represent all observations, including values beyond the whiskers. Differences were assessed using the Kruskal–Wallis test, followed by BH correction across cell types. $P$ and BH $P$ denote the unadjusted and BH-adjusted omnibus $P$ values, respectively. Only groups with at least five donors were included in statistical testing. For cell types with a significant omnibus result (BH-adjusted $P < 0.05$), post-hoc pairwise comparisons were performed using Dunn’s test with Holm correction. Asterisks above individual groups indicate significant differences relative to the preserved-LVEF reference group. **b,** Heatmap showing pairwise differences in median cell type proportions between LVEF categories, expressed in percentage points. Red and blue indicate higher and lower median proportions in the first group relative to the second group, respectively. Asterisks indicate Holm-adjusted statistical significance: *$P < 0.05$, **$P < 0.01$, and ***$P < 0.001$; ns, not significant; NA, unavailable comparison.

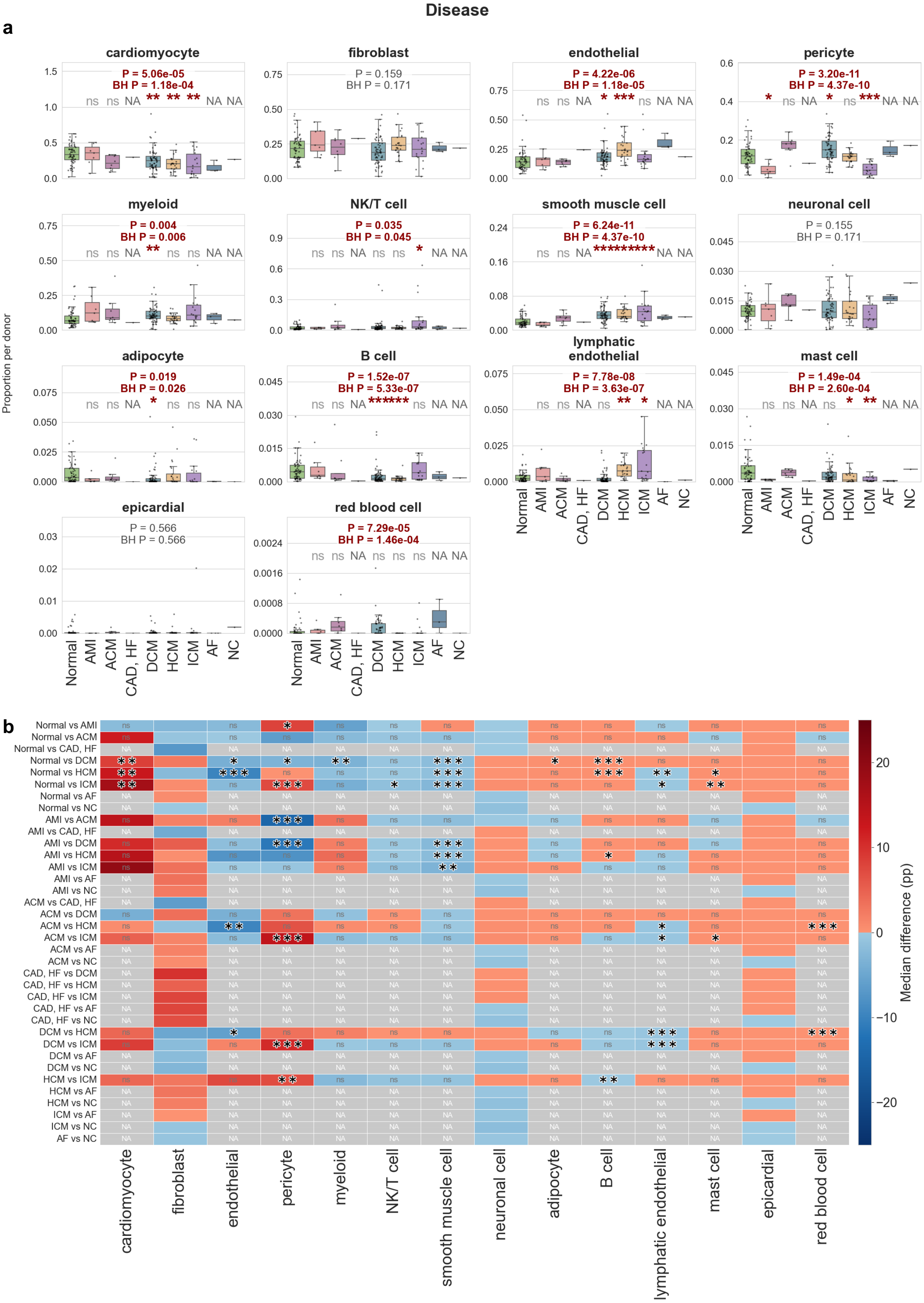


**Supplementary Fig. 9. Disease-associated differences in cell type composition.**

**a,** Box plots showing donor-level proportions of the 14 major cell types across disease categories and normal controls. Each point represents one donor. Boxes extend from the first to the third quartile, center lines indicate medians, and whiskers extend to the most extreme observations within 1.5 times the IQR. Overlaid points represent all observations, including values beyond the whiskers. Differences were assessed using the Kruskal–Wallis test, followed by BH correction across cell types. $P$ and BH $P$ denote the unadjusted and BH-adjusted omnibus $P$ values, respectively. Only groups with at least five donors were included in statistical testing, although groups with fewer donors are displayed for descriptive purposes. For cell types with a significant omnibus result (BH-adjusted $P < 0.05$), post-hoc pairwise comparisons were performed using Dunn’s test with Holm correction. Asterisks above individual disease groups indicate significant differences relative to normal controls. **b,** Heatmap showing pairwise differences in median cell type proportions between disease categories, expressed in percentage points. Red and blue indicate higher and lower median proportions in the first group relative to the second group, respectively. Asterisks indicate Holm-adjusted statistical significance: *$P < 0.05$, **$P < 0.01$, and ***$P < 0.001$; ns, not significant; NA, unavailable comparison.

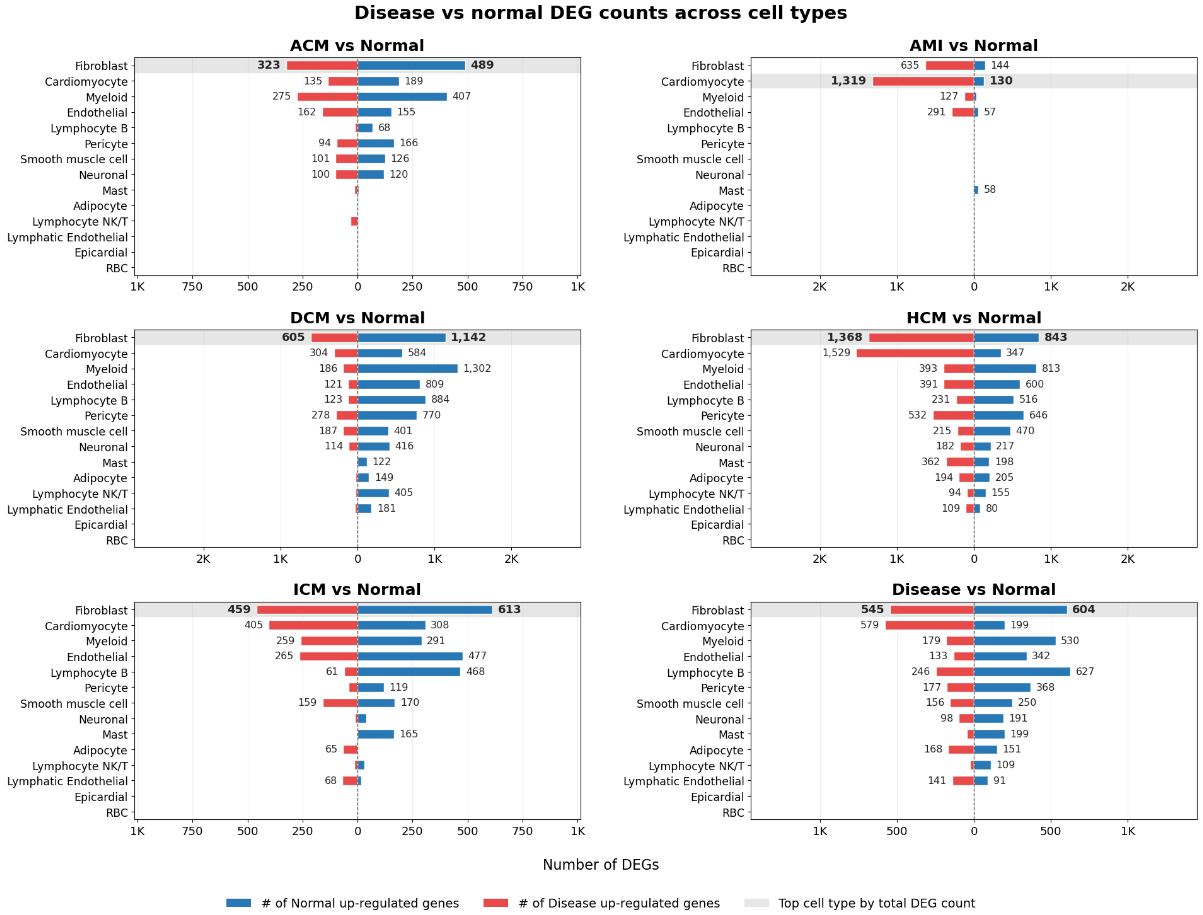


**Supplementary Fig. 10. Disease-versus-normal DEG counts across major cardiac cell types.**

Numbers of differentially expressed genes (DEGs) across major cell types for individual disease-versus-normal comparisons and the pooled disease-versus-normal comparison. Red and blue bars indicate disease-upregulated and normal-upregulated genes, respectively. Gray shading highlights the cell type with the largest total number of DEGs, calculated as the sum of disease-upregulated and normal-upregulated genes, in each comparison.

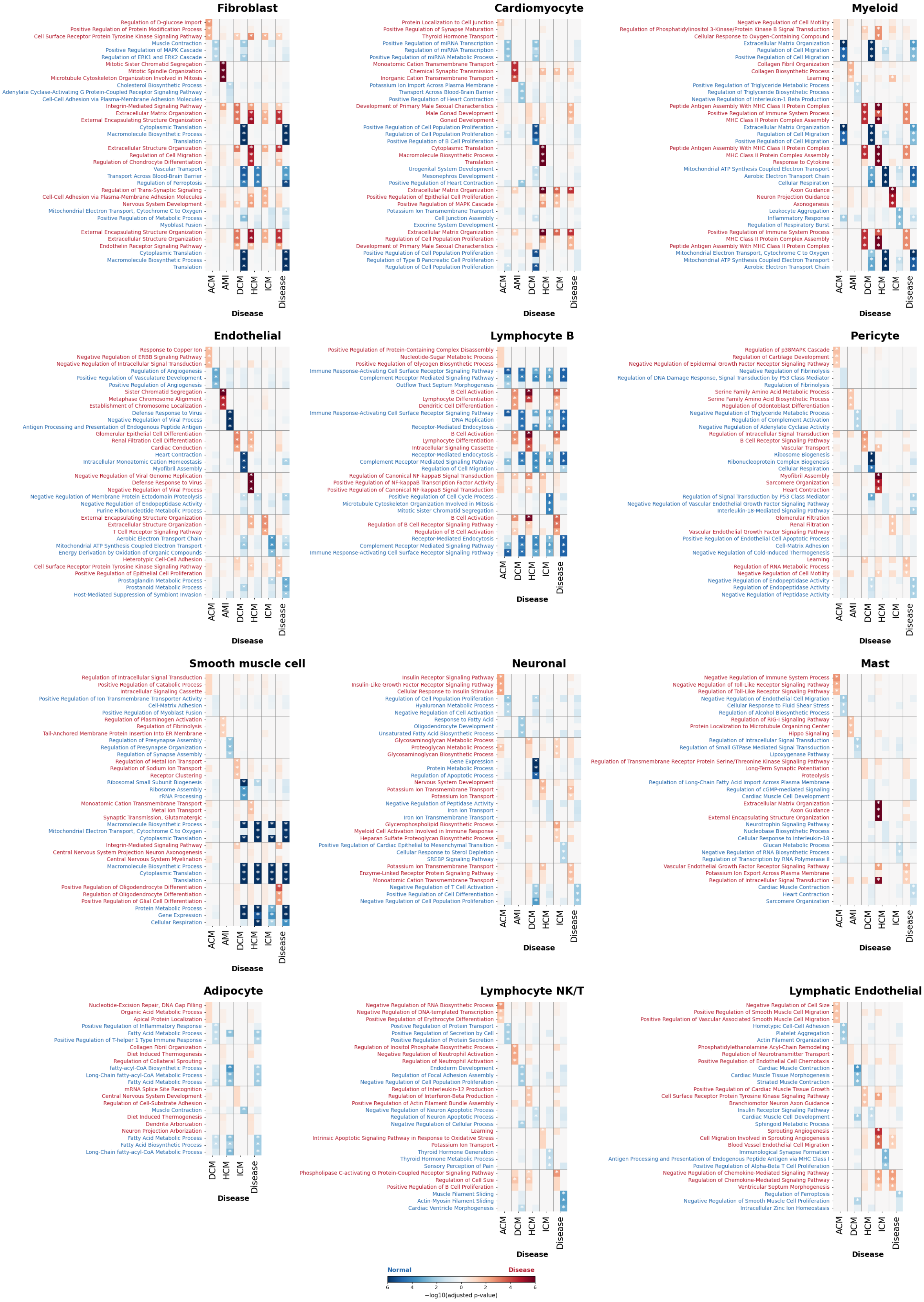


**Supplementary Fig. 11. Cell type-specific GO biological process enrichment of disease-associated DEGs.**

Heatmaps showing Gene Ontology biological process (GO:BP) enrichment of disease-upregulated and normal-upregulated DEGs across 12 cardiac cell types. Enrichment analysis was performed using Enrichr separately for each disease comparison, cell type, and DEG direction. Representative terms were selected based on ascending adjusted $P$ values, with up to three terms assigned to each cell type without duplication across cell types within each disease–direction combination. Rows represent selected GO terms, and columns represent disease comparisons. Colors indicate signed $-\log_{10}$-transformed Benjamini–Hochberg-adjusted $P$ values, with positive values (red) representing enrichment among disease-upregulated DEGs and negative values (blue) representing enrichment among normal-upregulated DEGs. The color scale is capped at an absolute value of 6. Missing enrichment results and entries corresponding to the opposite DEG direction are displayed as zero. White asterisks indicate statistically significant enrichment (adjusted $P \leq 0.05$).

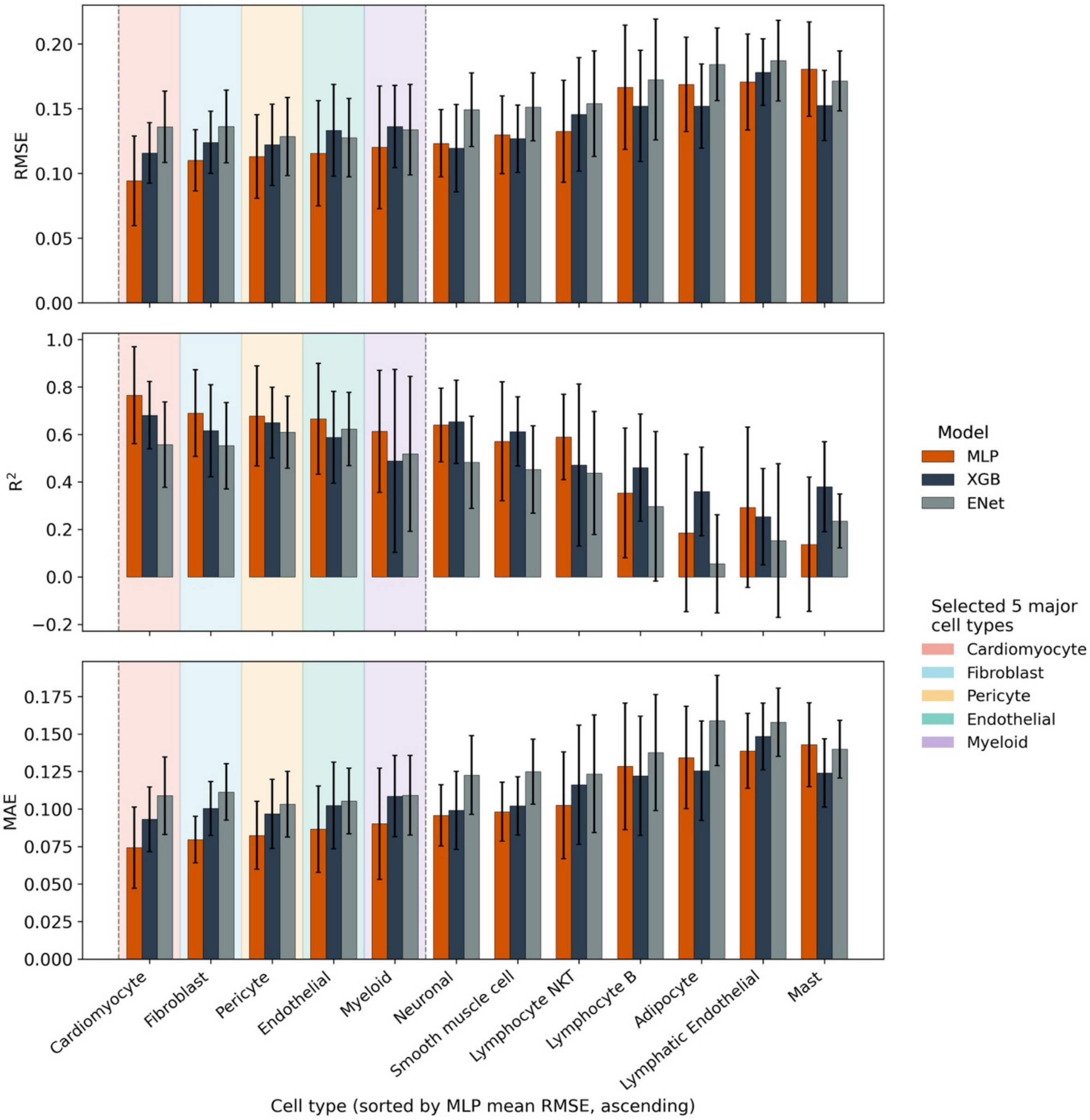


**Supplementary Fig. 12. Model performance across cross-validation folds and comparison with baseline regressors.**

Root mean square error (RMSE), coefficient of determination ($R^2$), and mean absolute error (MAE) of the multilayer perceptron (MLP), XGBoost, and ElasticNet regression models across all 12 annotated cardiac cell types, evaluated by 10-fold stratified group cross-validation on the 117-donor LVEF-annotated cohort. Bars indicate fold-mean values, and error bars indicate one standard deviation across the ten folds. Cell types are ordered by ascending mean MLP RMSE. Colored backgrounds highlight the five cell types (cardiomyocyte, fibroblast, pericyte, endothelial, and myeloid) prioritized based on predictive performance and their established roles in cardiac fibrosis and remodeling. The MLP outperformed both baseline models across all three metrics for every one of the five prioritized cell types.

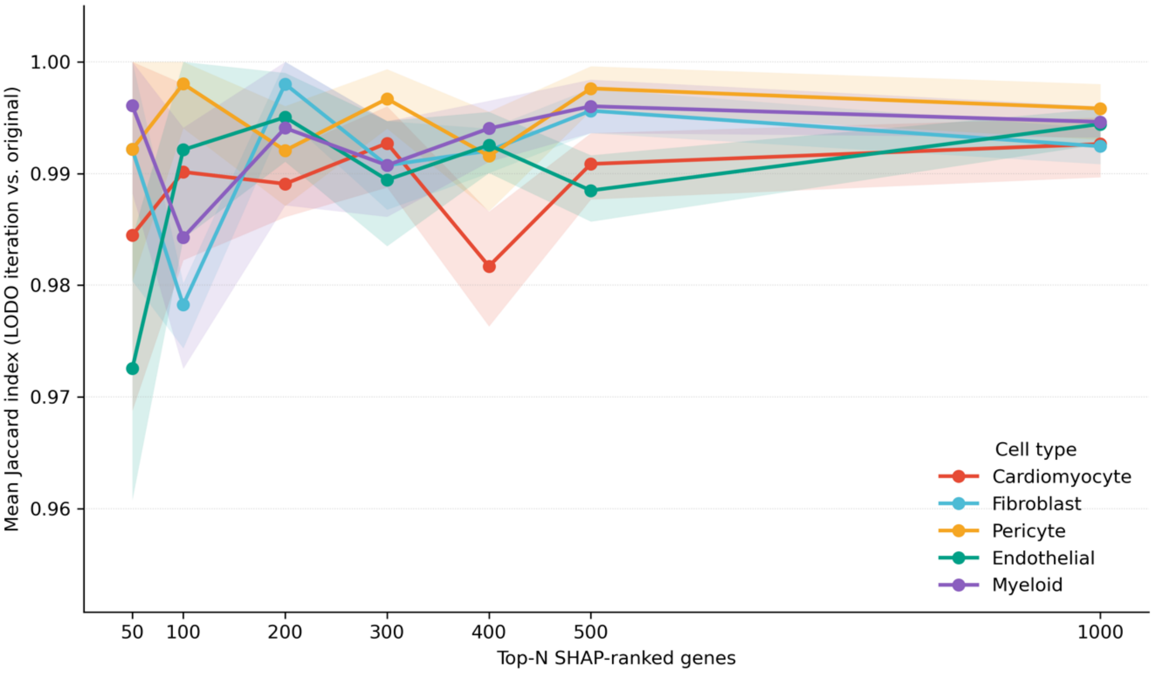


**Supplementary Fig. 13. SHAP attribution stability under donor perturbation.**
Leave-one-donor-out (LOO) Jaccard stability of SHAP top-$N$ gene lists across seven thresholds (top 50, 100, 200, 300, 400, 500, and 1,000) for each of the five prioritized cell types. Within each LOO iteration, one donor was held out, the MLP was retrained on the remaining 116 donors, and the resulting SHAP-based gene set was compared against the corresponding gene set obtained from the full-cohort ranking. Lines indicate the mean Jaccard index across ten iterations, and shaded bands indicate the 95% confidence interval. Because the mean Jaccard index exceeded 0.97 across the entire range of top-$N$ values for all five cell types, the $y$-axis is truncated to the observed data range rather than the full 0–1 scale.

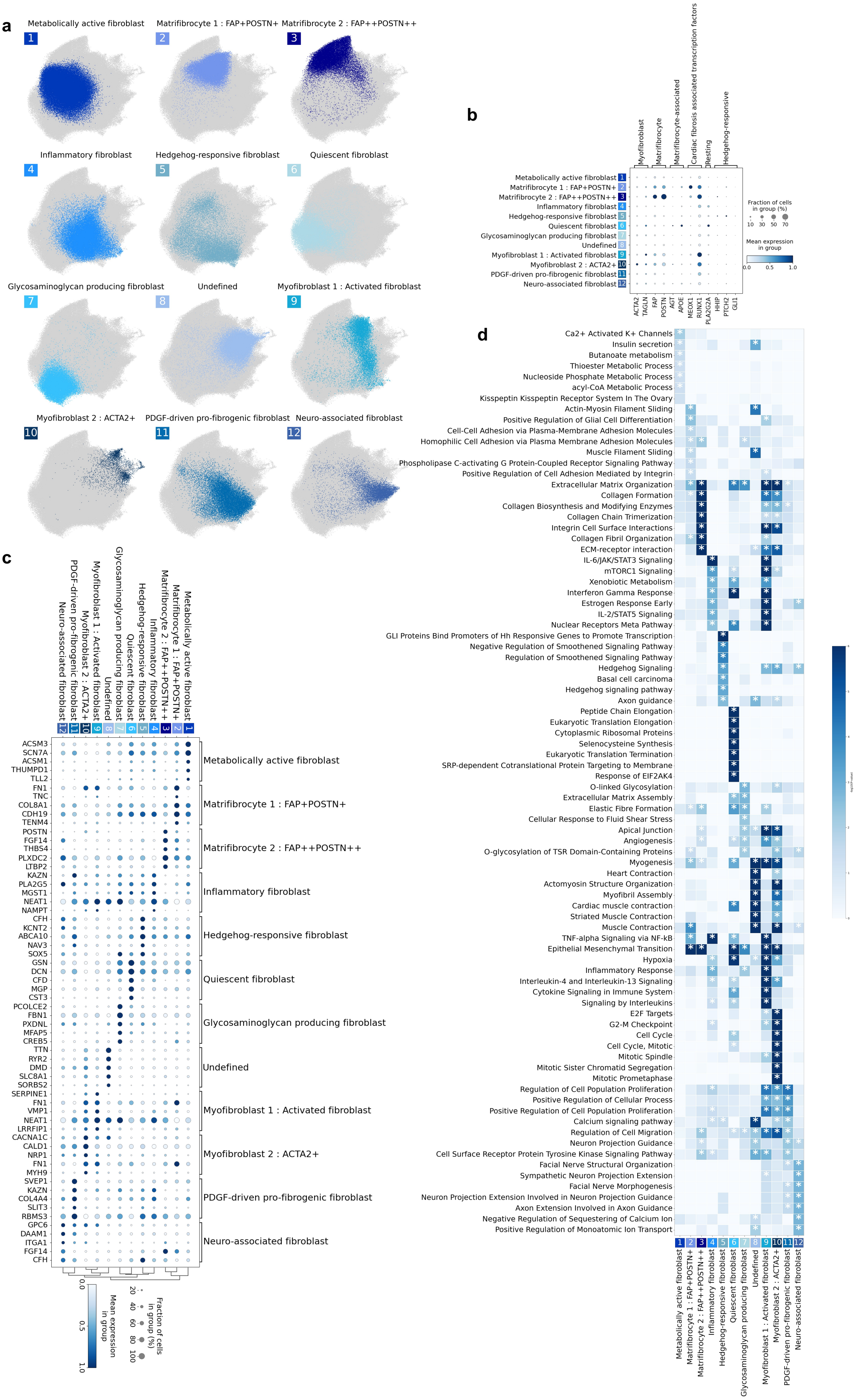

a
1 Metabolically active fibroblast
2 Matrifibrocyte 1 : FAP+POSTN+
3 Matrifibrocyte 2 : FAP++POSTN++
4 Inflammatory fibroblast
5 Hedgehog-responsive fibroblast
6 Quiescent fibroblast
7 Glycosaminoglycan producing fibroblast
8 Undefined
9 Myofibroblast 1 : Activated fibroblast
10 Myofibroblast 2 : ACTA2+
11 PDGF-driven pro-fibrogenic fibroblast
12 Neuro-associated fibroblast
b
Myofibroblast
Matrifibrocyte
Matrifibrocyte-associated
Cardiac fibrosis associated transcription factors
Resting
Hedgehog-responsive
Metabolically active fibroblast 1
Matrifibrocyte 1 : FAP+POSTN+ 2
Matrifibrocyte 2 : FAP++POSTN++ 3
Inflammatory fibroblast 4
Hedgehog-responsive fibroblast 5
Quiescent fibroblast 6
Glycosaminoglycan producing fibroblast 7
Undefined 8
Myofibroblast 1 : Activated fibroblast 9
Myofibroblast 2 : ACTA2+ 10
PDGF-driven pro-fibrogenic fibroblast 11
Neuro-associated fibroblast 12
ACTA2
TAGLN
FAP
POSTN
AGT
APOE
MEOX1
RUNX1
PLA2G2A
HHIP
PTCH2
GLI1
Fraction of cells in group (%)
10 30 50 70
Mean expression in group
0.0 0.5 1.0
c
Neuro-associated fibroblast 12
PDGF-driven pro-fibrogenic fibroblast 11
Myofibroblast 2 : ACTA2+ 10
Myofibroblast 1 : Activated fibroblast 9
Undefined 8
Glycosaminoglycan producing fibroblast 7
Quiescent fibroblast 6
Hedgehog-responsive fibroblast 5
Inflammatory fibroblast 4
Matrifibrocyte 2 : FAP++POSTN++ 3
Matrifibrocyte 1 : FAP+POSTN+ 2
Metabolically active fibroblast 1
Metabolically active fibroblast
ACSM3
SCN7A
ACSM1
THUMPD1
TLL2
Matrifibrocyte 1 : FAP+POSTN+
FN1
TNC
COL8A1
CDH19
TENM4
Matrifibrocyte 2 : FAP++POSTN++
POSTN
FGF14
THBS4
PLXDC2
LTBP2
Inflammatory fibroblast
KAZN
PLA2G5
MGST1
NEAT1
NAMPT
Hedgehog-responsive fibroblast
CFH
KCNT2
ABCA10
NAV3
SOX5
Quiescent fibroblast
GSN
DCN
CFD
MGP
CST3
Glycosaminoglycan producing fibroblast
PCOLCE2
FBN1
PXDNL
MFAP5
CREB5
Undefined
TTN
RYR2
DMD
SLC8A1
SORBS2
Myofibroblast 1 : Activated fibroblast
SERPINE1
FN1
VMP1
NEAT1
LRRFIP1
Myofibroblast 2 : ACTA2+
CACNA1C
CALD1
NRP1
FN1
MYH9
PDGF-driven pro-fibrogenic fibroblast
SVEP1
KAZN
COL4A4
SLIT3
RBMS3
Neuro-associated fibroblast
GPC6
DAAM1
ITGA1
FGF14
CFH
Fraction of cells in group (%)
20 40 60 80 100
Mean expression in group
0.0 0.5 1.0
d
Ca2+ Activated K+ Channels
Insulin secretion
Butanoate metabolism
Thioester Metabolic Process
Nucleoside Phosphate Metabolic Process
acyl-CoA Metabolic Process
Kisspeptin Kisspeptin Receptor System In The Ovary
Actin-Myosin Filament Sliding
Positive Regulation of Glial Cell Differentiation
Cell-Cell Adhesion via Plasma-Membrane Adhesion Molecules
Homophilic Cell Adhesion via Plasma Membrane Adhesion Molecules
Muscle Filament Sliding
Phospholipase C-activating G Protein-Coupled Receptor Signaling Pathway
Positive Regulation of Cell Adhesion Mediated by Integrin
Extracellular Matrix Organization
Collagen Formation
Collagen Biosynthesis and Modifying Enzymes
Collagen Chain Trimerization
Integrin Cell Surface Interactions
Collagen Fibril Organization
ECM-receptor interaction
IL-6/JAK/STAT3 Signaling
mTORC1 Signaling
Xenobiotic Metabolism
Interferon Gamma Response
Estrogen Response Early
IL-2/STAT5 Signaling
Nuclear Receptors Meta Pathway
GLI Proteins Bind Promoters of Hh Responsive Genes to Promote Transcription
Negative Regulation of Smoothened Signaling Pathway
Regulation of Smoothened Signaling Pathway
Hedgehog Signaling
Basal cell carcinoma
Hedgehog signaling pathway
Axon guidance
Peptide Chain Elongation
Eukaryotic Translation Elongation
Cytoplasmic Ribosomal Proteins
Selenocysteine Synthesis
Eukaryotic Translation Termination
SRP-dependent Cotranslational Protein Targeting to Membrane
Response of EIF2AK4
O-linked Glycosylation
Extracellular Matrix Assembly
Elastic Fibre Formation
Cellular Response to Fluid Shear Stress
Apical Junction
Angiogenesis
O-glycosylation of TSR Domain-Containing Proteins
Myogenesis
Heart Contraction
Actomyosin Structure Organization
Myofibril Assembly
Cardiac muscle contraction
Striated Muscle Contraction
Muscle Contraction
TNF-alpha Signaling via NF-kB
Epithelial Mesenchymal Transition
Hypoxia
Inflammatory Response
Interleukin-4 and Interleukin-13 Signaling
Cytokine Signaling in Immune System
Signaling by Interleukins
E2F Targets
G2-M Checkpoint
Cell Cycle
Cell Cycle, Mitotic
Mitotic Spindle
Mitotic Sister Chromatid Segregation
Mitotic Prometaphase
Regulation of Cell Population Proliferation
Positive Regulation of Cellular Process
Positive Regulation of Cell Population Proliferation
Calcium signaling pathway
Regulation of Cell Migration
Neuron Projection Guidance
Cell Surface Receptor Protein Tyrosine Kinase Signaling Pathway
Facial Nerve Structural Organization
Sympathetic Neuron Projection Extension
Facial Nerve Morphogenesis
Neuron Projection Extension Involved in Neuron Projection Guidance
Axon Extension Involved in Axon Guidance
Negative Regulation of Sequestering of Calcium Ion
Positive Regulation of Monoatomic Ion Transport
1 Metabolically active fibroblast
2 Matrifibrocyte 1 : FAP+POSTN+
3 Matrifibrocyte 2 : FAP++POSTN++
4 Inflammatory fibroblast
5 Hedgehog-responsive fibroblast
6 Quiescent fibroblast
7 Glycosaminoglycan producing fibroblast
8 Undefined
9 Myofibroblast 1 : Activated fibroblast
10 Myofibroblast 2 : ACTA2+
11 PDGF-driven pro-fibrogenic fibroblast
12 Neuro-associated fibroblast
-log10(P-value)
0 1 2 3 4 5 6

**Supplementary Fig. 14. Fibroblast subtype annotation and functional characterization.**
**a,** UMAP visualizations highlighting the individual distributions of the 12 annotated fibroblast subtypes. Each subtype is highlighted in color against the remaining fibroblasts shown in gray. **b,** Dot plot showing selected marker genes associated with fibroblast activation and subtype identity. **c,** Dot plot showing representative subtype-enriched marker genes supporting fibroblast subtype annotation. Dot size indicates the fraction of cells expressing each gene, and color intensity reflects mean expression in b–c. **d,** Functional enrichment heatmap showing representative biological processes and pathways identified using fibroblast subtype-enriched DEGs. Rows represent enriched terms, and columns represent fibroblast subtypes.

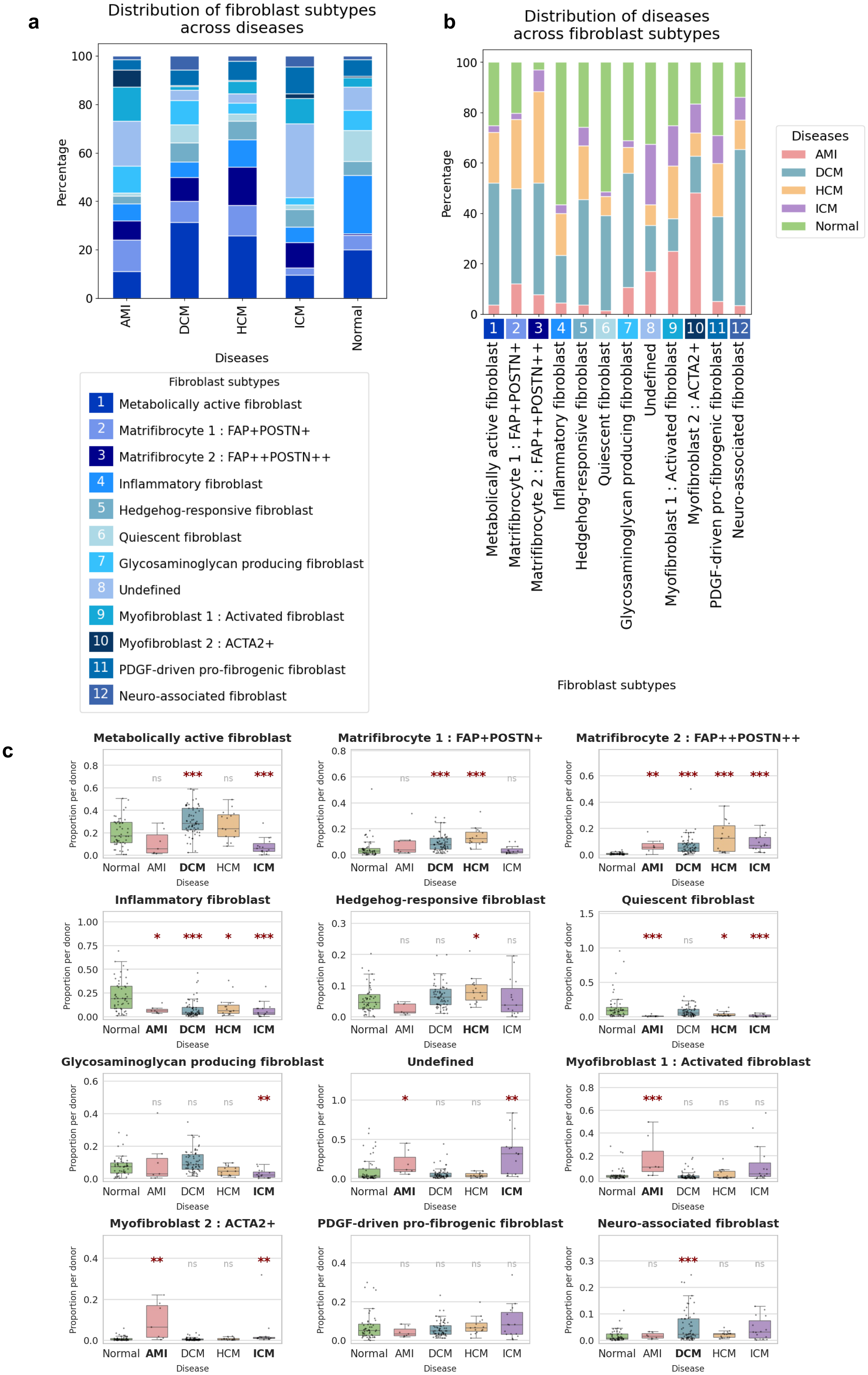

a
Distribution of fibroblast subtypes across diseases
Percentage
0
20
40
60
80
100
AMI
DCM
HCM
ICM
Normal
Diseases
Fibroblast subtypes
1 Metabolically active fibroblast
2 Matrifibrocyte 1 : FAP+POSTN+
3 Matrifibrocyte 2 : FAP++POSTN++
4 Inflammatory fibroblast
5 Hedgehog-responsive fibroblast
6 Quiescent fibroblast
7 Glycosaminoglycan producing fibroblast
8 Undefined
9 Myofibroblast 1 : Activated fibroblast
10 Myofibroblast 2 : ACTA2+
11 PDGF-driven pro-fibrogenic fibroblast
12 Neuro-associated fibroblast
b
Distribution of diseases across fibroblast subtypes
Percentage
0
20
40
60
80
100
1 Metabolically active fibroblast
2 Matrifibrocyte 1 : FAP+POSTN+
3 Matrifibrocyte 2 : FAP++POSTN++
4 Inflammatory fibroblast
5 Hedgehog-responsive fibroblast
6 Quiescent fibroblast
7 Glycosaminoglycan producing fibroblast
8 Undefined
9 Myofibroblast 1 : Activated fibroblast
10 Myofibroblast 2 : ACTA2+
11 PDGF-driven pro-fibrogenic fibroblast
12 Neuro-associated fibroblast
Fibroblast subtypes
Diseases
AMI
DCM
HCM
ICM
Normal
c
Metabolically active fibroblast
Proportion per donor
0.0 0.2 0.4 0.6 0.8
ns *** ns ***
Normal AMI DCM HCM ICM
Disease
Matrifibrocyte 1 : FAP+POSTN+
Proportion per donor
0.0 0.2 0.4 0.6 0.8
ns *** *** ns
Normal AMI DCM HCM ICM
Disease
Matrifibrocyte 2 : FAP++POSTN++
Proportion per donor
0.0 0.2 0.4 0.6
** *** *** ***
Normal AMI DCM HCM ICM
Disease
Inflammatory fibroblast
Proportion per donor
0.00 0.25 0.50 0.75 1.00
* *** * ***
Normal AMI DCM HCM ICM
Disease
Hedgehog-responsive fibroblast
Proportion per donor
0.0 0.1 0.2 0.3
ns ns * ns
Normal AMI DCM HCM ICM
Disease
Quiescent fibroblast
Proportion per donor
0.0 0.5 1.0 1.5
*** ns * ***
Normal AMI DCM HCM ICM
Disease
Glycosaminoglycan producing fibroblast
Proportion per donor
0.0 0.2 0.4 0.6
ns ns ns **
Normal AMI DCM HCM ICM
Disease
Undefined
Proportion per donor
0.0 0.5 1.0
* ns ns **
Normal AMI DCM HCM ICM
Disease
Myofibroblast 1 : Activated fibroblast
Proportion per donor
0.0 0.2 0.4 0.6 0.8
*** ns ns ns
Normal AMI DCM HCM ICM
Disease
Myofibroblast 2 : ACTA2+
Proportion per donor
0.0 0.2 0.4
** ns ns **
Normal AMI DCM HCM ICM
Disease
PDGF-driven pro-fibrogenic fibroblast
Proportion per donor
0.0 0.2 0.4
ns ns ns ns
Normal AMI DCM HCM ICM
Disease
Neuro-associated fibroblast
Proportion per donor
0.0 0.1 0.2 0.3
ns *** ns ns
Normal AMI DCM HCM ICM
Disease

**Supplementary Fig. 15. Disease-associated distribution of fibroblast subtypes.**

**a,** Relative fibroblast subtype composition across normal and disease groups. Stacked bars show the proportion of each fibroblast subtype within each group. **b,** Distribution of normal and disease groups within each fibroblast subtype. Stacked bars show the proportion of cells originating from each group. **c,** Box plots showing donor-level proportions of individual fibroblast subtypes across normal and disease groups. Statistical comparisons were performed against normal controls. Asterisks indicate statistically significant differences; ns, not significant.

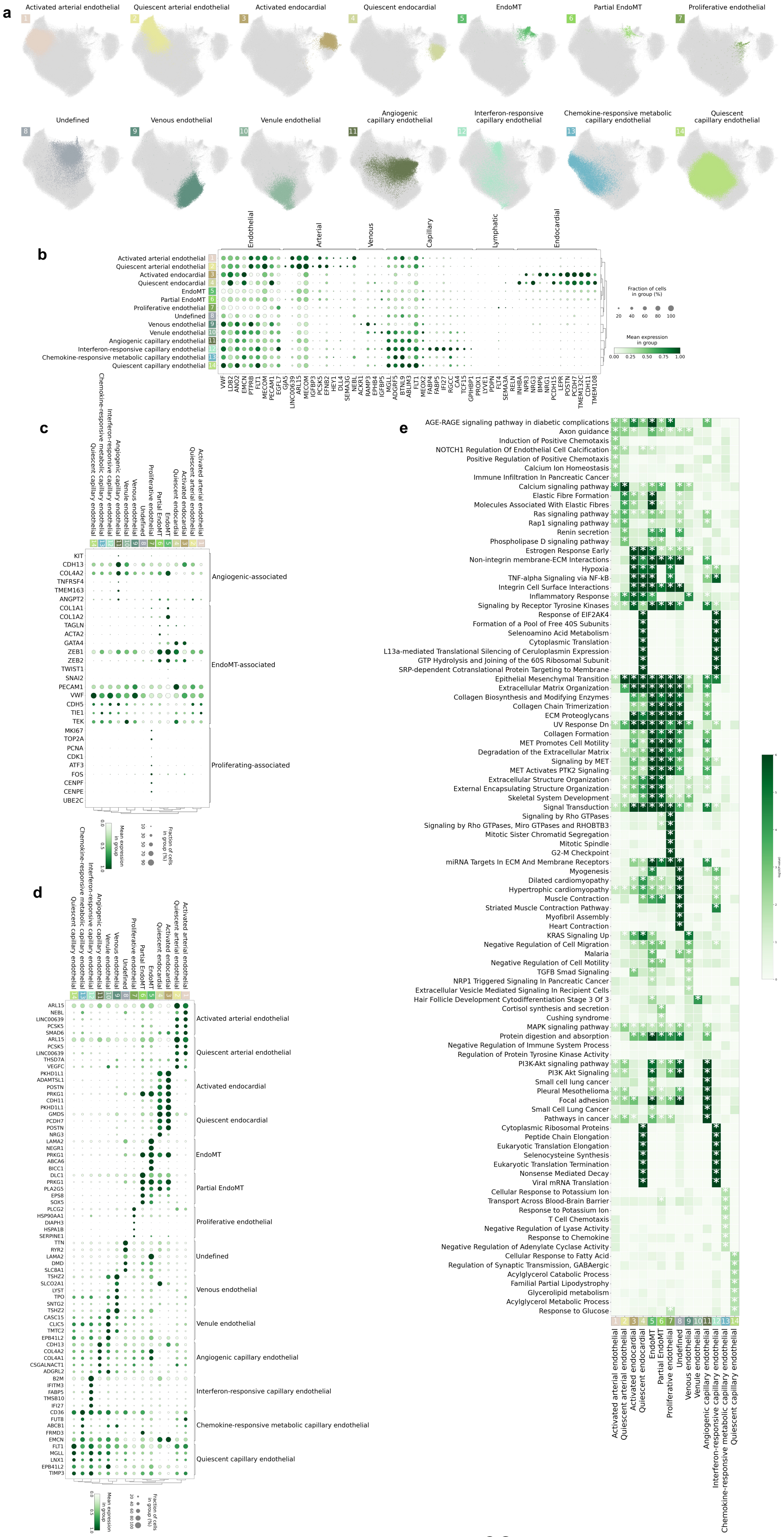

a
Activated arterial endothelial
1
Quiescent arterial endothelial
2
Activated endocardial
3
Quiescent endocardial
4
EndoMT
5
Partial EndoMT
6
Proliferative endothelial
7
Undefined
8
Venous endothelial
9
Venule endothelial
10
Angiogenic capillary endothelial
11
Interferon-responsive capillary endothelial
12
Chemokine-responsive metabolic capillary endothelial
13
Quiescent capillary endothelial
14
b
Endothelial
Arterial
Venous
Capillary
Lymphatic
Endocardial
Activated arterial endothelial 1
Quiescent arterial endothelial 2
Activated endocardial 3
Quiescent endocardial 4
EndoMT 5
Partial EndoMT 6
Proliferative endothelial 7
Undefined 8
Venous endothelial 9
Venule endothelial 10
Angiogenic capillary endothelial 11
Interferon-responsive capillary endothelial 12
Chemokine-responsive metabolic capillary endothelial 13
Quiescent capillary endothelial 14
VWF
LDB2
ANO2
EMCN
PTPRB
FLT1
MECOM
PECAM1
EGFL7
GJA5
LINC00639
ARL15
MECOM
IGFBP3
PCSK5
EFNB2
HEY1
DLL4
SEMA3G
NEBL
ACKR1
RAMP3
EPHB4
IGFBP5
MGLL
ADGRF5
BTNL9
ABLIM3
FLT1
MEOX2
FABP4
FABP5
IFI27
RGCC
CA4
TCF15
GPIHBP1
PROX1
LYVE1
PDPN
FLT4
SEMA3A
RELN
INHBA
NPR3
NRG3
BMP6
NRG1
PCDH15
LEPR
POSTN
PCDH7
TMEM132C
CDH11
TMEM108
Fraction of cells in group (%)
20 40 60 80 100
Mean expression in group
0.00 0.25 0.50 0.75 1.00
c
Quiescent capillary endothelial 14
Chemokine-responsive metabolic capillary endothelial 13
Interferon-responsive capillary endothelial 12
Angiogenic capillary endothelial 11
Venule endothelial 10
Venous endothelial 9
Undefined 8
Proliferative endothelial 7
Partial EndoMT 6
EndoMT 5
Quiescent endocardial 4
Activated endocardial 3
Quiescent arterial endothelial 2
Activated arterial endothelial 1
KIT
CDH13
COL4A2
TNFRSF4
TMEM163
ANGPT2
Angiogenic-associated
COL1A1
COL1A2
TAGLN
ACTA2
GATA4
ZEB1
ZEB2
TWIST1
SNAI2
PECAM1
VWF
CDH5
TIE1
TEK
EndoMT-associated
MKI67
TOP2A
PCNA
CDK1
ATF3
FOS
CENPF
CENPE
UBE2C
Proliferating-associated
Mean expression in group
0.0 0.5 1.0
Fraction of cells in group (%)
10 30 50 70 90
d
Quiescent capillary endothelial 14
Chemokine-responsive metabolic capillary endothelial 13
Interferon-responsive capillary endothelial 12
Angiogenic capillary endothelial 11
Venule endothelial 10
Venous endothelial 9
Undefined 8
Proliferative endothelial 7
Partial EndoMT 6
EndoMT 5
Quiescent endocardial 4
Activated endocardial 3
Quiescent arterial endothelial 2
Activated arterial endothelial 1
ARL15
NEBL
LINC00639
PCSK5
SMAD6
Activated arterial endothelial
ARL15
PCSK5
LINC00639
THSD7A
VEGFC
Quiescent arterial endothelial
PKHD1L1
ADAMTSL1
POSTN
PRKG1
CDH11
Activated endocardial
PKHD1L1
GMDS
PCDH7
POSTN
NRG3
Quiescent endocardial
LAMA2
NEGR1
PRKG1
ABCA6
BICC1
EndoMT
DLC1
PRKG1
PLA2G5
EPS8
SOX5
Partial EndoMT
PLCG2
HSP90AA1
DIAPH3
HSPA1B
SERPINE1
Proliferative endothelial
TTN
RYR2
LAMA2
DMD
SLC8A1
Undefined
TSHZ2
SLCO2A1
LYST
TPO
SNTG2
Venous endothelial
TSHZ2
CASC15
CLIC5
TMTC2
EPB41L2
Venule endothelial
CDH13
COL4A2
COL4A1
CSGALNACT1
ADGRL2
Angiogenic capillary endothelial
B2M
IFITM3
FABP5
TMSB10
IFI27
Interferon-responsive capillary endothelial
CD36
FUT8
ABCB1
FRMD3
EMCN
Chemokine-responsive metabolic capillary endothelial
FLT1
MGLL
LNX1
EPB41L2
TIMP3
Quiescent capillary endothelial
Mean expression in group
0.0 0.5 1.0
Fraction of cells in group (%)
20 40 60 80 100
e
AGE-RAGE signaling pathway in diabetic complications
Axon guidance
Induction of Positive Chemotaxis
NOTCH1 Regulation Of Endothelial Cell Calcification
Positive Regulation of Positive Chemotaxis
Calcium Ion Homeostasis
Immune Infiltration In Pancreatic Cancer
Calcium signaling pathway
Elastic Fibre Formation
Molecules Associated With Elastic Fibres
Ras signaling pathway
Rap1 signaling pathway
Renin secretion
Phospholipase D signaling pathway
Estrogen Response Early
Non-integrin membrane-ECM Interactions
Hypoxia
TNF-alpha Signaling via NF-kB
Integrin Cell Surface Interactions
Inflammatory Response
Signaling by Receptor Tyrosine Kinases
Response of EIF2AK4
Formation of a Pool of Free 40S Subunits
Selenoamino Acid Metabolism
Cytoplasmic Translation
L13a-mediated Translational Silencing of Ceruloplasmin Expression
GTP Hydrolysis and Joining of the 60S Ribosomal Subunit
SRP-dependent Cotranslational Protein Targeting to Membrane
Epithelial Mesenchymal Transition
Extracellular Matrix Organization
Collagen Biosynthesis and Modifying Enzymes
Collagen Chain Trimerization
ECM Proteoglycans
UV Response Dn
Collagen Formation
MET Promotes Cell Motility
Degradation of the Extracellular Matrix
Signaling by MET
MET Activates PTK2 Signaling
Extracellular Structure Organization
External Encapsulating Structure Organization
Skeletal System Development
Signal Transduction
Signaling by Rho GTPases
Signaling by Rho GTPases, Miro GTPases and RHOBTB3
Mitotic Sister Chromatid Segregation
Mitotic Spindle
G2-M Checkpoint
miRNA Targets In ECM And Membrane Receptors
Myogenesis
Dilated cardiomyopathy
Hypertrophic cardiomyopathy
Muscle Contraction
Striated Muscle Contraction Pathway
Myofibril Assembly
Heart Contraction
KRAS Signaling Up
Negative Regulation of Cell Migration
Malaria
Negative Regulation of Cell Motility
TGFB Smad Signaling
NRP1 Triggered Signaling In Pancreatic Cancer
Extracellular Vesicle Mediated Signaling In Recipient Cells
Hair Follicle Development Cytodifferentiation Stage 3 Of 3
Cortisol synthesis and secretion
Cushing syndrome
MAPK signaling pathway
Protein digestion and absorption
Negative Regulation of Immune System Process
Regulation of Protein Tyrosine Kinase Activity
PI3K-Akt signaling pathway
PI3K Akt Signaling
Small cell lung cancer
Pleural Mesothelioma
Focal adhesion
Small Cell Lung Cancer
Pathways in cancer
Cytoplasmic Ribosomal Proteins
Peptide Chain Elongation
Eukaryotic Translation Elongation
Selenocysteine Synthesis
Eukaryotic Translation Termination
Nonsense Mediated Decay
Viral mRNA Translation
Cellular Response to Potassium Ion
Transport Across Blood-Brain Barrier
Response to Potassium Ion
T Cell Chemotaxis
Negative Regulation of Lyase Activity
Response to Chemokine
Negative Regulation of Adenylate Cyclase Activity
Cellular Response to Fatty Acid
Regulation of Synaptic Transmission, GABAergic
Acylglycerol Catabolic Process
Familial Partial Lipodystrophy
Glycerolipid metabolism
Acylglycerol Metabolic Process
Response to Glucose
1 Activated arterial endothelial
2 Quiescent arterial endothelial
3 Activated endocardial
4 Quiescent endocardial
5 EndoMT
6 Partial EndoMT
7 Proliferative endothelial
8 Undefined
9 Venous endothelial
10 Venule endothelial
11 Angiogenic capillary endothelial
12 Interferon-responsive capillary endothelial
13 Chemokine-responsive metabolic capillary endothelial
14 Quiescent capillary endothelial
-log10(P-value)
0 1 2 3 4 5 6

**Supplementary Fig. 16. Endothelial subtype annotation and functional characterization.**
**a,** UMAP visualizations highlighting the individual distributions of the 14 annotated endothelial subtypes. Each subtype is highlighted in color against the remaining endothelial cells shown in gray. **b,** Dot plot showing representative marker genes associated with endothelial subtype identity. **c,** Dot plot showing selected genes associated with angiogenic, endothelial-to-mesenchymal transition (EndoMT), and proliferative states. **d,** Dot plot showing marker gene expression associated with activated and quiescent arterial endothelial states. Dot size indicates the fraction of cells expressing each gene, and color intensity reflects mean expression in b–d. **e,** Functional enrichment heatmap showing representative biological processes and pathways identified using endothelial subtype-enriched DEGs. Rows represent enriched terms, and columns represent endothelial subtypes.

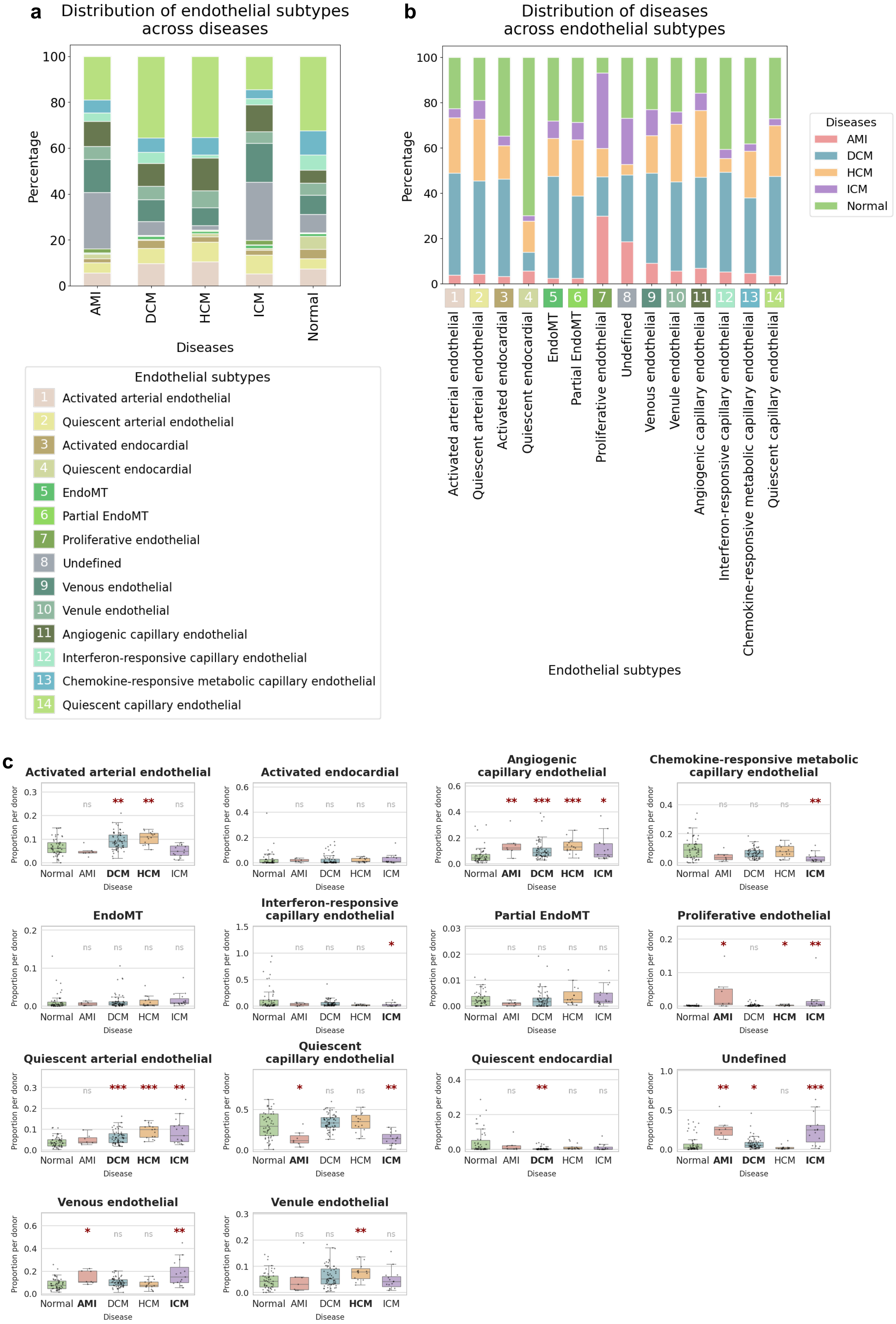

a
Distribution of endothelial subtypes across diseases
Percentage
0 20 40 60 80 100
AMI
DCM
HCM
ICM
Normal
Diseases
Endothelial subtypes
1 Activated arterial endothelial
2 Quiescent arterial endothelial
3 Activated endocardial
4 Quiescent endocardial
5 EndoMT
6 Partial EndoMT
7 Proliferative endothelial
8 Undefined
9 Venous endothelial
10 Venule endothelial
11 Angiogenic capillary endothelial
12 Interferon-responsive capillary endothelial
13 Chemokine-responsive metabolic capillary endothelial
14 Quiescent capillary endothelial
b
Distribution of diseases across endothelial subtypes
Percentage
0 20 40 60 80 100
1 Activated arterial endothelial
2 Quiescent arterial endothelial
3 Activated endocardial
4 Quiescent endocardial
5 EndoMT
6 Partial EndoMT
7 Proliferative endothelial
8 Undefined
9 Venous endothelial
10 Venule endothelial
11 Angiogenic capillary endothelial
12 Interferon-responsive capillary endothelial
13 Chemokine-responsive metabolic capillary endothelial
14 Quiescent capillary endothelial
Endothelial subtypes
Diseases
AMI
DCM
HCM
ICM
Normal
c
Activated arterial endothelial
Proportion per donor
0.0 0.1 0.2 0.3
ns ** ** ns
Normal AMI DCM HCM ICM
Disease
Activated endocardial
Proportion per donor
0.0 0.2 0.4 0.6
ns ns ns ns
Normal AMI DCM HCM ICM
Disease
Angiogenic capillary endothelial
Proportion per donor
0.0 0.2 0.4 0.6
** *** *** *
Normal AMI DCM HCM ICM
Disease
Chemokine-responsive metabolic capillary endothelial
Proportion per donor
0.0 0.2 0.4
ns ns ns **
Normal AMI DCM HCM ICM
Disease
EndoMT
Proportion per donor
0.0 0.1 0.2
ns ns ns ns
Normal AMI DCM HCM ICM
Disease
Interferon-responsive capillary endothelial
Proportion per donor
0.0 0.5 1.0 1.5
ns ns ns *
Normal AMI DCM HCM ICM
Disease
Partial EndoMT
Proportion per donor
0.00 0.01 0.02 0.03
ns ns ns ns
Normal AMI DCM HCM ICM
Disease
Proliferative endothelial
Proportion per donor
0.0 0.1 0.2
* ns * **
Normal AMI DCM HCM ICM
Disease
Quiescent arterial endothelial
Proportion per donor
0.0 0.1 0.2 0.3
ns *** *** **
Normal AMI DCM HCM ICM
Disease
Quiescent capillary endothelial
Proportion per donor
0.0 0.5
* ns ns **
Normal AMI DCM HCM ICM
Disease
Quiescent endocardial
Proportion per donor
0.0 0.2 0.4
ns ** ns ns
Normal AMI DCM HCM ICM
Disease
Undefined
Proportion per donor
0.0 0.5 1.0
** * ns ***
Normal AMI DCM HCM ICM
Disease
Venous endothelial
Proportion per donor
0.0 0.2 0.4 0.6
* ns ns **
Normal AMI DCM HCM ICM
Disease
Venule endothelial
Proportion per donor
0.0 0.1 0.2 0.3
ns ns ** ns
Normal AMI DCM HCM ICM
Disease

**Supplementary Fig. 17. Disease-associated distribution of endothelial subtypes.**

**a,** Relative endothelial subtype composition across normal and disease groups. Stacked bars show the proportion of each endothelial subtype within each group. **b,** Distribution of normal and disease groups within each endothelial subtype. Stacked bars show the proportion of cells originating from each group. **c,** Box plots showing donor-level proportions of individual endothelial subtypes across normal and disease groups. Statistical comparisons were performed against normal controls. Asterisks indicate statistically significant differences; ns, not significant.

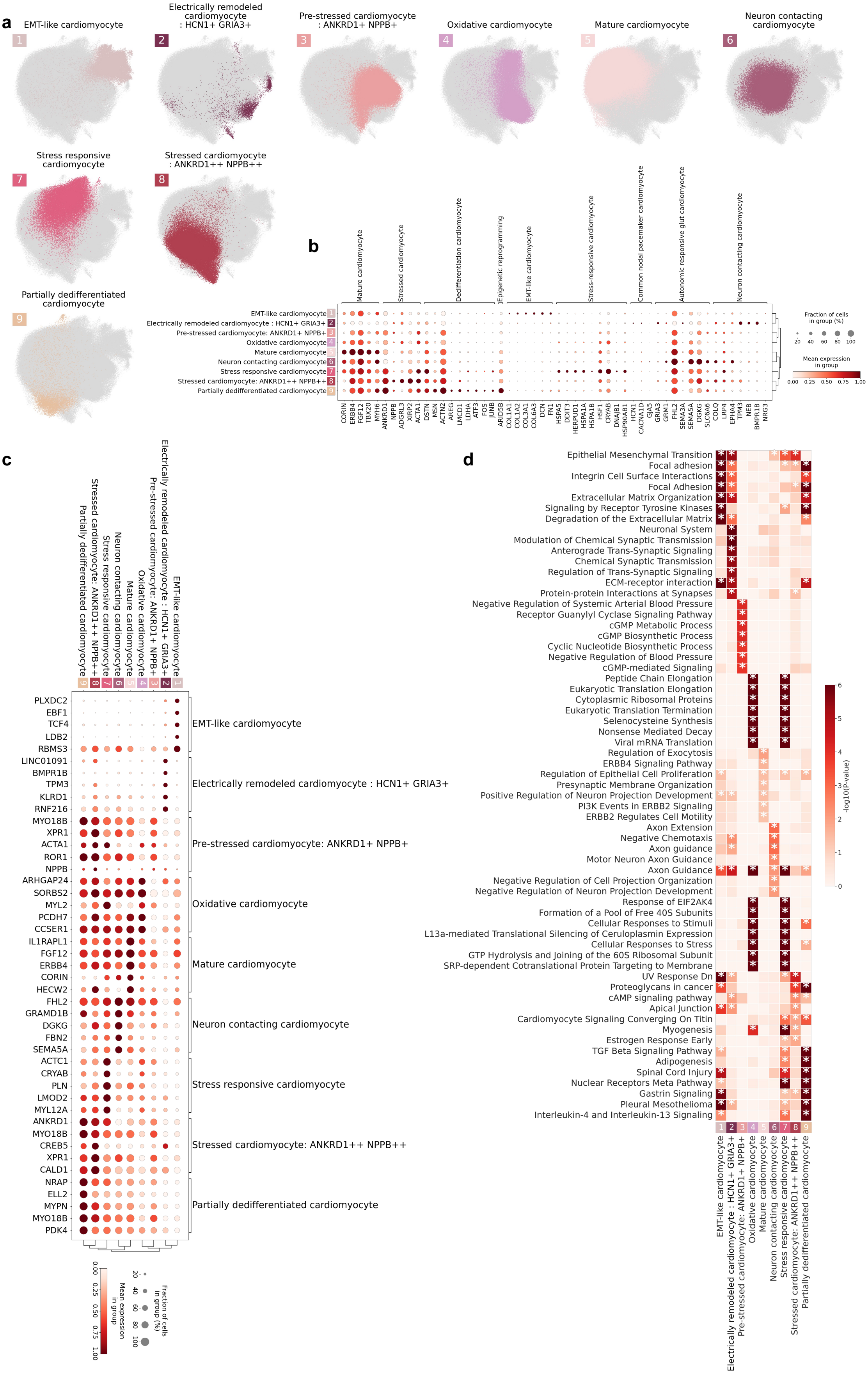

a
EMT-like cardiomyocyte
1
Electrically remodeled cardiomyocyte : HCN1+ GRIA3+
2
Pre-stressed cardiomyocyte : ANKRD1+ NPPB+
3
Oxidative cardiomyocyte
4
Mature cardiomyocyte
5
Neuron contacting cardiomyocyte
6
Stress responsive cardiomyocyte
7
Stressed cardiomyocyte : ANKRD1++ NPPB++
8
Partially dedifferentiated cardiomyocyte
9
b
Mature cardiomyocyte
Stressed cardiomyocyte
Dedifferentiation cardiomyocyte
Epigenetic reprogramming
EMT-like cardiomyocyte
Stress-responsive cardiomyocyte
Common nodal pacemaker cardiomyocyte
Autonomic responsive glut cardiomyocyte
Neuron contacting cardiomyocyte
EMT-like cardiomyocyte 1
Electrically remodeled cardiomyocyte : HCN1+ GRIA3+ 2
Pre-stressed cardiomyocyte: ANKRD1+ NPPB+ 3
Oxidative cardiomyocyte 4
Mature cardiomyocyte 5
Neuron contacting cardiomyocyte 6
Stress responsive cardiomyocyte 7
Stressed cardiomyocyte: ANKRD1++ NPPB++ 8
Partially dedifferentiated cardiomyocyte 9
CORIN
ERBB4
FGF12
TBX20
MYH6
ANKRD1
NPPB
ADGRL3
XIRP2
ACTA1
DSTN
MSN
ACTN2
AREG
LMCD1
LDHA
ATF3
FOS
JUNB
ARID5B
COL1A1
COL1A2
COL3A1
COL6A3
DCN
FN1
HSPA5
DDIT3
HERPUD1
HSPA1A
HSPA1B
HSF1
CRYAB
DNAJB1
HSP90AB1
HCN1
CACNA1D
GJA5
GRIA3
GRM1
FHL2
SEMA3A
SEMA5A
DGKG
SLC6A6
COLQ
LRP4
EPHA4
TPM3
NEB
BMPR1B
NRG3
Fraction of cells in group (%)
20 40 60 80 100
Mean expression in group
0.00 0.25 0.50 0.75 1.00
c
Partially dedifferentiated cardiomyocyte 9
Stressed cardiomyocyte: ANKRD1++ NPPB++ 8
Stress responsive cardiomyocyte 7
Neuron contacting cardiomyocyte 6
Mature cardiomyocyte 5
Oxidative cardiomyocyte 4
Pre-stressed cardiomyocyte: ANKRD1+ NPPB+ 3
Electrically remodeled cardiomyocyte : HCN1+ GRIA3+ 2
EMT-like cardiomyocyte 1
PLXDC2
EBF1
TCF4
LDB2
RBMS3
EMT-like cardiomyocyte
LINC01091
BMPR1B
TPM3
KLRD1
RNF216
Electrically remodeled cardiomyocyte : HCN1+ GRIA3+
MYO18B
XPR1
ACTA1
ROR1
NPPB
Pre-stressed cardiomyocyte: ANKRD1+ NPPB+
ARHGAP24
SORBS2
MYL2
PCDH7
CCSER1
Oxidative cardiomyocyte
IL1RAPL1
FGF12
ERBB4
CORIN
HECW2
Mature cardiomyocyte
FHL2
GRAMD1B
DGKG
FBN2
SEMA5A
Neuron contacting cardiomyocyte
ACTC1
CRYAB
PLN
LMOD2
MYL12A
Stress responsive cardiomyocyte
ANKRD1
MYO18B
CREB5
XPR1
CALD1
Stressed cardiomyocyte: ANKRD1++ NPPB++
NRAP
ELL2
MYPN
MYO18B
PDK4
Partially dedifferentiated cardiomyocyte
Fraction of cells in group (%)
20 40 60 80 100
Mean expression in group
0.00 0.25 0.50 0.75 1.00
d
Epithelial Mesenchymal Transition
Focal adhesion
Integrin Cell Surface Interactions
Focal Adhesion
Extracellular Matrix Organization
Signaling by Receptor Tyrosine Kinases
Degradation of the Extracellular Matrix
Neuronal System
Modulation of Chemical Synaptic Transmission
Anterograde Trans-Synaptic Signaling
Chemical Synaptic Transmission
Regulation of Trans-Synaptic Signaling
ECM-receptor interaction
Protein-protein Interactions at Synapses
Negative Regulation of Systemic Arterial Blood Pressure
Receptor Guanylyl Cyclase Signaling Pathway
cGMP Metabolic Process
cGMP Biosynthetic Process
Cyclic Nucleotide Biosynthetic Process
Negative Regulation of Blood Pressure
cGMP-mediated Signaling
Peptide Chain Elongation
Eukaryotic Translation Elongation
Cytoplasmic Ribosomal Proteins
Eukaryotic Translation Termination
Selenocysteine Synthesis
Nonsense Mediated Decay
Viral mRNA Translation
Regulation of Exocytosis
ERBB4 Signaling Pathway
Regulation of Epithelial Cell Proliferation
Presynaptic Membrane Organization
Positive Regulation of Neuron Projection Development
PI3K Events in ERBB2 Signaling
ERBB2 Regulates Cell Motility
Axon Extension
Negative Chemotaxis
Axon guidance
Motor Neuron Axon Guidance
Axon Guidance
Negative Regulation of Cell Projection Organization
Negative Regulation of Neuron Projection Development
Response of EIF2AK4
Formation of a Pool of Free 40S Subunits
Cellular Responses to Stimuli
L13a-mediated Translational Silencing of Ceruloplasmin Expression
Cellular Responses to Stress
GTP Hydrolysis and Joining of the 60S Ribosomal Subunit
SRP-dependent Cotranslational Protein Targeting to Membrane
UV Response Dn
Proteoglycans in cancer
cAMP signaling pathway
Apical Junction
Cardiomyocyte Signaling Converging On Titin
Myogenesis
Estrogen Response Early
TGF Beta Signaling Pathway
Adipogenesis
Spinal Cord Injury
Nuclear Receptors Meta Pathway
Gastrin Signaling
Pleural Mesothelioma
Interleukin-4 and Interleukin-13 Signaling
1 EMT-like cardiomyocyte
2 Electrically remodeled cardiomyocyte : HCN1+ GRIA3+
3 Pre-stressed cardiomyocyte: ANKRD1+ NPPB+
4 Oxidative cardiomyocyte
5 Mature cardiomyocyte
6 Neuron contacting cardiomyocyte
7 Stress responsive cardiomyocyte
8 Stressed cardiomyocyte: ANKRD1++ NPPB++
9 Partially dedifferentiated cardiomyocyte
-log10(P-value)
0 1 2 3 4 5 6

**Supplementary Fig. 18. Cardiomyocyte subtype annotation and functional characterization.**

**a,** UMAP visualizations highlighting the individual distributions of the nine annotated cardiomyocyte subtypes. Each subtype is highlighted in color against the remaining cardiomyocytes shown in gray. **b,** Dot plot showing representative marker genes associated with cardiomyocyte subtype identity and functional states. **c,** Dot plot showing representative subtype-enriched marker genes supporting cardiomyocyte subtype annotation. Dot size indicates the fraction of cells expressing each gene, and color intensity reflects mean expression in b–c. **d,** Functional enrichment heatmap showing representative biological processes and pathways identified using cardiomyocyte subtype-enriched DEGs. Rows represent enriched terms, and columns represent cardiomyocyte subtypes.

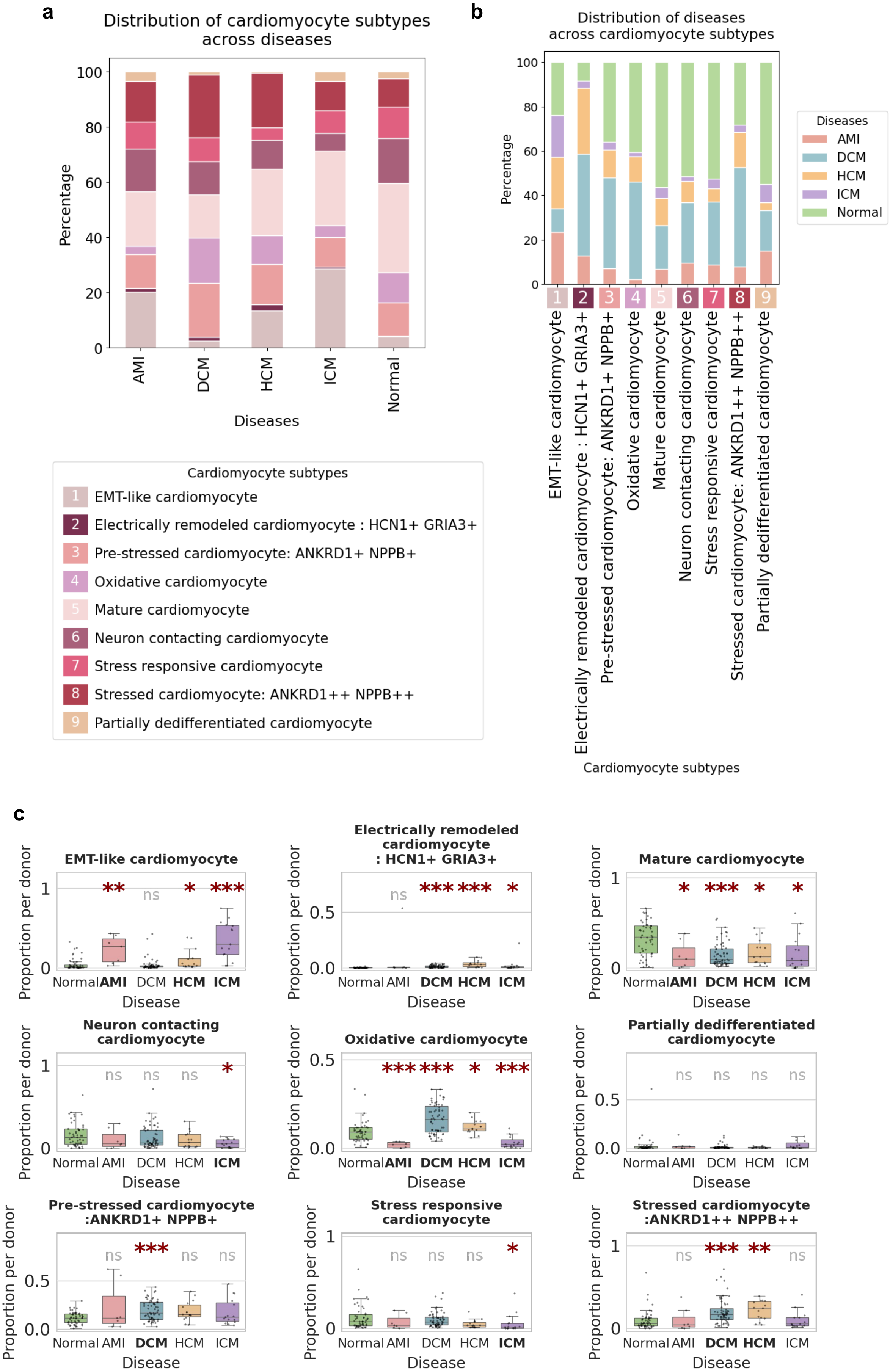

a
Distribution of cardiomyocyte subtypes across diseases
Percentage
0
20
40
60
80
100
AMI
DCM
HCM
ICM
Normal
Diseases
Cardiomyocyte subtypes
1 EMT-like cardiomyocyte
2 Electrically remodeled cardiomyocyte : HCN1+ GRIA3+
3 Pre-stressed cardiomyocyte: ANKRD1+ NPPB+
4 Oxidative cardiomyocyte
5 Mature cardiomyocyte
6 Neuron contacting cardiomyocyte
7 Stress responsive cardiomyocyte
8 Stressed cardiomyocyte: ANKRD1++ NPPB++
9 Partially dedifferentiated cardiomyocyte
b
Distribution of diseases across cardiomyocyte subtypes
Percentage
0
20
40
60
80
100
1 EMT-like cardiomyocyte
2 Electrically remodeled cardiomyocyte : HCN1+ GRIA3+
3 Pre-stressed cardiomyocyte: ANKRD1+ NPPB+
4 Oxidative cardiomyocyte
5 Mature cardiomyocyte
6 Neuron contacting cardiomyocyte
7 Stress responsive cardiomyocyte
8 Stressed cardiomyocyte: ANKRD1++ NPPB++
9 Partially dedifferentiated cardiomyocyte
Cardiomyocyte subtypes
Diseases
AMI
DCM
HCM
ICM
Normal
c
EMT-like cardiomyocyte
Proportion per donor
0 1
** ns * ***
Normal AMI DCM HCM ICM
Disease
Electrically remodeled cardiomyocyte : HCN1+ GRIA3+
Proportion per donor
0.0 0.5
ns *** *** *
Normal AMI DCM HCM ICM
Disease
Mature cardiomyocyte
Proportion per donor
0 1
* *** * *
Normal AMI DCM HCM ICM
Disease
Neuron contacting cardiomyocyte
Proportion per donor
0 1
ns ns ns *
Normal AMI DCM HCM ICM
Disease
Oxidative cardiomyocyte
Proportion per donor
0.0 0.5
*** *** * ***
Normal AMI DCM HCM ICM
Disease
Partially dedifferentiated cardiomyocyte
Proportion per donor
0.0 0.5
ns ns ns ns
Normal AMI DCM HCM ICM
Disease
Pre-stressed cardiomyocyte :ANKRD1+ NPPB+
Proportion per donor
0.0 0.5
ns *** ns ns
Normal AMI DCM HCM ICM
Disease
Stress responsive cardiomyocyte
Proportion per donor
0 1
ns ns ns *
Normal AMI DCM HCM ICM
Disease
Stressed cardiomyocyte :ANKRD1++ NPPB++
Proportion per donor
0 1
ns *** ** ns
Normal AMI DCM HCM ICM
Disease

**Supplementary Fig. 19. Disease-associated distribution of cardiomyocyte subtypes.**

**a,** Relative cardiomyocyte subtype composition across normal and disease groups. Stacked bars show the proportion of each cardiomyocyte subtype within each group. **b,** Distribution of normal and disease groups within each cardiomyocyte subtype. Stacked bars show the proportion of cells originating from each group. **c,** Box plots showing donor-level proportions of individual cardiomyocyte subtypes across normal and disease groups. Statistical comparisons were performed against normal controls. Asterisks indicate statistically significant differences; ns, not significant.

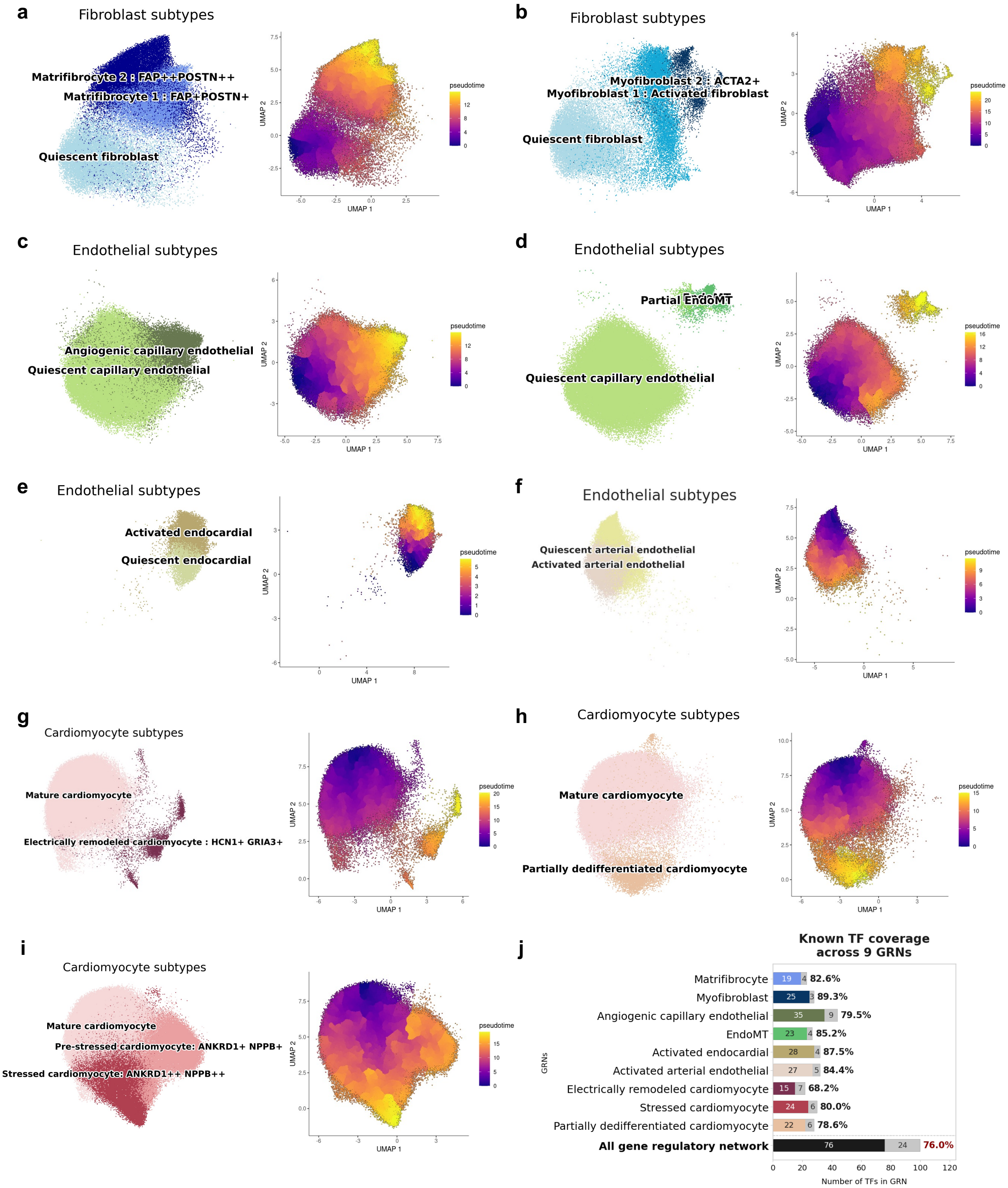



**Supplementary Fig. 20. Pseudotime trajectories and known transcription factor coverage across cardiac cell states.**

**a–b,** Fibroblast state-transition trajectories toward matrifibrocytes (a) and myofibroblasts (b). **c–f,** Endothelial state-transition trajectories toward angiogenic capillary endothelial (c), EndoMT (d), activated endocardial (e), and activated arterial endothelial (f) states. **g–i,** Cardiomyocyte state-transition trajectories toward electrically remodeled (g), partially dedifferentiated (h), and stressed (i) states. For each trajectory, the left UMAP shows the corresponding subtype annotations, and the right UMAP shows Monocle3-derived pseudotime values. **j,** Proportions of known transcription factors across the nine trajectory-specific GRNs and the merged GRN. Percentages indicate the fraction of known transcription factors among all transcription factors in each network.

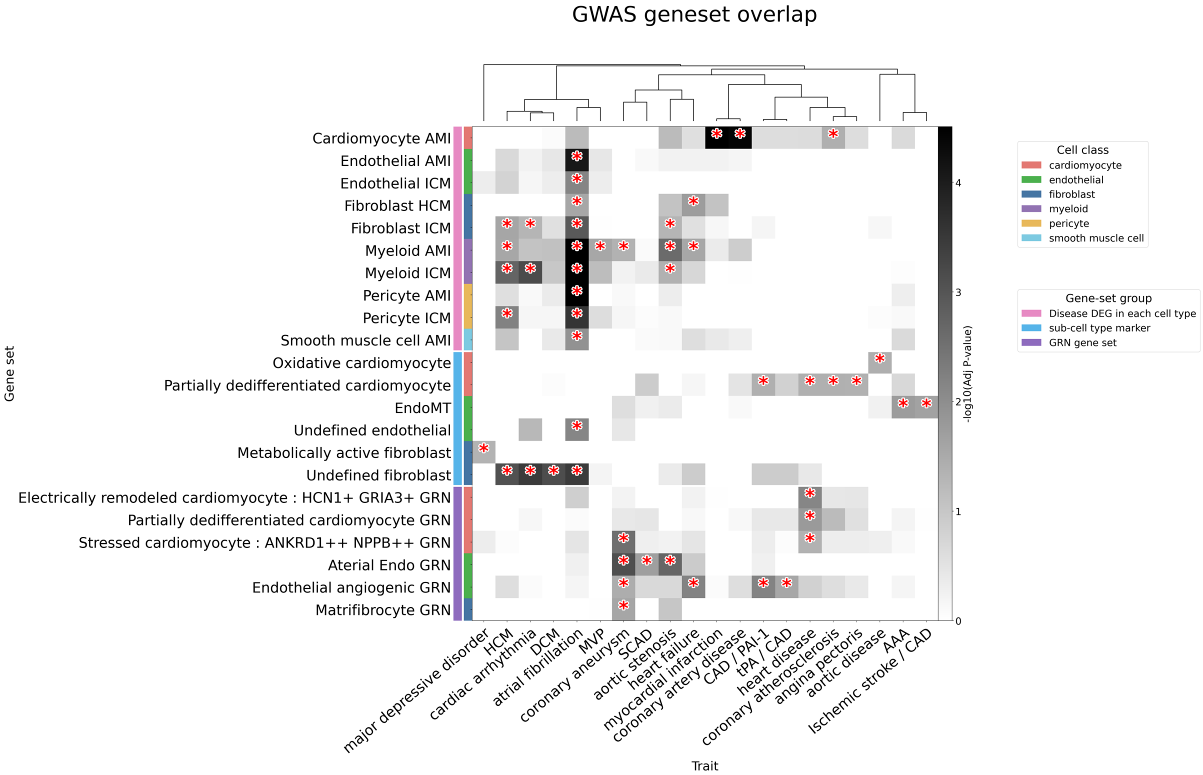


**Supplementary Fig. 21. Enrichment of cardiac cell type- and cell state-associated gene sets in cardiovascular GWAS gene sets.**

Heatmap showing enrichment of disease-upregulated genes, subtype marker genes, and trajectory-associated gene regulatory network (GRN) genes in genome-wide association study (GWAS) mapped gene sets for cardiovascular and related traits. Rows represent gene sets derived from the integrated cardiac atlas, and columns represent GWAS traits. Enrichment was assessed using a one-sided hypergeometric test, with all unique mapped genes in the GWAS dataset serving as the background universe. *P* values were adjusted across GWAS traits separately for each query gene set using the Benjamini–Hochberg method. Color intensity indicates $-\log_{10}$(BH-adjusted *P* value), with darker shading representing greater statistical significance. The upper limit of the color scale was set to the 98th percentile of positive values. Red asterisks indicate significant enrichment (BH-adjusted $P \leq 0.05$). Only gene sets and GWAS traits with at least one significant enrichment result are shown. GWAS traits were hierarchically clustered based on their enrichment profiles using correlation distance and average linkage. Row annotation bars indicate the corresponding cell type and gene set category. HCM, hypertrophic cardiomyopathy; DCM, dilated cardiomyopathy; MVP, mitral valve prolapse; SCAD, spontaneous coronary artery dissection; CAD, coronary artery disease; PAI-1, plasminogen activator inhibitor-1; tPA, tissue plasminogen activator; AAA, abdominal aortic aneurysm; AMI, acute myocardial infarction; ICM, ischemic cardiomyopathy; EndoMT, endothelial-to-mesenchymal transition; Endo, endothelial.

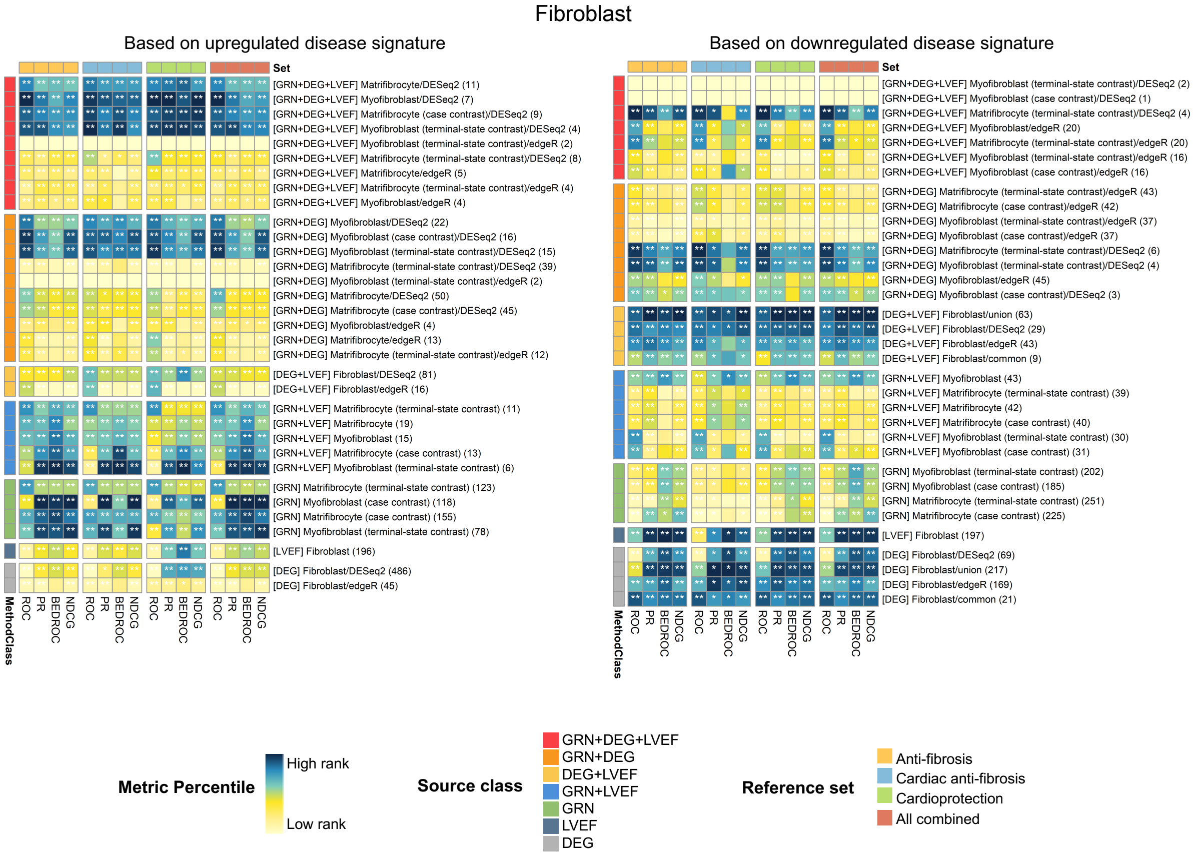


**Supplementary Fig. 22. Reference-compound retrieval performance across fibroblast disease signatures.**

Performance of compound rankings generated from fibroblast signatures ($n = 67$), separated into disease-upregulated (left) and disease-downregulated (right) groups. Rows represent signatures; columns represent four metrics across four reference sets. Colors indicate within-group percentile ranks of observed performance; darker blue denotes higher ranks. Annotation bars identify signature classes and reference sets; parentheses indicate gene counts. Asterisks denote significance from 300 reference-label permutations with Benjamini–

Hochberg correction within each cell type–direction group and metric–reference-set combination: *adjusted $P < 0.05$; **adjusted $P < 0.01$.

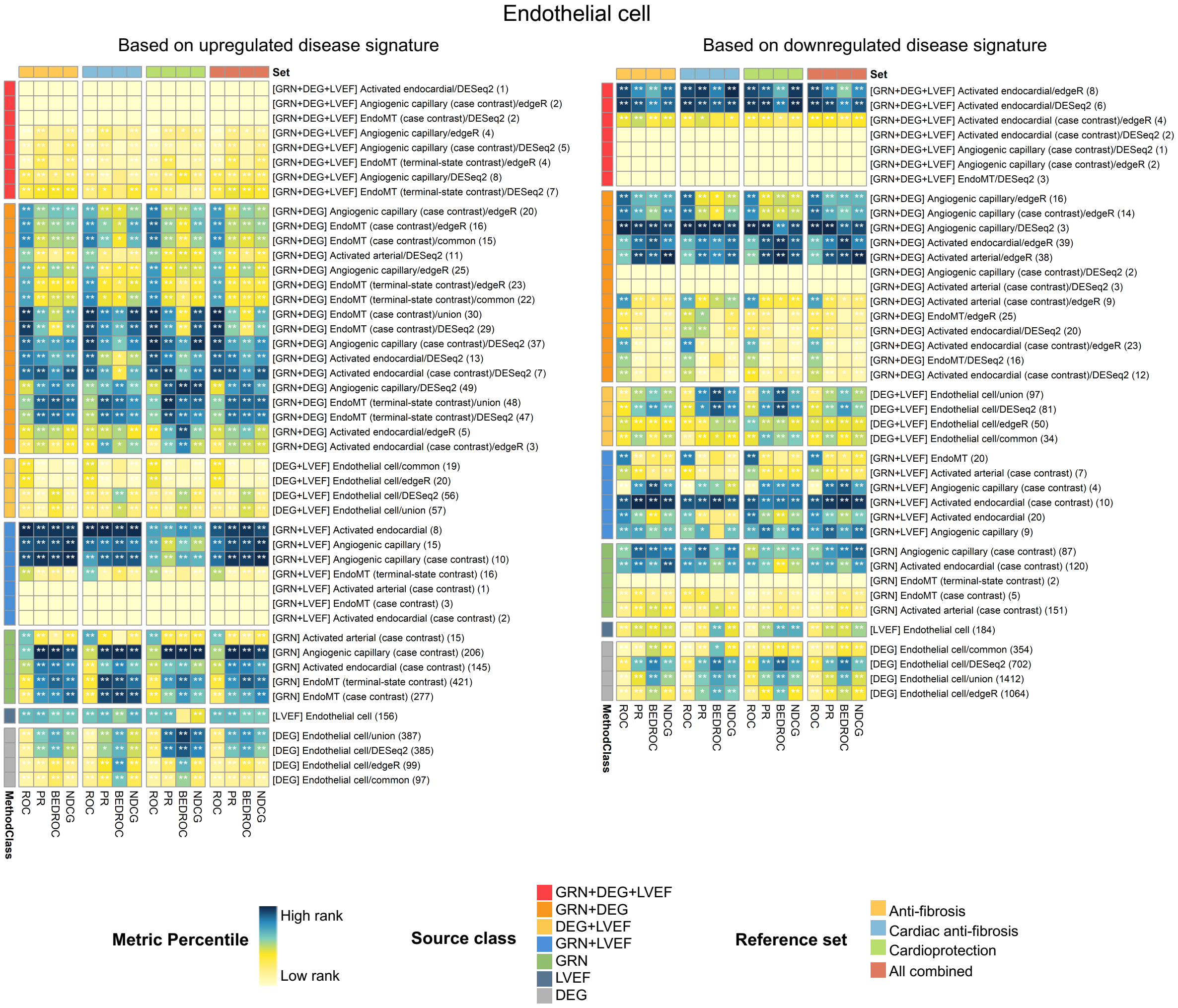


**Supplementary Fig. 23. Reference-compound retrieval performance across endothelial cell disease signatures.**

Performance of compound rankings generated from endothelial cell signatures ($n = 86$), separated into disease-upregulated (left) and disease-downregulated (right) groups. Rows represent signatures; columns represent four metrics across four reference sets. Colors indicate within-group percentile ranks of observed performance; darker blue denotes higher ranks. Annotation bars identify signature classes and reference sets; parentheses indicate gene counts. Asterisks denote significance from 300 reference-label permutations with Benjamini–Hochberg correction within each cell type–direction group and metric–reference-set combination: *adjusted $P < 0.05$; **adjusted $P < 0.01$.

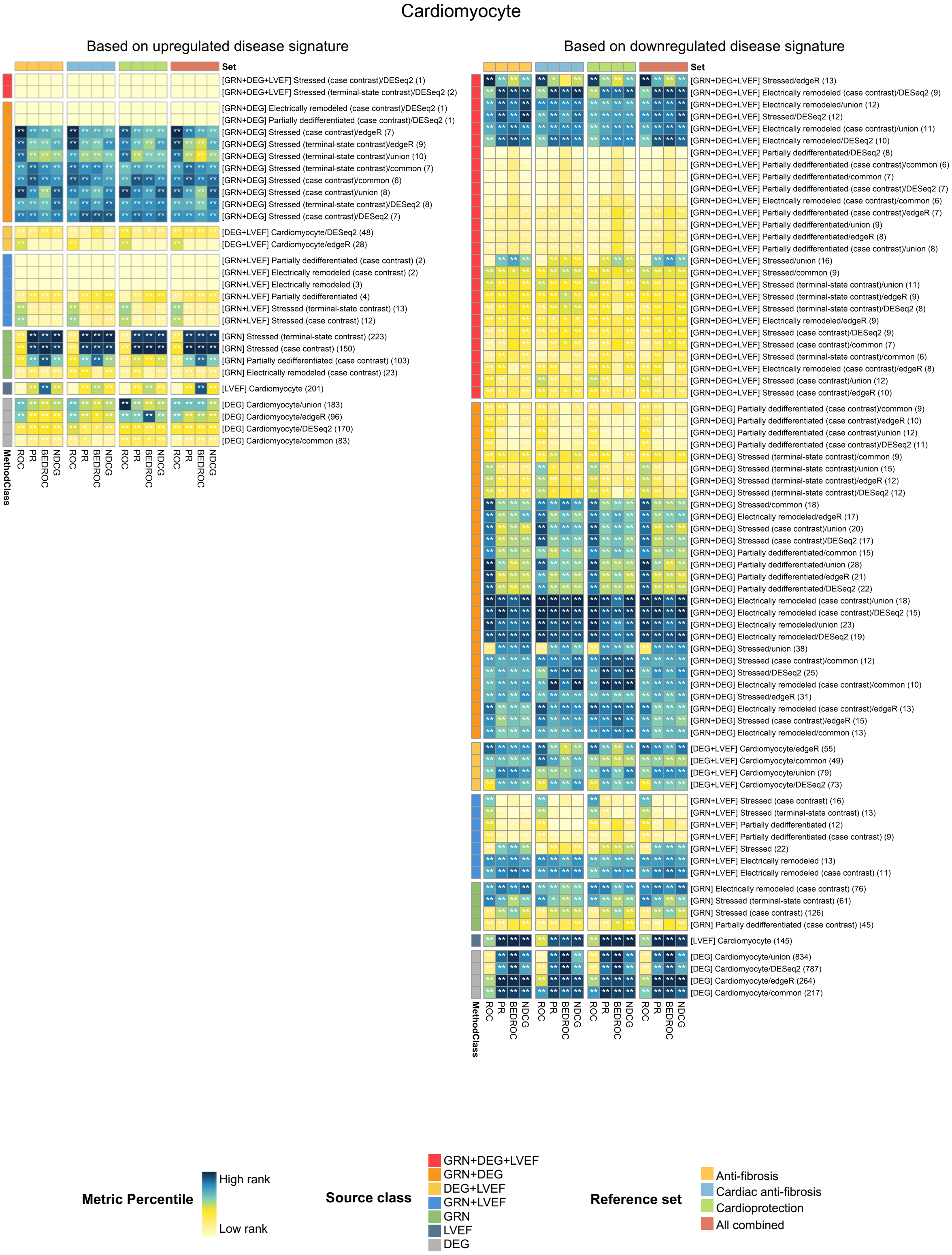


**Supplementary Fig. 24. Reference-compound retrieval performance across cardiomyocyte disease signatures.**

Performance of compound rankings generated from cardiomyocyte signatures ($n = 104$), separated into disease-upregulated (left) and disease-downregulated (right) groups. Rows represent signatures; columns represent four metrics across four reference sets. Colors indicate within-group percentile ranks of observed performance; darker blue denotes higher ranks. Annotation bars identify signature classes and reference sets; parentheses indicate gene counts. Asterisks denote significance from 300 reference-label permutations with Benjamini–Hochberg correction within each cell type–direction group and metric–reference-set combination: *adjusted $P < 0.05$; **adjusted $P < 0.01$.

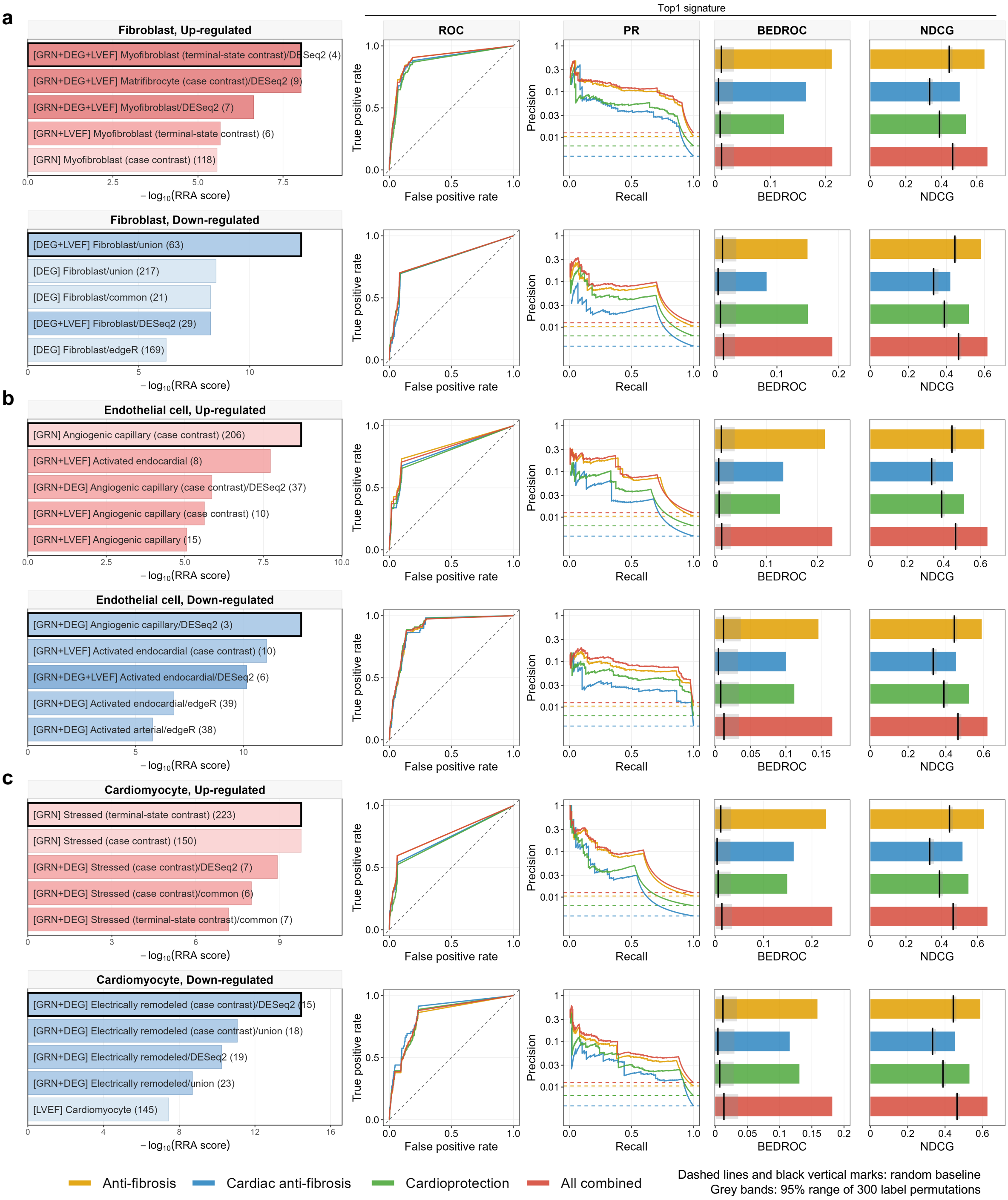


**Supplementary Fig. 25. Leading signatures within each cell type and expression direction.**

**a–c,** RRA rankings for fibroblast (a), endothelial cell (b), and cardiomyocyte (c) signatures, analyzed separately by disease-associated expression direction. Left panels show the five leading signatures as $-\log_{10}$(RRA score); parentheses indicate gene counts. Pink and blue denote disease-upregulated and disease-downregulated signatures; outlined bars identify selected signatures. Right panels show their ROC and precision–recall curves, BEDROC, and NDCG across 15,303 compounds. Colors denote the four reference sets. Dashed lines and black marks indicate random baselines; gray bands show the 95% range from 300 reference-label permutations.
